# Lossless compression resolves a multi-scale hierarchy of sequence homology

**DOI:** 10.64898/2026.12.11.773213

**Authors:** Sergei L. Kosakovsky Pond, Simon D. W. Frost, Stephanie J. Kosakovsky Pond, Maria Chikina, Nathan L. Clark, David Enard, Sudhir Kumar, Vincent J. Lynch, Oscar A. MacLean, Kateryna D. Makova, David L. Robertson, Spyros Lytras, Darren P. Martin, Anton Nekrutenko

**Affiliations:** Institute for Genomics and Evolutionary Medicine, Department of Biology, Temple University, Philadelphia, PA, USA; Microsoft Research, Redmond, WA, USA; Department of Infectious Disease Epidemiology, London School of Hygiene & Tropical Medicine, London, UK; Bioinnovation and Genomic Sciences Division, Translational Genomics Research Institute, Phoenix, AZ, USA; Department of Computational and Systems Biology, University of Pittsburgh School of Medicine, Pittsburgh, PA, USA; Department of Biological Sciences, University of Pittsburgh, Pittsburgh, PA, USA; Department of Ecology and Evolutionary Biology, University of Arizona, Tucson, AZ, USA; Department of Biological Sciences, University at Buffalo, State University of New York, Buffalo, NY, USA; MRC-University of Glasgow Centre for Virus Research, School of Infection and Immunity, Glasgow, UK; Department of Biology and Center for Medical Genomics, The Pennsylvania State University, University Park, PA, USA; Antigen Evolution & Design Lab, Department of Structural Biology and Chemistry, Institut Pasteur, Paris, France; Institute of Infectious Diseases and Molecular Medicine, Department of Integrative Biomedical Sciences, SAMRC AI for African Population Health Research Unit, University of Cape Town, Cape Town, South Africa; Department of Biochemistry and Molecular Biology, The Pennsylvania State University, University Park, PA, USA

## Abstract

Evolution does not write genes onto a rectangular grid, yet comparative biology begins by forcing sequences into one. A single protein routinely combines rigid folded cores with fixed positional coordinates, branch-specific modular additions, and liquid-like flexible loops whose residue order scrambles while conserving bulk chemistry. Flat alignments either push unrelated residues into shared columns or trim fast-evolving functional regions away. Here we introduce `SQUINT`, a lossless-compression framework that automatically selects coordinate resolution along the family tree, aligning individual positions only where shared ancestry saves information and retaining unalignable loops as intact chemical ensembles. Across 3,000 vertebrate genes, 19,946 human–mammal genes, and diverse viruses, branch-specific coding modules evolve three- to sixfold faster than ancient cores and harbor a quarter of adaptive sites, while unstructured loops conserve bulk charge and branch-specific chemical switches. In major human pathogens, polio vaccines, and RNA-virus phyla, conserved scaffolds separate automatically from protective sugar shields and relocated regulatory elements. Across 22 million human variants, this multi-scale view captures human purifying selection and clinical disease mutations missed by `AlphaMissense`.

**One-Sentence Summary:** Lossless data compression maps gene evolution across four scales on the family tree, revealing fast-adapting young segments, conserved loop chemistry, and human disease mutations beyond flat alignments.

---

In clinical human genomics, “sequence alignment” usually means mapping short patient reads onto one human reference genome, where nearly every DNA letter has a single true coordinate address. Comparative biology across species faces a fundamentally different problem: placing the same gene from dozens or hundreds of species separated by millions of years into a cross-species multiple sequence alignment, a rectangular grid where every column asserts descent from one ancestral residue (*1*). That shared grid underpins evolutionary trees, 3D structure prediction, natural-selection scans, and clinical AI variant predictors, yet building it is circular because aligning positions presupposes the family tree, mutation rates, and reading frames that the alignment is used to infer (*2–4*). Fast progressive aligners break that loop with fixed scoring tables and gap penalties (*5*) that freeze early guesses into downstream analyses (*6, 7*), while slower probabilistic models (*8,9*), unlike pairwise local search (*10,11*), still force every residue into one flat table before automated trimming deletes noisy columns (*12*). Deeper than algorithmic circularity is a physical mismatch: different parts of a protein preserve ancestry at different physical resolutions. Folded catalytic domains act like three-dimensional crystals whose fixed structural slots preserve one-to-one residue coordinates across hundreds of millions of years, whereas newly gained exons act like branch-specific modular add-ons whose coordinates exist only within the lineage that acquired them. Flexible, droplet-forming tails (such as vertebrate FUS (*13*)) and viral surface shields (such as HIV-1 loops (*14*)) behave instead like functional liquid polymers: insertions and repeat slippage rapidly scramble individual residue positions, so forcing distant species into residue-by-residue columns corrupts or discards regions whose bulk chemistry remains strictly conserved (*15–17*).

Resolving this mismatch requires separating shared regional ancestry (*homology*) from one-to-one positional coordinates: two flexible loops bracketed by the same conserved domains descend from the same piece of the ancestral gene even when individual amino acids no longer line up position by position. Here we turn comparative alignment into automatic coordinate-resolution selection using lossless data compression under Rissanen’s Minimum Description Length principle (*18, 19*). Two regions align positionally only when encoding them together through a common ancestor takes fewer bits than compressing each sequence on its own from its local amino-acid mix and short repeats; where positional encoding stops saving bits (Δ*L* = 0), column alignment stops without arbitrary cutoffs. Climbing the evolutionary family tree naturally partitions each gene into four homology regimes (Fig. 1A). *Universal cores* capture crystal-like scaffolds aligned position by position across all species, whereas *clade-restricted blocks* isolate modular segments aligned positionally within the specific evolutionary branch (a *clade*, such as placental mammals) that carries them. Where residue positions scramble between conserved flanking anchors, *compositional bubbles* (or *anchored bubbles*) retain liquid-like loops that conserve bulk amino-acid chemistry or local residue-spacing patterns, while *clade-locked biophysical switches* mark anchored loops in which a sister branch jumps to a distinct, newly conserved chemical profile. Implemented in SQUINT (Section S1) using genetic-code and amino-acid chemistry rates (*20, 21*) with automatic reading-frame repair (*22*), this multi-scale decomposition runs at the speed of standard heuristic aligners.

**Figure 1:**
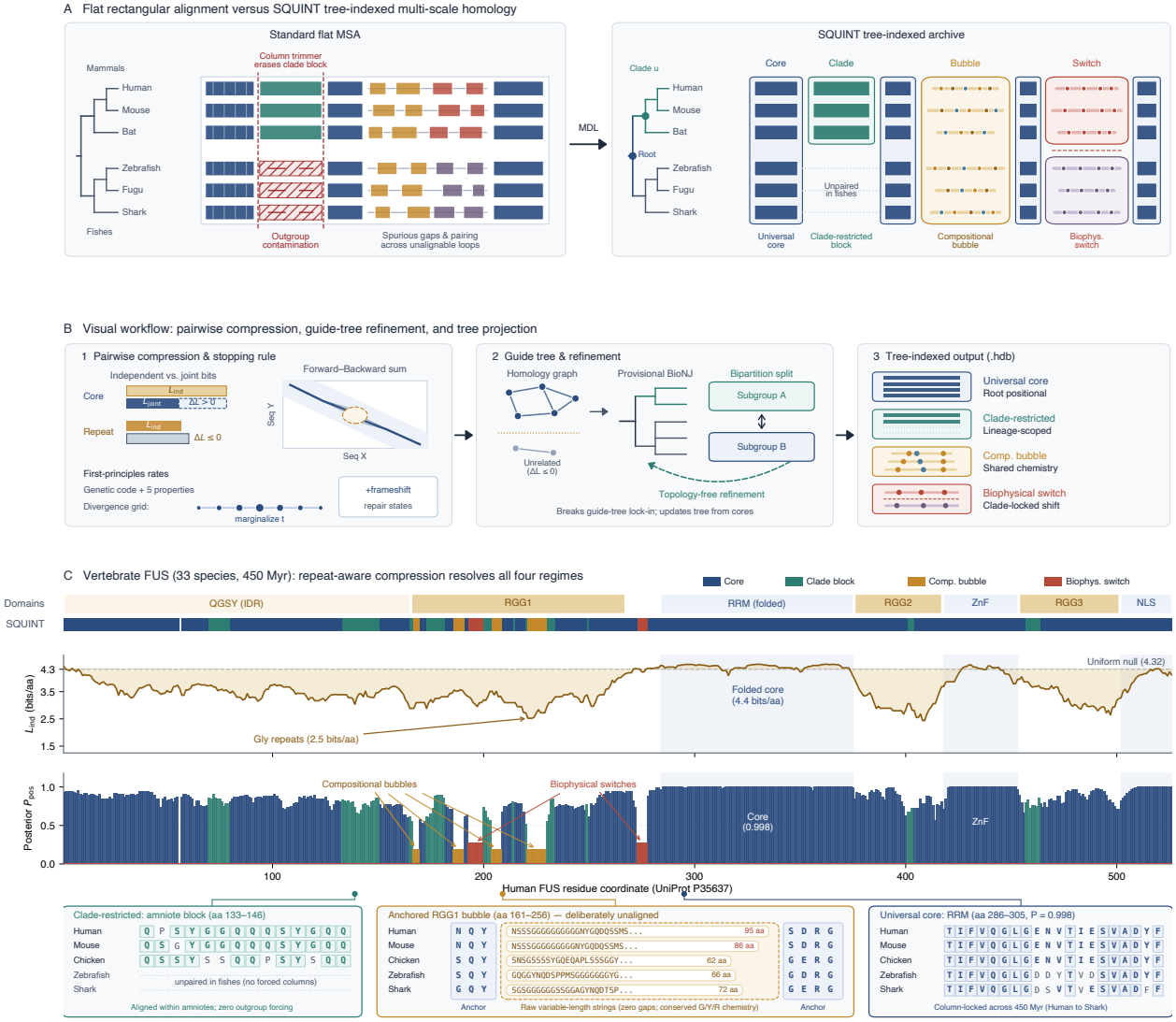
Lossless compression partitions gene families into four evolutionary homology regimes. (**A**) Flat alignments mix or delete branch-specific segments (left), whereas a tree-indexed archive (right) separates universal cores (indigo), clade-restricted blocks (teal), compositional bubbles (ochre), and clade-locked biophysical switches (terracotta/plum). (**B**) Three-stage pipeline converting unaligned sequences into a queryable .hdb archive: pairwise repeat-aware compression (*L*_ind_ vs. *L*_joint_) with reading-frame repair, iterative refinement across alternative branch splits, and ancestral tree projection. (**C**) Vertebrate FUS (526 amino acids, 33 species, 450 Myr). Self-compression *L*_ind_ (ochre) drops from 4.4 bits/residue in folded RRM to 2.5 in repetitive RGG1 above confidence *P*_pos_, separating an RRM core, a land-vertebrate block, and an RGG1 bubble.

## How lossless compression decomposes sequence homology

SQUINT converts unaligned DNA, protein, or protein-coding sequences into a tree-indexed homology archive in three stages (Fig. 1A,B, Tables S1 and S12, and Sections S1–S4). Stage 1 asks whether shared positional ancestry saves information between two sequences (Δ*L* = *L*_ind_ − *L*_joint_ *>* 0). It compares compressing each sequence independently using its local composition and tandem repeats of 1 to 12 residues (*L*_ind_) against encoding both jointly through a genetic-code and physicochemical substitution model summed across evolutionary distances and single-base reading-frame shifts (*L*_joint_). Deriving substitution rates directly from codon structure and amino-acid chemistry avoids the circularity of empirical scoring matrices trained on pre-aligned folded proteins (*20,21*). To keep early tree errors from locking in, Stage 2 links related pairs into an initial family tree, refines columns across alternative branch splits without committing to a single guide tree, and rebuilds the final tree strictly from high-confidence cores (Section S4.1). Stage 3 assigns every aligned position through heuristic multi-sequence profile assembly to the deepest ancestor sharing it (promoting columns present in over two-thirds of species to universal cores so missing draft-assembly branches do not fragment ancient scaffolds; Section S4.2) and writes all four homology regimes into a compact, lossless SQLite (.hdb) archive (Table S10).

The human RNA-binding protein FUS, mutated in amyotrophic lateral sclerosis, illustrates how all four regimes coexist inside one protein (Fig. 1C and Table S2) (*13*). FUS pairs three folded RNA- and zinc-binding modules (RRM, ZnF, and nuclear-targeting PY-NLS) with flexible, low-complexity glutamine-glycine-serine-tyrosine (QGSY) and arginine-glycine (RGG1–3) tails that condense into liquid-like cellular droplets. Across 33 vertebrates from fishes to humans (450 million years), repeat-aware self-compression cost (*L*_ind_) falls from 4.4 bits per amino acid in the complex RRM fold to 2.5 bits in repetitive RGG1, signaling that lining up scrambled fish and mammal repeats position by position saves zero information. Without discarding fishes, SQUINT locks 100% of the folded domains into universal cores across all vertebrates while isolating younger, mammal-specific aligned motifs inside the QGSY and RGG1 tails as clade-restricted blocks (*15*). Across the deeper fish-to-tetrapod split where individual tail positions scramble completely, flanking anchors retain QGSY and RGG1 as intact compositional bubbles that conserve polar droplet-forming chemistry in QGSY and flexible glycine-proline composition in RGG1. At the RGG1 boundary linker, however, land vertebrates jump sharply away from the ancestral fish composition into a new conserved charge-and-glycine regime, forming a clade-locked biophysical switch (Table S2).

Where can single-position ancestry actually be recovered from sequence alone, and what happens when aligners guess past that limit? We benchmarked `SQUINT` across 342 protein-coding datasets, 607 3D protein-structure alignments, and 30 large HomFam protein superfamilies (up to 27,610 sequences) against widely used standard multiple sequence aligners (`MAFFT, MUSCLE5, FAMSA`, and `PRANK`) (*5, 6, 23, 24*) and against `MACSE` (*22*), the standard reading-frame-aware coding aligner, which repairs single-base frameshifts accurately but runs slowly (Sections S4 and S6, Figs. S1–S4, and Tables S6–S8). On coding benchmarks, `SQUINT` achieves 99.1% column precision and 99.7% reading-frame accuracy while running tenfold faster than `MACSE`. Across 130 uncurated vertebrate genome drafts (*25*), repairing 549 assembly frameshifts and segregating unalignable overhangs drops median alignment-error selection weights 20.4-fold (*p* = 3.6 × 10^−10^), eliminates 50.9% (27 of 53) of false-positive gene-level selection calls including *p <* 10^−30^ artifacts on *CREBBP*, *MECP2*, and *PCSK9*, and retains 80% to 84% of known antiviral arms races (*26*) (Section S6). On 3D structural benchmarks, shared backbone folds persist long after sequence identity erodes below random similarity. Forced to place all proteins into one global table, standard aligners mix distinct evolutionary branches into shared columns once sequence identity drops below 15%. By contrast, `SQUINT` trades cross-branch recall (*Q* = 65.1% structural, 36.8% HomFam) for near-zero contamination, aligning each sequence-resolvable branch cleanly (99.7% overall precision; 85.5% versus 36.5–54.6% below 15% identity; Table S6) and abstaining where sequence signal has vanished. Runtime grows sublinearly with sequence count (*N*^0.71^), completing `HomFam` superfamilies in 44.7 s median and 880-mammal gene alignments in 52.0 s median (45–47 GiB peak memory, up to a 240 GiB ceiling on full-length viral genomes above 22 kb; Section S6.1 and Fig. S7).

Stopping where positional homology ends prevents three pervasive artifacts in comparative genomics (*27, 28*) (Fig. S2 and Tables S6 and S8). First, when sequences mutate past recognition (∼ 3.3 substitutions per site) or combine multi-domain gene fusions and fragmented assemblies, standard aligners still output dense columns with under 4% true shared ancestry, whereas `SQUINT` partitions saturated trees into clean branch alignments (*>* 90% precision, zero false root merges) and keeps fusion or fragment mis-joins below 1.2%. Second, aligning liquid-like unstructured tails into columns manufactures fake variability that mimics adaptive evolution: from sequence alone, `SQUINT` separates folded domains from `AlphaFold`-predicted unstructured regions across 80 vertebrate families (classification AUROC = 0.945 versus 0.715 for `MAFFT`) (*29*) and cuts false selection signals in unstructured tails nearly fourfold. Third, because standard background models ignore simple repeats, shared low-complexity tracts trick conventional aligners into merging 62.5% of unrelated human protein pairs, an error the repeat-aware baseline cuts 12.5-fold to 5.0% (0% on viral decoys, while composition-identical reversed proteins retain 33.8% short palindromic secondary-structure matches, 2.2-fold below shuffled baselines; Table S8).

## Clade-restricted blocks reveal a phylogenetic stratigraphy of adaptation

Genes frequently innovate by adding or remodeling modular coding segments on specific branches of the evolutionary tree, where looser structural constraints allow rapid amino-acid adaptation. Standard alignment pipelines obscure this process: forcing all species into one grid mixes unrelated residues from distant relatives into branch-specific columns, automated trimming deletes those columns, and even tree-aware aligners such as `PRANK` (*6*) lack a stopping rule to leave unrelated stretches unaligned. Isolating clade-restricted blocks within the species branch that actually carries them prevents contamination without discarding data. Across 804 paired universal cores and clade-restricted blocks in 574 genes from 91 four-limbed vertebrates (467,595 codons analyzed on identical species subtrees in `HyPhy`) (*26, 30, 31*) (Fig. 2A and Table S3), silent DNA mutation rates matched closely between the two regimes (*p* = 0.55). By contrast, the ratio of protein-changing to silent mutation rates (*dN*/*dS*, or *ω*) jumped 3.1-fold in clade-restricted blocks (0.360 versus 0.115, higher in 96.5% of gene pairs, *p* = 1.5 × 10^−129^), branch-specific bursts of positive selection tripled (*p* = 1.9 × 10^−231^), and tree-wide positive selection rose 4.6-fold. Across 352 million years of vertebrate history, relative *dN*/*dS* climbed steadily from 2.2-fold in deeper non-mammalian branches to 6.2-fold in young mammalian orders (*ρ* = −0.33, *p* = 1.3 × 10^−15^; Table S3). This age gradient combines three- to fourfold higher positive selection overall with relaxed purifying constraint in the youngest orders (55–78 Myr, episodic selection *p* = 0.49). Although clade-restricted blocks comprise under 10% of paired codons, they harbor a quarter of episodic and nearly a third of pervasive positively selected sites.

**Figure 2:**
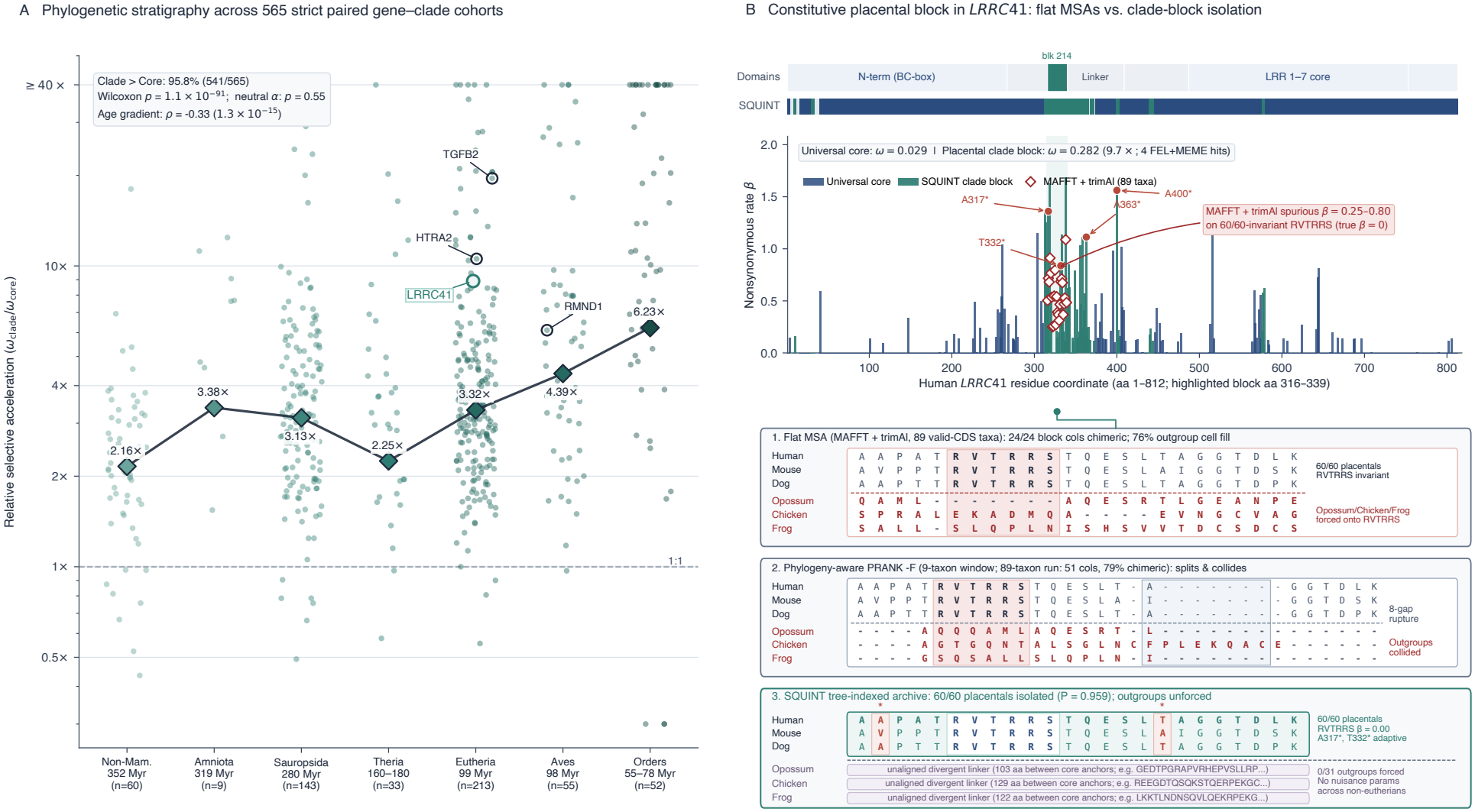
Clade-restricted coding blocks harbor a three- to sixfold surge in adaptive evolution corrupted by flat alignments. (**A**) Ratio of clade-block to universal-core protein-changing mutation rates (*ω*_clade_/*ω*_core_) on matched species subtrees across 565 strict paired cohorts spanning 352 Myr from non-mammalian vertebrates to mammalian orders; stratum medians (diamonds) rise steadily (*ρ* = −0.33, *p* = 1.3 × 10^−15^) at matched silent mutation rates (*p* = 0.55), with *LRRC41*, *TGFB2*, *HTRA2*, and *RMND1* circled. (**B**) Vertebrate *LRRC41* (812 amino acids): domain map and site-wise protein-changing rates (*β*) on the placental-mammal subtree (teal clade blocks *ω*_clade_ = 0.282 vs. indigo universal core *ω*_core_ = 0.029; adaptive sites `A317, T332, A363, A400`). Open crimson diamonds mark false `MAFFT+trimAl` substitution rates across invariant RVTRRS, above six-species alignment excerpts comparing `MAFFT+trimAl`, `PRANK -F`, and `SQUINT`.

Individual genes show how flat single-matrix alignments (`MAFFT`, `MUSCLE`) manufacture false selection signals while erasing real adaptation (Fig. 2B). In the ubiquitin-ligase receptor *LRRC41* (91 species; 89 frame-valid coding sequences), placental-mammal blocks (*dN*/*dS* = 0.282 versus 0.029 in the universal core) center on a 24-amino-acid module (`aa 316-339`) shared across all 60 placental mammals and absent from all 31 non-placental vertebrates, where four positively selected sites flank a completely invariant `RVTRRS` motif. Forcing all 89 coding sequences into one `MAFFT` grid pushes unrelated linker residues from birds, reptiles, and marsupials into all 24 module columns (76.1% mean outgroup cell fill; 85.9% outgroup contamination across all *LRRC41* placental columns). Because `trimAl` retains all 24 mixed columns, selection scans infer fake substitutions across invariant `RVTRRS` and lose statistical power at all four genuinely adapting mammal sites (*p* ≥ 0.50), while tree-guided `PRANK` -F (both in local windows and across all 89 species) splits the block and forces distant relatives onto all six `RVTRRS` columns. Branch isolation similarly recovers fast-evolving modules in growth factor *TGFB2* (19.6-fold *dN*/*dS*), protease *HTRA2* (10.6-fold), and avian *RMND1* (6.1-fold). This adaptive surge holds across strictly constitutive human exons (66.2% of mapped blocks; 3.88-fold *dN*/*dS*, *p* = 2.5×10^−35^), while 92.9% of sampled blocks are absent across all outgroup coding transcriptomes by `tblastn` (Section S5.3 and Table S9A). Enrichment strengthens inside gap-free non-repetitive block interiors, persists after controlling for nine sequence and rate covariates (*p* ≤ 1.5 × 10^−17^; Fig. S5A and Table S3), and concentrates in ion channels, reproduction, immune defense, and secreted signaling proteins (Table S9). Across 100 sampled vertebrate genes, `MAFFT` contaminates 78.1% of clade-restricted columns with unrelated species while `trimAl`, `ClipKIT` (*32*), and `PRANK` either delete or corrupt them, so only 3.8% of adaptive sites survive uncorrupted (Fig. S5B and Table S8).

## Non-positional homology inside anchored bubbles

When conserved universal-core regions bracket an unalignable stretch on both sides, they establish that the intervening loop across species descends from the same ancestral segment even after insertions and repeat slippage scramble individual residue positions (*33,34*). Natural selection maintains many of these liquid-like loops as flexible linkers, droplet-forming protein assemblies (biomolecular condensates), or chemical repeats that conventional pipelines discard or score separately with alignment-free tools such as `SHARK` (*13, 16, 17, 35*). In `SQUINT`, over 99% of unaligned internal stretches remain bracketed by two conserved anchors, retaining 87.8% of non-universal vertebrate amino acids without 3D structural input. Three compression tests classify each anchored bubble directly from sequence (Section S5.1): bulk compositional conservation over length-matched unrelated loops, local residue-spacing grammar destroyed by within-loop shuffling, and clade-locked biophysical switches where sister branches compress better under distinct chemical profiles than together. Across 233 human loops in 80 vertebrate protein families spanning 450 million years (Fig. 3A and Table S2), 97.0% shared significantly more chemical information than unrelated regions (*p* = 1.4 × 10^−39^), dividing into conserved bulk composition (47.6%), clade-locked biophysical switches (14.6%), local spacing grammar (5.6%), and unconstrained neutral loops (32.2%). Examples spanning 450 million years (Fig. 3C and Table S2) include alternating acidic residue spacing in nucleolar protein *NPM1* and *MECP2*, conserved bulk charge and aromatic chemistry despite scrambled residue order in *NCL*, *FBL*, and *BRCA1*, and an amphibian-to-land-vertebrate glutamine-to-glycine switch in splicing factor *SFPQ*.

**Figure 3:**
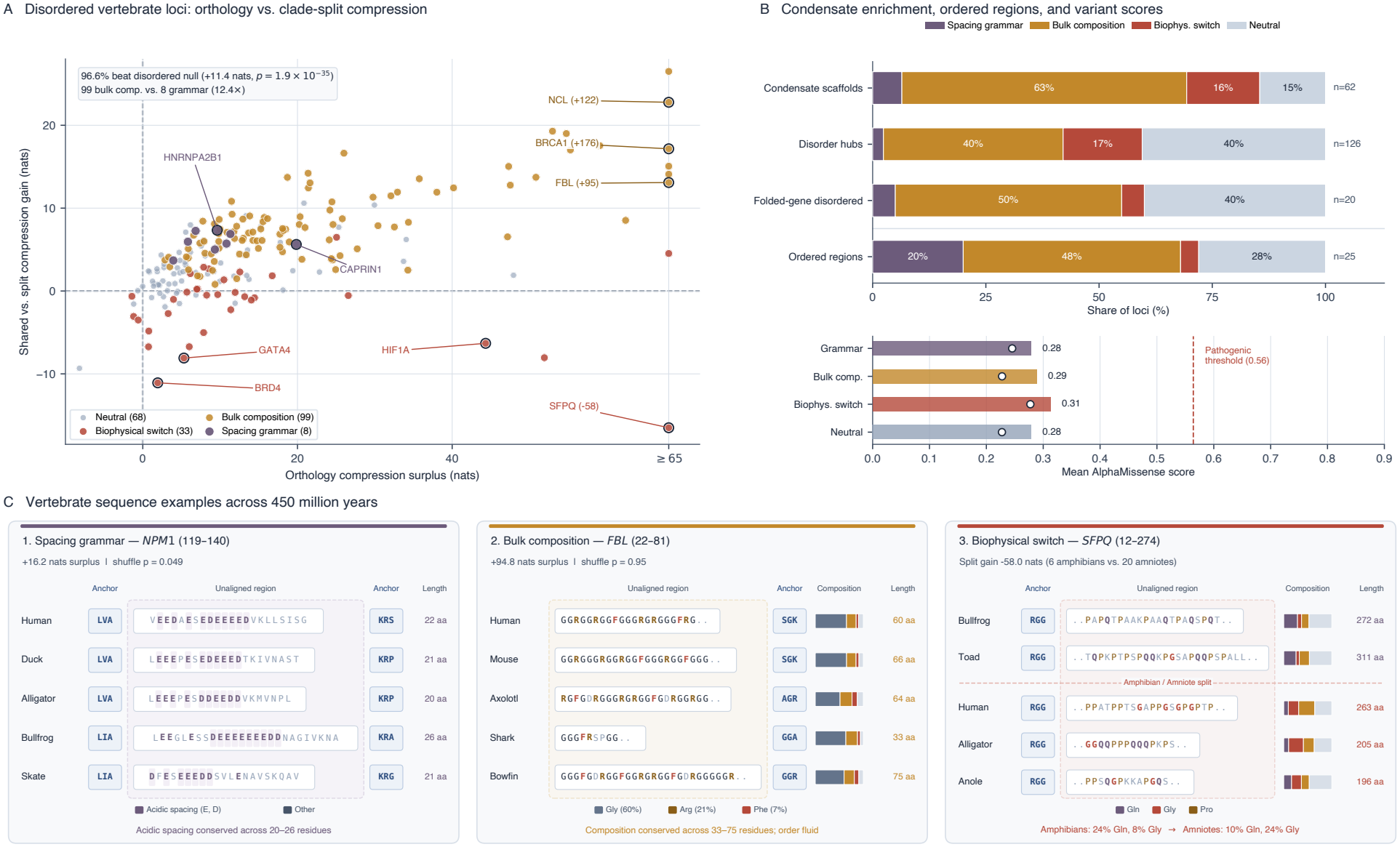
Anchored bubbles conserve bulk chemistry and residue-spacing patterns invisible to column-based variant predictors. (**A**) Compression gain over disorder-matched unrelated loops versus shared-versus-split branch compression (Δ*L*_KT_; Section S5.1) across 208 unstructured vertebrate loops (`AlphaFold` pLDDT *<* 50; 96.6% above unrelated controls, *p* = 1.9 × 10^−35^), separating spacing grammar (plum), bulk composition (ochre), clade-locked switches (terracotta), and neutral loops (gray). (**B**) Category proportions across droplet-forming condensate scaffolds (OR = 3.12), disorder hubs, unstructured loops in folded proteins, and structured bubbles (top), paired with uniformly benign `AlphaMissense` means (0.28–0.31, bottom). (**C**) Vertebrate sequences spanning 450 Myr illustrating spacing grammar (*NPM1*), bulk compositional conservation (*FBL*), and an amphibian-to-land-vertebrate chemical switch (*SFPQ*).

Do unaligned flexible loops obey finer internal chemical rules beyond overall amino-acid mix? Scanning 5,901 doubly anchored vertebrate bubbles across 1,757 genes uncovered four directional and spatial rules that vanish completely in neutral DNA-evolution simulations calibrated from silent third-base codon positions in each gene’s flanking universal cores (Section S5, Fig. S8, and Table S2). First, unstructured loops exhibit N-to-C-terminal directional polarity: aromatic residues precede positively charged basic residues (`FYW→KR`) 14.8% more often than the reverse (*Z* = +12.1, nearly triple the proteome baseline), fixing directional `R-D-X` repeats in *NCOA5* and `R-H` tracts in *DDX42*. Second, across 367 charge-segregated loops, boundary residues immediately exiting a folded domain systematically exclude helix-breaking proline (*p* = 2.0 × 10^−9^) while enriching aromatic, basic, and hydrophobic cap residues. Both directional polarity and domain-exit capping hold strictly inside `AlphaFold`-unstructured intervals (confidence pLDDT *<* 50) and disappear in silent-codon neutral simulations (*p* ≥ 0.27). Third, 373 unstructured loops maintain periodic residue spacing every 3 to 8 amino acids, and fourth, aromatic side chains systematically avoid sitting adjacent to negatively charged acidic residues (*p* = 3.5 × 10^−71^).

To confirm that this chemical conservation reflects shared gene ancestry rather than generic disorder bias, we compared corresponding loops post-hoc against unrelated unstructured regions matched by `AlphaFold` disorder score (*29*). Among strictly unstructured loops (pLDDT *<* 50, *n* = 208), 96.6% compressed better across species than those disorder-matched control loops (*p* = 1.9 × 10^−35^; Fig. 3A), while 68.0% of structured bubbles conserved tandem repeats or mitochondrial targeting peptides (*FOXP2*, *RUNX2*, *SOX9*, *SOD2*). Unstructured compositional bubbles enrich threefold in MobiDB low-complexity tracts (*36*) and experimentally verified droplet-forming condensates (OR = 3.12, *p* = 5.9×10^−4^; Fig. 3B), flagging 13 previously unannotated RNA-binding scaffolds. Across all four loop classes, position-specific `AlphaMissense` pathogenicity scores (*37*) remained flat and benign (mean 0.28–0.31) because column-trained predictors lose sight of bulk chemical constraint once residue positions scramble.

## Multi-scale homology in rapidly evolving viruses

Rapidly evolving viruses pack ancient-scale divergence into decades, pairing conserved entry or capsid scaffolds inside one protein with hypervariable surface loops that shift length and sugar coats to evade antibodies (*14,38*). Across 34 HIV-1 Group M reference envelope proteins spanning global subtypes (Fig. 4A), `SQUINT` locks over 99.8% of the conserved core, all 18 disulfide cysteines, and 98.2% of loop V3 into universal cores without domain annotations, while retaining hypervariable surface loops V1, V2, V4, and V5 as intact compositional bubbles preserving all 345 sugar-attachment motifs (`N-X-S/T`; Table S8). Across entire viral families where flat alignments scramble domains (Fig. 4B,C and Fig. S6), universal cores across 75 coronavirus spikes (four genera) and 56 influenza hemagglutinins (influenza A `H1–H19` plus types B, C, and D) automatically isolate broadly neutralizing vaccine targets: 100% of coronavirus fusion helices and 97.8% of the influenza A stalk. Clade-restricted blocks simultaneously capture genus-specific receptor-binding modules and influenza C/D esterase domains alongside host-entry cleavage inserts (SARS-CoV-2 furin and avian influenza `H5/H7` polybasic sites) that global alignment shatters or trimming deletes (Fig. S6). Across 119 vertebrate *Anelloviridae* capsids (23 genera), compression separates genus-specific blocks from universal capsid anchors while all 16 host branches maintain ∼ 48% positively charged arginine-plus-lysine content across the unalignable N-terminal DNA-packaging arm (Fig. 4C).

**Figure 4:**
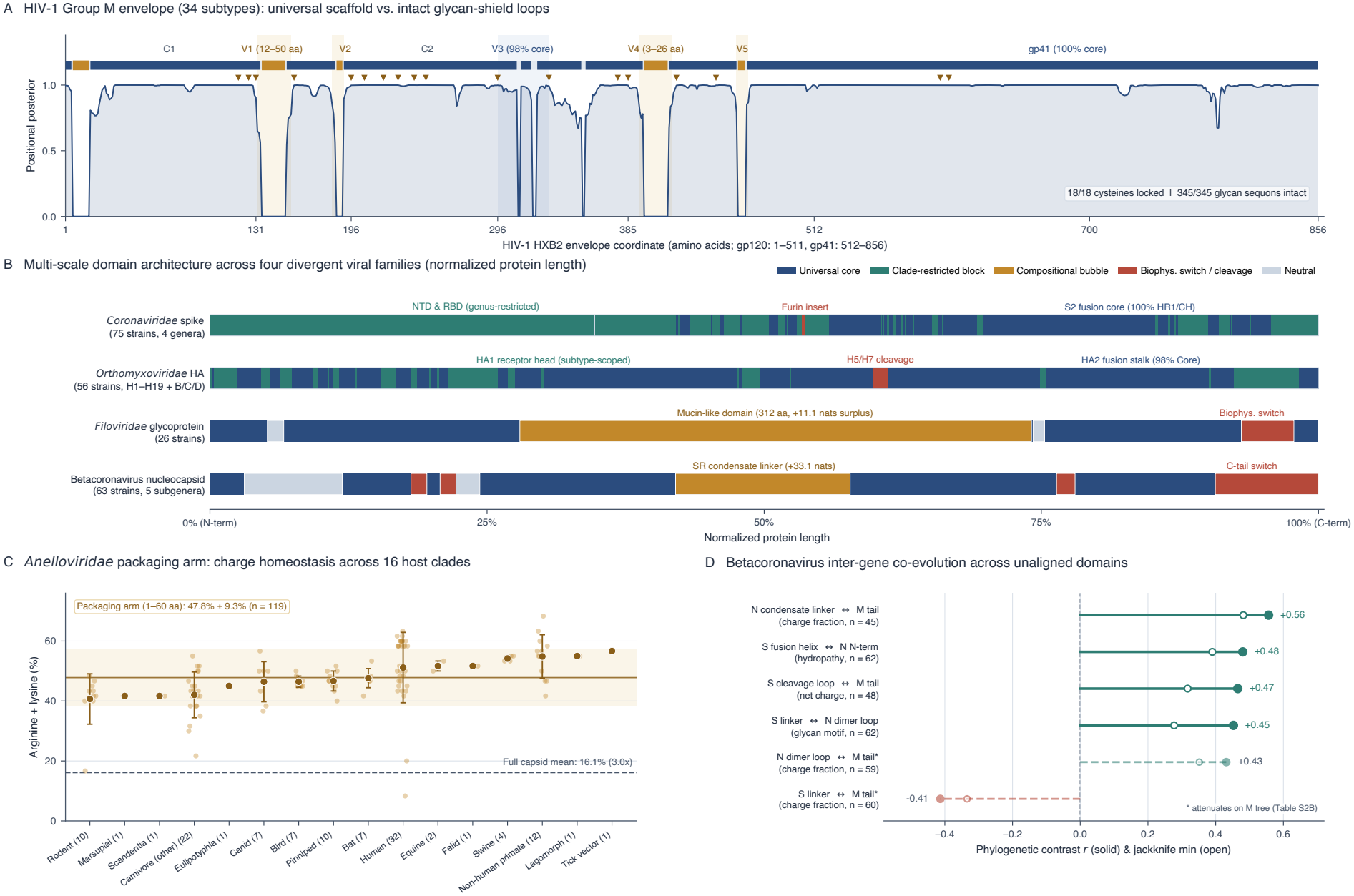
Viral homology decomposition separates vaccine-targetable cores from intact sugar shields and co-evolving loops. (**A**) HIV-1 Group M envelope (34 subtype references, HXB2 coordinates): universal cores lock C1–C5, gp41, all 18 disulfide cysteines (ochre triangles), and 98.2% of V3, while V1, V2, V4, and V5 form intact bubbles retaining all 345 `N-X-S/T` sugar-attachment motifs. (**B**) Domain maps across pan-*Coronaviridae* spike, pan-*Orthomyxoviridae* hemagglutinin (H1–H19, B, C, D), pan-*Filoviridae* glycoprotein, and betacoronavirus nucleocapsid, separating universal cores (indigo), clade blocks (teal), compositional bubbles (ochre), and switches or cleavage inserts (terracotta). (**C**) Vertebrate *Anelloviridae* ORF1 capsids (119 strains, 16 host branches): conserved positive charge across the unalignable N-terminal DNA-packaging arm (47.8% ± 9.3% `R+K` vs. 16.1% capsid baseline). (**D**) Branch-level evolutionary correlations (*r*_PIC_, solid; leave-one-out minimum, open) coupling unalignable betacoronavirus loops across separate structural genes (asterisks and dashed bars mark pairs that attenuate on the membrane-protein tree; Table S2B).

Keeping unalignable viral loops intact supports unsupervised motif discovery and cross-protein co-evolution scans across 14 viral proteomes (Fig. 4B,D and Table S2). Across 98 primate lentiviruses, comparing observed loops against shuffled sequences recovers the `N-X-S/T` sugar-attachment motif as the top pattern in 9 of 10 variable-loop bubbles versus 5 of 22 constant regions (OR = 30.6, *p* = 5.7 × 10^−4^), while conserved anchors isolate the filovirus mucin shield and betacoronavirus nucleocapsid RNA-packaging linker. Comparing evolutionary shifts across branches while controlling for recombination and nucleotide bias (*39*) reveals electrostatic coordination between separate betacoronavirus structural proteins: charge composition on the membrane (M) internal tail co-evolves with both the spike cleavage loop and the nucleocapsid linker across all four gene trees (*r* = +0.47 to +0.56, *q* ≤ 0.040; Fig. 4D and Table S2B).

Lossless archives also track engineered vaccine rearrangements, modular viral recombination, and kingdom-wide viral diversity without reference-alignment bias (Section S5.6 and Table S13). To keep oral polio vaccine strains from reverting to neurovirulence, the novel oral poliovirus vaccine (`nOPV2`) was engineered by relocating a 61-nucleotide RNA replication element (`cre5`) into the 5’ untranslated region while silently disabling its ancestral copy in gene `2C` (*40, 41*). Because standard surveillance pipelines align genomes against an older reference lacking that insert, curated reference-guided alignments silently delete 100% (36 of 36) of intact `cre5` vaccine elements. `SQUINT` preserves every relocated `cre5` element as a 63-column clade-restricted block, maps its homology back to ancestral `2C` (25-fold above shuffled controls), tracks recombination-driven loss of both vaccine safeguards across outbreak genomes, and pinpoints the sharp recombination boundary between outer capsid (`VP2–VP1`) and replication genes (`2A–3D`) across 84 *Enterovirus C* genomes (Table S13) (*42*). At the opposite extreme of divergence across 856 RNA-virus polymerases spanning three RNA-virus phyla (*43,44*), unsupervised compression separates double-stranded and negative-strand viral lineages at 98.8–100% purity, locks circularly permuted catalytic active-site motifs (`C-A-B` versus canonical `A-B-C`) (*45*) into universal cores, and rejects 44 of 44 unrelated proteins and shuffled decoys that global alignment merges.

## A non-positional *dN*/*dS* beyond sequence alignment

Standard natural-selection metrics such as *dN*/*dS* require aligned codon columns, so purifying conservation and adaptive diversification go unmeasured wherever residue positions scramble. To measure selection without column alignment, we track how rapidly a loop’s bulk chemical properties (aromatic content, net electric charge, total charged-residue fraction, hydropathy, flexible glycine-proline or polar content, viral sugar-attachment count, and overall amino-acid mix) drift across the family tree (Section S5.4). Each gene supplies its own internal neutral clock: we estimate silent mutation rates from flanking universal-core codons where any third DNA letter encodes the same amino acid, and simulate how fast the loop’s chemistry would drift under neutral mutation alone while preserving local base composition (*16,17,35*). Dividing observed chemical drift by simulated neutral drift defines the non-positional selection ratio *ψ* (*ψ <* 1 conserved by purifying selection, *ψ* = 1 neutral drift, *ψ >* 1 diversifying faster than neutral; calibrated at ∼ 5% false positives on point and birth–death indel-plus-slippage neutral simulations, Section S5.4 and Table S4).

Across 5,904 vertebrate bubbles (3,000 genes) and 76 viral bubbles, *ψ* uncovers a consistent cross-kingdom rule (Fig. 5A,B and Table S4). Whereas folded universal cores freeze nearly all chemical change, unaligned loops turn over specific amino-acid identities at 76% to 77% of neutral rates while tightly conserving net electric charge (median *ψ* = 0.29) and aromatic residue content (median *ψ* = 0.21 across the 4,842 aromatic-containing loops; 0.14 overall including 18.0% aromatic-free spacers). That split matches biophysical “stickers-and-spacers” models of protein condensates (*13,46,47*), in which conserved aromatic interaction “stickers” are separated by rapidly mutating flexible “spacers,” across 1,284 vertebrate loops (*IRS1*, *ADRA2A*, *AFF4*, *SFPQ*). Viral loops occupy both extremes of *ψ*. Net charge is frozen in the betacoronavirus nucleocapsid RNA-packaging linker (*ψ* = 0.004) (*48*) and evolves 9.4-fold faster than neutral drift at the coronavirus S1/S2 furin cleavage loop (*49*). Meanwhile, `N-X-S/T` sugar-attachment density is conserved in the filovirus mucin shield (*ψ* = 0.29; net charge *ψ* = 0.32) (*50*) and diversifies 2.0- to 2.7-fold faster than neutral across HIV-1 V1, V2, V4, and V5 antibody-escape shields (*14, 38*).

**Figure 5:**
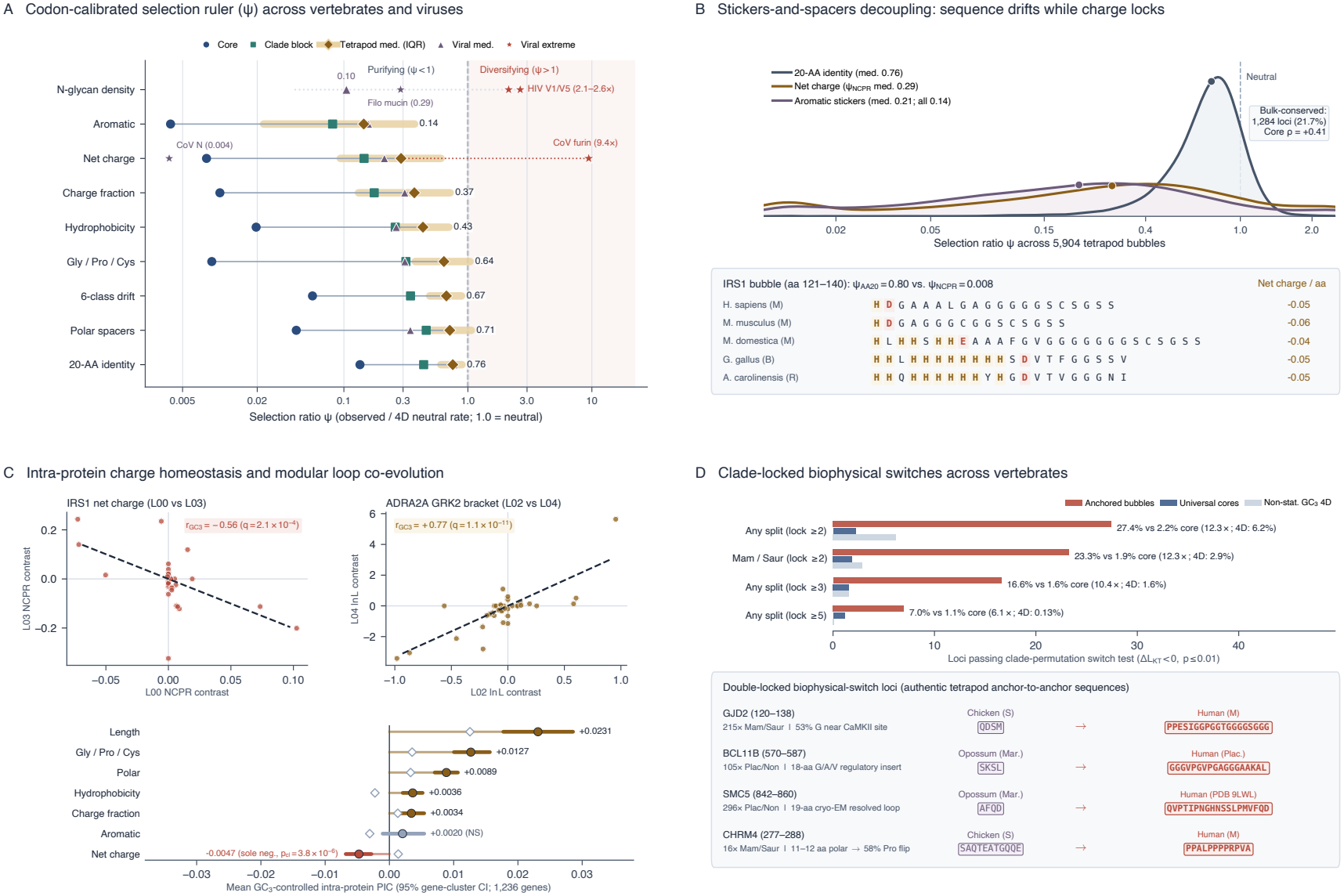
Silent-codon-calibrated selection ratios (*ψ*) reveal stickers-and-spacers conservation, charge homeostasis, and branch switches across unaligned loops. (**A**) Selection ratio *ψ* (observed chemical drift divided by flanking silent-codon neutral drift) across universal cores (*n* = 1, 748), clade blocks (*n* = 371), vertebrate bubbles (*n* = 5, 904, ochre), and viral bubbles (*n* = 76, plum). (**B**) Vertebrate bubble *ψ* distributions contrasting rapid amino-acid turnover (median 0.76) with conserved net charge (0.29) and aromatic stickers (0.21 across 4,842 aromatic-containing loops; 0.14 across all 5,904), illustrated by *IRS1* (*ψ*_AA20_ = 0.80 vs. *ψ*_NCPR_ = 0.008). (**C**) Compensatory charge changes in *IRS1* (*r*_GC3_ = −0.56), loop co-growth in *ADRA2A* (+0.77), and GC-controlled within-protein correlations across 112,726 loop pairs in 1,236 genes (*p*_cl_ = 3.8 × 10^−6^; diamonds, cross-protein controls). (**D**) Distribution-free branch-permutation switch rates (Δ*L*_KT_ *<* 0, *p* ≤ 0.01) across anchored bubbles (terracotta), universal cores (indigo), and non-stationary GC_3_ neutral controls (gray) at lock ratios ≥ 2, 3, and 5, alongside switches in *GJD2*, *BCL11B*, *SMC5*, and *CHRM4*.

How do unstructured regions maintain stable electrostatics when insertions double or triple their length? Comparing residue counts against loop length across vertebrate branches (Section S5, Fig. S8A, and Table S2) shows that hydrophobic and polar spacer residues expand nearly proportionally with loop length (log–log slopes 0.83–0.90). By contrast, cysteines, aromatics, and net electric charge grow sub-linearly (slope 0.42 for net charge), holding total charge nearly constant across twofold length changes as in microtubule-binding protein *MAP7* (*p* = 1.6 × 10^−15^). Separate unstructured loops within the same protein also buffer one another’s charge mutations. Across 1,236 multi-loop genes controlled for DNA GC-content shifts (*51*), net charge is the sole property shifted toward negative within-protein co-evolution across 112,726 loop pairs (mean *r*_GC3_ = −0.0047, *p*_cl_ = 3.8 × 10^−6^; Fig. 5C and Table S2). Strong charge compensation characterizes multi-loop scaffolds such as *IRS1* (*r*_GC3_ = −0.56, Table S5; versus loop co-growth in *ADRA2A*, +0.77 (*52*)). Finally, distribution-free branch-permutation compression tests (Δ*L*_KT_ *<* 0, *p* ≤ 0.01; Section S5.4) detect entire vertebrate branches jumping to a new conserved chemical profile across 16.6% to 27.4% of anchored bubbles. Branch switches occur 10.4- to 12.3-fold above folded universal cores (1.6–2.2%) and 4.4- to 55-fold above non-stationary GC-shift neutral simulations across lock thresholds (Fig. 5D and Table S4; continuous stabilizing-selection fits (*53*) confirm 4.5- to 10.2-fold excess over GC-shift nulls). These clade-locked biophysical switches enrich in mammalian synaptic, placental transcription-factor, and immune pathways (Fig. 6C) with twofold higher flanking phosphorylation, including regulatory shifts in neuronal gap-junction channel *GJD2* (*54*) and antiviral complex *SMC5*/6 (*55*).

**Figure 6:**
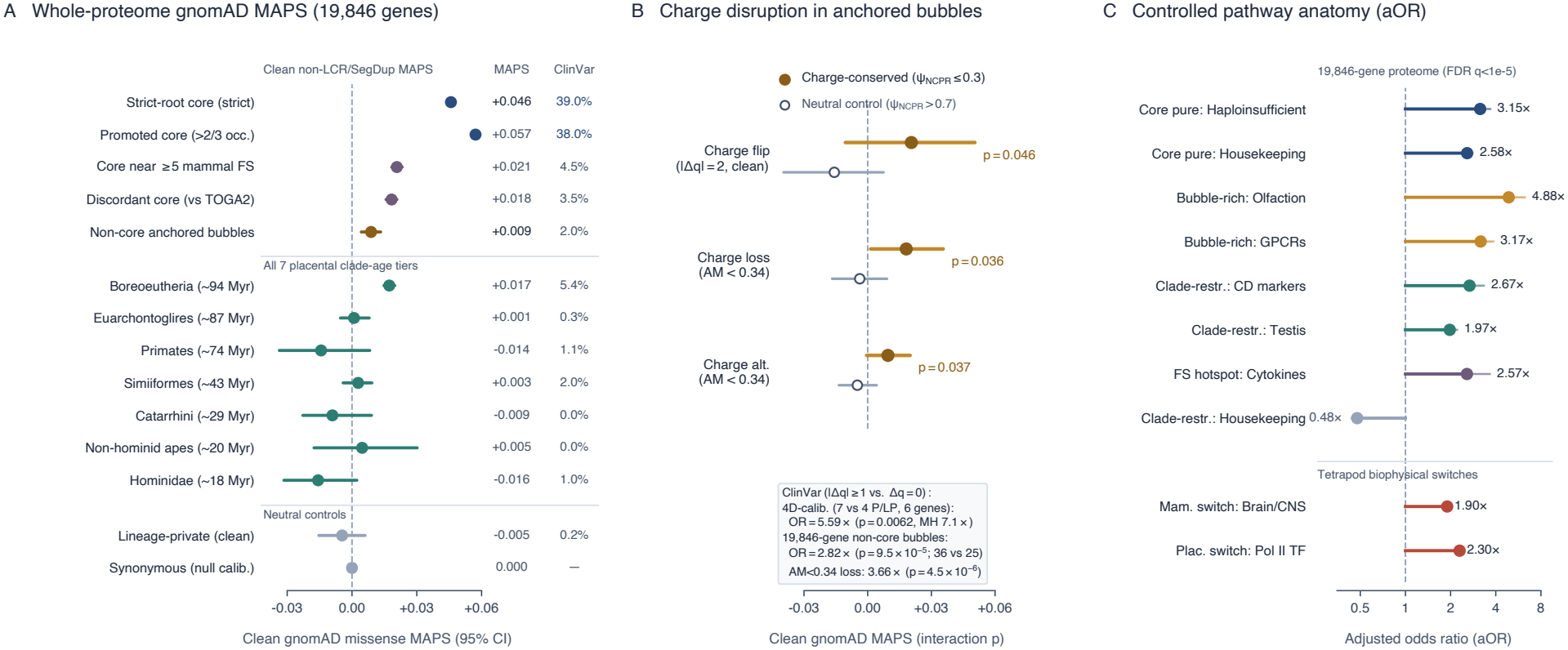
Human purifying selection and clinical disease mutations stratify across evolutionary regimes and validate conserved loop charge. (**A**) Non-repetitive, non-duplicated rare single-person variant excess in gnomAD v4.1 (`MAPS`, 95% bootstrap CI) and ClinVar missense pathogenicity across 19,846 human genes, stepping down from strict-root, *>* 2/3-promoted, and `TOGA2`-concordant cores across frameshift-bordering and discordant sites, non-core anchored bubbles, and all seven placental-mammal clade tiers to neutral human-private sequence. (**B**) Inside silent-codon-calibrated charge-conserved bubbles (*ψ*_NCPR_ ≤ 0.30, ochre) versus neutral control bubbles (*ψ*_NCPR_ *>* 0.70, open), charge-altering variants show purifying `MAPS` excess at `AlphaMissense`-benign (*<* 0.34) positions and 5.59-fold ClinVar pathogenicity enrichment (replicating at 2.82-fold across 19,846 mammalian genes; 3.66-fold for charge loss at `AlphaMissense`-benign sites). (**C**) Covariate-adjusted pathway odds ratios across 19,846 human genes (*q* ≤ 5.3 × 10^−6^) alongside mammalian brain and placental transcription-factor switches (*q* ≤ 0.007).

## Natural selection and human disease risk across the four homology regimes

If these four evolutionary regimes reflect genuine molecular function, both natural selection in living human populations and clinical disease mutations should separate cleanly across them. Mapping `SQUINT` archives from 19,946 mammalian gene alignments (*25, 56*) (up to 862 placental mammals) onto 19,846 human reference genes places 18.9 million gnomAD v4.1 exome variants, 3.25 million ClinVar clinical reports, and 70.1 million `AlphaMissense` predictions into their evolutionary regime (Fig. 6A and Table S11). Because clinical testing focuses on well-known folded domains, we pair ClinVar disease rates with an unbiased population-genetic measure of purifying selection (`MAPS`; Section S5.5), which measures the excess of single-individual gnomAD variants above neutral mutation rates. Both clinical disease risk and human purifying selection step down cleanly across regimes (Fig. 6A). Across non-repetitive, non-duplicated coding regions (Section S5.5), constraint peaks in strict universal cores (39.0% of ClinVar missense variants and 85.7% of small insertions or deletions pathogenic) and matches closely in *>* 2/3-occupancy promoted deep-mammal cores (38.0% pathogenic, `MAPS` +0.057). Constraint then steps down across all seven placental clade-block tiers from older Boreoeutherian modules (5.4% pathogenic, `MAPS` +0.017) to younger euarchontoglire, monkey, and ape modules (≤ 2.0% pathogenic, near-zero `MAPS`; Table S11C), and vanishes in unaligned human-private sequence (0.2% pathogenic, `MAPS` −0.005). Notably, strictly non-core anchored bubbles still experience clear purifying selection in living human populations (`MAPS` +0.009, *p <* 10^−4^ across 254,683 mammalian bubble residues; +0.009 to +0.014 across 450-Myr vertebrate bubbles) despite uniformly benign `AlphaMissense` scores and sparse clinical reporting (1.2–2.0% ClinVar pathogenicity; Tables S9B and S11A).

Comparing `SQUINT` against genome-wide `TOGA2` mammalian alignments (*25, 56*) across 250 million human–mammal codon pairs shows 95.5% core agreement (34.3% ClinVar pathogenicity; Fig. 6A and Table S11). Across the discordant 4.5% within the very same human genes, clinical pathogenicity drops five- to sevenfold at shifted or clade-restricted positions and more than fortyfold (down to 0.78%) at residue pairs `TOGA2` forces into shared columns that `SQUINT` leaves unaligned. Even inside universal cores, human codons bordering frequent repaired non-human frameshifts tolerate four- to fivefold more in-frame human insertions and deletions and carry nearly sixfold lower clinical pathogenicity (Table S11).

Gene functions likewise separate across regimes after controlling for gene length, disorder, and GC content (Fig. 6C and Table S11): universal-core genes enrich roughly threefold in essential housekeeping and dosage-sensitive disease programs, clade-restricted modules enrich two- to threefold in reproduction and immune signaling, and bubble-rich genes enrich three- to fivefold in olfactory and G-protein-coupled signaling receptors. Combining human clinical variants with our silent-codon *ψ* screen pinpoints disease-causing mutations in liquid-like loops where column-based AI predictors are blind (Fig. 6B and Table S9). Inside unstructured vertebrate loops with conserved net electric charge (*ψ*_NCPR_ ≤ 0.30), human mutations that alter residue charge carry 5.6-fold higher clinical pathogenicity than charge-preserving mutations (3.9% versus 0.7%, 11 pathogenic variants across 8 genes, Fisher *p* = 0.0062, within-gene Mantel–Haenszel OR = 7.1, *p* = 0.043; 4.4-fold at `AlphaMissense`-benign sites). That clinical enrichment replicates proteome-wide across 19,846 mammalian genes (2.82-fold, *p* = 9.5 × 10^−5^; 3.66-fold for charge-loss mutations in `AlphaMissense`-benign bubbles, *p* = 4.5 × 10^−6^; Table S9C). This screen recovers pathogenic charge-disrupting mutations in collagen *COL17A1*, chloride channel *CLCN1*, thyroid transporter *SLC16A2*, and polycystic kidney disease gene *PKD1*, alongside human-constrained chemical switches in neurodevelopmental and immune regulators *BCL11B*, *SMC5*, and *GJD2*.

Many unstructured loops also act as cellular signaling switches, where kinase enzymes attach phosphate groups to serine or threonine residues to turn protein functions on or off, as recently mapped across human and mouse proteins by `AlphaFold Kinome` (*57*). Because flexible loops shift length and residue order between species, forced one-to-one alignment columns pair over half of human phosphorylation sites against gaps or non-phosphorylated mouse residues, and column-based `AlphaMissense` labels mutations at over 90% of non-core switches benign (Section S5.5). Stopping column alignment and comparing `SQUINT` bubbles as intact homologous loops nearly doubles exact per-site human–mouse kinase recovery over forced alignment across all 3,488 unshared loop sites (24.6% versus 13.0%, paired McNemar *p* = 2.4 × 10^−122^) and flags mammalian charge switches where kinase partners rewire. Recovery rises 2.7-fold across 1,191 twilight loop sites at ≤ 35% identity (16.9% versus 6.2%, *p* = 1.2 × 10^−38^) and holds below 25% identity (15.2% versus 9.9%, *p* = 3.1 × 10^−5^; *p* = 2.8 × 10^−38^ over unrelated loops; Section S5.5). Inside these `AlphaMissense`-benign bubbles, living human populations selectively purge mutations that destroy top-confidence phosphorylation sites (*p* = 0.0048) while tolerating swaps between phosphorylatable serine and threonine, which helps pinpoint clinical disease variants such as DNA-damage checkpoint mutation *SMC1A* `S957F`.

## Multi-scale homology across comparative biology

For four decades, comparative genomics has forced evolving genes (which combine crystal-like folded scaffolds, branch-specific modular additions, and liquid-like flexible loops) onto a single flat coordinate grid, or trimmed away everything that refused to fit. Reformulating alignment as lossless compression against each sequence’s own composition and repeat baseline solves a more general scientific problem: automatic coordinate-resolution selection across evolving objects. With an exact zero-bit stopping rule (Δ*L* = 0), shared ancestry is tracked at individual positions across all species in universal cores, at branch-specific positions in clade-restricted blocks, and as intact chemical ensembles in compositional bubbles and clade-locked biophysical switches (Fig. 1A). Once positional alignment stops where one-to-one coordinates end, the non-universal tenth to fifth of vertebrate proteins and most of deep viral diversity (Fig. S9) stop looking like noise. Instead, they resolve into fast-adapting branch exons, relocated regulatory elements in live viral vaccines, and flexible loops governed by charge homeostasis and branch-specific chemical shifts.

This multi-scale resolution also explains a shared blind spot across genome-wide alignment pipelines and deep protein foundation models. Reference-projected mammalian alignments such as `TOGA2` (*25, 56*) capture 95.5% of human–mammal codon pairs accurately, yet forcing the remaining 4.5% or draft assembly frameshifts into flat columns manufactures *p <* 10^−30^ false selection signals while masking five- to fortyfold drops in human clinical disease risk. Modern structure and variant predictors (`AlphaFold, ESM-2, AlphaMissense`) inherit the complementary blind spot (*29, 37, 58*): trained on empirical substitution tables or flat alignments of folded cores, their pathogenicity predictions collapse to benign baselines wherever positional coordinates scramble and 3D structure remains liquid-like. Grounding compression in genetic-code chemistry and silent-codon neutral clocks recovers purifying and pathogenic charge constraints across unstructured loops without requiring aligned positions or rigid folds.

More broadly, lossless tree-indexed archives (`.hdb`, already streamable in a web browser across 19,946 human–mammal genes) act as a drop-in upgrade for coding, viral, and disordered sequences, exporting clean core or clade FASTA alignments directly to existing downstream tools. Because the Δ*L* = 0 stopping rule requires only pitting a generative evolutionary model against a repeat-aware self-compressor, the same coordinate-selection principle transcends linear sequence comparison. When viral or cellular proteins diverge past sequence recognition (*59*), 3D structure aligners (*60,61*) can still match shared folds, yet repetitive helix and sheet runs in encoded structural strings inflate false matches under standard significance tests (*62*). Pairing structural encodings with `SQUINT`’s repeat-aware baseline offers a calibrated bridge between sequence and fold homology, while extending Δ*L* = 0 from single-locus trees (which require regional slicing on mosaic recombinants) to branch-crossing recombination graphs under explicit memory bounds (Section S6.1) and non-coding enhancers will bring mosaic and regulatory genomes into the same lossless archive. Knowing where positional alignment ends brings the rest of the genome into quantitative view.

## Supporting information

Supplementary Information (Sections S1-S6, Figures S1-S9, Tables S1-S13)

## Acknowledgments

We thank M. Hiller and the `TOGA2` team for making genome-wide mammalian orthology alignments publicly available ahead of publication.

## Data availability

All benchmark cohorts, vertebrate orthology panels, viral genome sets, and structural or human-genetic annotations come from public repositories (BAliBASE, `HomFam`, Prefab4, SABRE, Greengenes, GenBank, LANL HIV, `RdRp-scan, enterovirus-genbank-curated`, NCBI RefSeq, Zoonomia TOGA and `TOGA2` (*25,56*), VGP, `AlphaFold` DB, `AlphaFold` Kinome, `AlphaMissense`, MobiDB, UniProtKB, Human Protein Atlas, gnomAD v4.1, and ClinVar). All 19,946 `SQUINT` mammalian multi-scale homology archives derived from Zoonomia `TOGA2` (`.hdb.zst` and browser-streamable `.hnex.gz`) are publicly archived at Hugging Face (https://doi.org/10.57967/hf/12194), while cohort manifests, provenance tables, figure datasets, and audited benchmark summaries are permanently archived at Zenodo (https://doi.org/10.5281/zenodo.24884496).

## Code availability

The `SQUINT` Rust command-line tool, lossless SQLite archive format (.hdb), WebAssembly browser workbench (with live mammalian gene streaming), benchmark and figure reproduction scripts, and full agent-workflow provenance are available at https://github.com/veg/squint (with companion viral polymerase and enterovirus surveillance pipelines at https://github.com/sdwfrost/squint-rdrp-study and https://github.com/sdwfrost/squint-enterovirus-study) and permanently archived at Zenodo (https://doi.org/10.5281/zenodo.24884496).

## Author contributions

S.L.K.P. conceived the study, formulated the lossless compression framework, directed software development and empirical analyses, and wrote the manuscript; S.D.W.F. contributed to software engineering, algorithmic evaluation, viral polymerase and enterovirus analyses, and manuscript revision. M.C., N.L.C., D.E., S.K., V.J.L., and K.D.M. contributed to comparative mammalian and evolutionary genetics evaluation, study design, and manuscript revision; O.A.M., D.L.R., and S.L. contributed to viral comparative and structural alignment evaluation and manuscript revision, while S.J.K.P., D.P.M., and A.N. contributed to biochemical and translational interpretation, study design, comparative genomic infrastructure, and manuscript writing.

## AI disclosure

Large language model and agentic coding tools (Google Gemini / Antigravity and Anthropic Claude) were used under author direction to assist with software engineering, analysis pipeline and plotting automation, adversarial code auditing, and manuscript editing. The authors independently verified all mathematical derivations, computational implementations, empirical results, figures, and citations and take full responsibility for the work.

