## Supplementary Information (Sections S1-S6, Figures S1-S9, Tables S1-S13) for "Lossless compression resolves a multi-scale hierarchy of sequence homology"

[*]Corresponding author. Email: spond@temple.edu


This supplement specifies the exact mathematical formulation compiled into the `SQUINT` Rust codebase (`mdl.rs`, `models.rs`, `transducer.rs`, `multiseq.rs`, and `storage.rs`). It also documents the statistical protocols, negative-control audits, and benchmark validation tables supporting Experiments 1, 2, and 3A alongside large-scale alignment, ablation, sensitivity, biological-anatomy, and human-genetics audits (Sections S5–S6; Tables S2–S9). All internal description lengths and Kraft-tight log-probabilities are evaluated in natural units (nats, base $e$, where $1 \text{ nat} = 1/\ln 2 \approx 1.4427 \text{ bits}$). Table S1 consolidates every mathematical symbol, its domain or units, and its biological meaning across the main text and this document.

#### S1 Lossless MDL Alignment Objective and Independent Null Compressor

##### Architectural Synopsis

Every homology call in `SQUINT` pits two complete, prefix-free probabilistic encoders over raw sequence strings against one another. The independent null encoder transmits each sequence separately, whereas the joint evolutionary encoder transmits one sequence conditioned on the other. This section details the exact Kraft-tight integer length codes, the causal single-sequence baseline compressor combining prequential Dirichlet–Multinomial composition learning with Fixed-Share tandem-repeat experts, and the zero-bit alignment stopping rule in

**Table S1**: Consolidated notation and state dictionary across the main text and Supplementary Information.

| Symbol | Domain / Units | Mathematical or biological meaning |
| --- | --- | --- |
| $X, Y; L_X, L_Y$ | $\Sigma^{L_X}, \Sigma^{L_Y}; \mathbb{Z}_{\geq 0}$ | Input sequences over alphabet $\Sigma$ ($K = \lvert\Sigma\rvert \in \{4, 20, 61, 62\}$) and token lengths |
| $L_{\mathbb{N}}(n), L_{\text{geo}}(n)$ | $\mathbb{R}_{>0}$ (nats) | Exact Elias–Rissanen prefix code ($L_0$) and geometric length prior ($L_{\text{joint}}, \mu_0 = 350$) |
| $M_0(\cdot \mid X_{<i}), L_0(X)$ | $\Delta_{K-1}; \mathbb{R}_{>0}$ (nats) | Causal prequential composition + period-1–12 repeat baseline and self-information |
| $L_{\text{ind}}, L_{\text{joint}}, \Delta L$ | $\mathbb{R}$ (nats) | Independent sum $L_0(X) + L_0(Y)$, joint homology code length, and bit gain $L_{\text{ind}} - L_{\text{joint}}$ |
| $\rho_i^{(X)}, \rho_j^{(Y)}$ | $[0, 0.99]$ | Bidirectional parent repeat weight and causal target repeat weight from Fixed-Share mixture |
| $z_{a,k}$ | $\mathbb{R}$ (SD units) | Standardized intrinsic physicochemical coordinate $k \in \{0, \ldots, 4\}$ of amino acid $a$ |
| $A_{ab}$ | $\mathbb{R}_{\geq 0}$ | Combinatorial 64-codon genetic-code mutational accessibility between amino acids $a$ and $b$ |
| $\psi_{m,a}, \pi_m(a)$ | $[0, 1]; \Delta_{19}$ | Partition-of-unity membership of residue $a$ in biophysical site niche $m \in \{0, \ldots, 7\}$ and niche law |
| $P_{\text{AA}}, P_{\text{NT}}, P_{\text{cod}}$ | Row-stochastic | Alignment-free protein ($20 \times 20$), DNA ($4 \times 4$), and telescoping codon ($61/62$) Markov kernels |
| $R_g(x, z), R_{\text{coarse}}(i, z)$ | $\mathbb{R}_{>0}$ | Universal copula ratio $P_{\text{univ}}(z \mid x; g)/\pi_{\text{univ}}(z)$ and upstream bubble-window average ratio |
| $\mathcal{S}_{\text{FB}}$ | 7 discrete states | Transducer states $\{\text{PRE}_Y, \text{M}, \text{D}, \text{I}, \text{BX}, \text{BY}, \text{POST}_Y\}$ for Forward–Backward summation |
| $Z_{\text{path}}(L_X, L_Y; g)$ | $\mathbb{R}_{>0}$ | Full unbanded path partition function normalizing length-$L_Y$ transducer paths at regime $g$ |
| $P_{\text{hom}}, P_{\text{pos}}(i, j)$ | $[0, 1]$ | Logistic sequence homology posterior $(1 + e^{-\Delta L})^{-1}$ and symmetrized pair-match posterior |
| $\mathcal{S}_{\text{FS}}, \Delta L_{\text{FS}}$ | 3 states; $\mathbb{R}_{\geq 0}$ (nats) | Codon frameshift DP states $\{\text{S}_{\text{BASE}}, \text{S}_{\text{EXC}+1}, \text{S}_{\text{EXC}-1}\}$ and coding surcharge |
| $\tau_{\text{fine}}, \mathcal{J}_{\text{cohort}}$ | $0.50; \mathbb{R}$ | Bayes fine-merge threshold ($P_{\text{eff}} > 0.50$) and cohort multi-sequence MDL objective |
| $\text{rel}_{ab}, w_{ab}$ | $[0, 1]; \mathbb{R}_{\geq 0}$ | Consensus pairwise edge reliability and distance-decayed profile weight $\nu_a \nu_b \, \text{rel}_{ab} \, e^{-0.35 d_{ab}}$ |
| $L_{\text{KT}}(\mathbf{c}; \alpha), \Delta L_{\text{KT}}$ | $\mathbb{R}$ (nats) | Krichevsky–Trofimov universal code ($\alpha = 0.5$) and shared-vs-split bubble MDL contrast |
| $N_{\text{eff}}(C \mid u)$ | $[1, \lvert C\rvert]$ | Gerstein–Sonnhammer–Chothia phylogenetic effective taxon count for clade $C$ below split $u$ |
| $r_{\text{PIC}}, r_{\text{GC3}}$ | $[-1, 1]$ | Origin-through Felsenstein contrast correlation and gene-level $\text{GC}_3$ partial-PIC correlation |
| $\alpha, \beta, \omega$ | $\mathbb{R}_{\geq 0}$ | Site-level synonymous rate, nonsynonymous rate, and rate-weighted ratio $\sum \beta / \sum \alpha$ |
| $Q_{\text{neutral}}, b_e^{(\text{4D})}$ | $61 \times 61; \mathbb{R}_{>0}$ | Reversible neutral codon rate matrix ($\omega = 1$) and 4D-calibrated neutral branch length |
| $\psi, \Delta\text{AIC}_c$ | $\mathbb{R}_{\geq 0}; \mathbb{R}$ | Non-positional selection ratio (observed/neutral drift) and corrected Akaike model margin |

`src/mdl.rs`. Enforcing strict probability normalization over all finite strings guarantees that chance matches inside low-complexity or repetitive tracts never manufacture spurious compression gains.

#### S1.1 Exact Kraft-Tight Primitives and Sequence Length Codes

Let $\Sigma$ denote a finite sequence alphabet of size $K = |\Sigma|$, taking $K = 4$ for DNA, $K = 20$ for proteins, and $K \in \{61, 62\}$ for sense codons. In codon mode, the standard 61-codon table applies unless unsupervised cohort screening finds fewer than 0.4% internal `TAA/TAG` stops alongside at least 0.8% internal `TGA` triplets, in which case the 62-codon mitochondrial table assigns `TGA` to tryptophan. Under Rissanen's Minimum Description Length (MDL) principle (*1, 2*), every code length $L(X) = -\ln P(X)$ in nats maps to a probability mass $P(X) = e^{-L(X)}$ summing to at most unity across all finite strings $\Sigma^*$. For standalone single-sequence archival description (`SingleSeqNullProfile::total_nats` in `src/mdl.rs`), sequence length $n = |X| \in \mathbb{Z}_{\geq 0}$ uses an exact telescoping Elias–Rissanen universal prefix code:

$$L_{\mathbb{N}}(n) = \begin{cases} \ln 2, & n = 0, \\ -\ln\Big[\underbrace{\tfrac{\ln 2}{2}\big(\tfrac{1}{\ln(n+1)} - \tfrac{1}{\ln(n+2)}\big)}_{\text{exact telescoping mass } P_{\mathbb{N}}(n)}\Big], & n \geq 1. \end{cases} \tag{S1}$$

Because adjacent reciprocal-logarithm differences telescope to $1/\ln 2$, the total probability mass sums identically to unity across all non-negative integers with zero truncation error. Inside pairwise transducer scoring (`PreparedSeq` and `evaluate_pair_homology_prepared` in `src/transducer.rs` and `src/hybrid.rs`), sequence lengths under both the independent null $L_{\text{ind}}$ and the conditional homology model $L_{\text{hom}}$ use the identical normalized geometric length prior with mean $\mu_0 = 350.0$ tokens and survival parameter $\eta = \mu_0/(\mu_0 + 1)$:

$$L_{\text{geo}}(L_Y) = -\ln(1 - \eta) - L_Y \ln \eta, \qquad \sum_{L_Y=0}^{\infty} e^{-L_{\text{geo}}(L_Y)} = 1. \tag{S2}$$

For unordered compositional blocks and cohort column urns, `SQUINT` evaluates exchangeable Dirichlet–Multinomial sequence probabilities via a nine-term Lanczos approximation to $\ln \Gamma(z)$. Given residue count vector $\mathbf{c} = (c_1, \ldots, c_K)$ summing to $N$ and concentration vector $\boldsymbol{\alpha} = (\alpha_1, \ldots, \alpha_K)$ with $\alpha_0 = \sum_a \alpha_a$, the ordered-string Pólya-urn log-probability omits the multinomial ordering factor:

$$\ln P_{\text{DM}}(\mathbf{y} \mid \boldsymbol{\alpha}) = \underbrace{\ln \Gamma(\alpha_0) - \ln \Gamma(\alpha_0 + N)}_{\text{normalizing total count } N} + \sum_{a=1}^{K} \underbrace{\left[\ln \Gamma(\alpha_a + c_a) - \ln \Gamma(\alpha_a)\right]}_{\text{per-symbol exchangeability gain}}. \tag{S3}$$

Omitting $N!/\prod_a c_a!$ guarantees $\sum_{\mathbf{y} \in \Sigma^N} P_{\text{DM}}(\mathbf{y} \mid \boldsymbol{\alpha}) = 1$ exactly over all $K^N$ ordered strings of length $N$. The same formula extends continuously to fractional phylogenetically de-replicated counts $c_a \in \mathbb{R}_{\geq 0}$ in both cohort column scoring and bubble audits.

#### S1.2 Causal Composition- and Repeat-Aware Baseline

Standard alignment statistics score matches against a memoryless background distribution, which credits chance identity inside homopolymers, tandem microsatellites, and compositionally biased tails. `SQUINT` replaces that static null with a strictly causal single-sequence compressor $M_0(x_i \mid X_{<i})$ that adapts to both local residue composition and tandem repeats. At index $i \in \{0, \ldots, L-1\}$, let $c_{<i}(a)$ count prior occurrences of token $a$ across positions $0, \ldots, i-1$ and let $N_{<i} = \sum_a c_{<i}(a)$. Using genetic-code background frequencies $\pi_0(a)$ and Dirichlet concentration $\alpha_0 = \max(0.5K, 2.0)$, the prequential compositional expert assigns probability:

$$P_{\text{comp}}(a \mid X_{<i}) = \frac{c_{<i}(a) + \alpha_0 \pi_0(a)}{N_{<i} + \alpha_0}. \tag{S4}$$

Alongside composition, the compressor tracks $P_{\max} = 12$ tandem-slippage repeat experts indexed by lag period $p \in \{1, \ldots, 12\}$. When $p \leq i$ and the lag-$p$ predecessor $x_{i-p}$ is not a full wildcard, period expert $p$ emits a smoothed copy distribution with floor $\varepsilon_{\text{rep}} = 0.02$:

$$P_{\text{rep}}^{(p)}(a \mid X_{<i}) = \frac{\varepsilon_{\text{rep}}}{K} + (1 - \varepsilon_{\text{rep}}) \frac{\mathbb{I}[a \in \mathcal{M}_{i-p}]}{|\mathcal{M}_{i-p}|}. \tag{S5}$$

Here $\mathcal{M}_{i-p} \subseteq \Sigma$ denotes the compatible state set of the IUPAC bitmask at position $i - p$. Whenever $p > i$ or $\mathcal{M}_{i-p} = \Sigma$, expert $p$ falls back cleanly to $P_{\text{comp}}(\cdot \mid X_{<i})$ so exact normalization holds at every site.

The compositional expert ($p = 0$) and the twelve repeat experts ($p = 1, \ldots, 12$) combine inside a causal Fixed-Share Bayesian switching mixture with normalized weights $w_i(0), \ldots, w_i(12)$. Initial weights place $w_0(0) = 0.98$ on composition and $w_0(p) = 0.02/12$ on each repeat period, forming the causal predictive law:

$$M_0(a \mid X_{<i}) = \underbrace{w_i(0) P_{\text{comp}}(a \mid X_{<i})}_{\text{local composition expert}} + \underbrace{\sum_{p=1}^{12} w_i(p) P_{\text{rep}}^{(p)}(a \mid X_{<i})}_{\text{period-1 to period-12 repeat experts}}. \tag{S6}$$

After observing $x_i$ (or summing compatible states in a partial ambiguity mask $\mathcal{M}_i$), Bayes' rule produces posterior weights $\tilde{w}_i(p) \propto w_i(p)\, P^{(p)}(\mathcal{M}_i \mid X_{<i})$. A Fixed-Share transition then updates the prior for step $i + 1$ using repeat entry probability $\gamma_{\text{in}} = 0.008$ (about 4.8 nats to enter a repeat) and persistence $\gamma_{\text{stay}} = 0.95$ (mean run length 20 tokens):

$$w_{i+1}(0) = \tilde{w}_i(0)(1 - \gamma_{\text{in}}) + \left( \sum_{p=1}^{12} \tilde{w}_i(p) \right)(1 - \gamma_{\text{stay}}), \qquad w_{i+1}(p) = \tilde{w}_i(p)\gamma_{\text{stay}} + \frac{\tilde{w}_i(0)\gamma_{\text{in}}}{12}. \tag{S7}$$

Full wildcards ($\mathcal{M}_i = \Sigma$) add zero nats and leave prefix counts untouched, whereas partial ambiguity masks distribute fractional posterior weight across compatible states. Summing causal negative log-probabilities and adding the matched pairwise geometric length header from Eq. (S2) yields total self-information inside pairwise scoring (`PreparedSeq::l0_nats`; standalone single-sequence archival totals replace $L_{\text{geo}}$ with $L_{\mathbb{N}}$ from Eq. (S1)):

$$L_0(X) = L_{\text{geo}}(L_X) - \sum_{i=0}^{L_X - 1} \ln M_0(\mathcal{M}_i \mid X_{<i}). \tag{S8}$$

Every site also records causal repeat occupancy $\rho_i^{(Y)} = \text{clip}\big(\sum_{p \leq i,\, \mathcal{M}_{i-p} \neq \Sigma} w_i(p), 0, 0.99\big)$. Because the conditioning parent $X$ is transmitted in full before decoding $Y$, a reverse-pass Fixed-Share sweep computes bidirectional parent repeat occupancy $\rho_i^{(X)} = \max(\rho_{i,\text{fwd}}^{(X)}, \rho_{i,\text{rev}}^{(X)})$ to mark repeat starts accurately while keeping $Y$ strictly causal.

##### S1.3 Zero-Bit Stopping Rule and Symmetrized Pairwise Objective

For any sequence pair $(X, Y)$, the independent null description length equals the exact sum $L_{\text{ind}}(X, Y) = L_0(X) + L_0(Y)$. Under the homologous hypothesis, transmitting $X$ via $L_0(X)$ and $Y$ via the path-marginalized transducer $P_T(Y \mid X)$ (Section S3) costs $L_{\text{hom}}(X \to Y) = L_0(X) + L_{\text{geo}}(L_Y) - \ln P_T(Y \mid X)$ nats. Symmetrizing both encoding directions and adding any pairwise inline codon frameshift description surcharge $\Delta L_{\text{FS}} \geq 0$ yields the joint code length and net bit gain:

$$\Delta L(X, Y) = \underbrace{L_0(X) + L_0(Y)}_{L_{\text{ind}}(X,Y)} - \underbrace{\left[\tfrac{1}{2} L_{\text{hom}}(X \to Y) + \tfrac{1}{2} L_{\text{hom}}(Y \to X) + \Delta L_{\text{FS}}\right]}_{L_{\text{joint}}(X,Y)}. \tag{S9}$$

Because both $L_0$ in $L_{\text{ind}}$ and $L_{\text{hom}}$ apply the identical geometric length code $L_{\text{geo}}(\cdot; \mu_0 = 350.0)$ to $L_X$ and $L_Y$, length priors cancel identically in $\Delta L(X, Y)$ (as verified empirically against matched $L_{\mathbb{N}}$ in Table S8 Panel C); in multi-sequence cohorts, cohort provenance charges each repaired sequence's frameshift surcharge once per repaired sequence rather than per pair. Under an equal prior between independent descent and shared ancestry, the pairwise homology posterior follows the logistic map $P_{\text{hom}}(X, Y) = (1 + e^{-\Delta L(X,Y)})^{-1}$ (clamped at $\pm 40$ nats). The boundary $\Delta L = 0$ acts as a calibrated zero-bit stopping rule: wherever joint coding fails to beat the independent composition-and-repeat baseline, $P_{\text{hom}} \leq 0.50$ and the sequences stay unaligned. Because both terms define valid prefix codes over $\Sigma^* \times \Sigma^*$, positive gain $\Delta L > 0$ certifies statistical compression over the sequence's own repetitive structure without arbitrary E-value cutoffs.

#### S2 Alignment-Free Evolutionary Physics

##### Architectural Synopsis

Empirical substitution matrices such as BLOSUM and LG encode the biases of the pre-aligned protein databases from which they were tallied (*3,4*). This section derives the alignment-free protein, nucleotide, and codon Markov transition kernels compiled into `src/models.rs` and `src/alphabet.rs`. By combining the combinatorial mutational topology of the 64-codon genetic code with five isolated physicochemical properties across eight partition-of-unity site niches, `SQUINT` models both conservative structural cores and fast surface drift across arbitrary evolutionary timescales without structural training data.

##### S2.1 Intrinsic Amino-Acid Coordinates and Genetic-Code Accessibility

Each of the 20 canonical amino acids (`ACDEFGHIKLMNPQRSTVWY`) carries five experimentally measured isolated-residue properties stored in `AA_INTRINSIC_PROPS`. The first three coordinates record Kyte–Doolittle hydropathy ($k = 0$), Grantham polarity ($k = 1$), and Grantham volume divided by 100 ($k = 2$). The remaining two coordinates encode net formal charge $q_a$ at pH 7.4 with histidine at +0.2 ($k = 3$) and aromatic $\pi$-ring electron count ($k = 4$: 6 for Phe and Tyr, 5 for His, 9 for Trp, and 0 otherwise). Each axis is standardized across all 20 amino acids to zero mean and unit population standard deviation:

$$z_{a,k} = \frac{x_{a,k} - \mu_k}{\sigma_k}, \qquad \mu_k = \frac{1}{20} \sum_{a=0}^{19} x_{a,k}, \qquad \sigma_k = \sqrt{\frac{1}{20} \sum_{a=0}^{19} (x_{a,k} - \mu_k)^2}. \tag{S10}$$

Default background frequencies $\pi_0$ derive solely from alphabet symmetry and codon degeneracy: DNA uses uniform $\pi_0(b) = 1/4$, sense codons use $\pi_0(c) = 1/N_{\text{sense}}$, and proteins use $\pi_0(a) \propto |\mathcal{C}_a| + 0.5$, where $\mathcal{C}_a$ is the sense-codon set for amino acid $a$. Mutational accessibility between distinct amino acids $a \neq b$ is tallied combinatorially across all codon pairs $(c_1, c_2) \in \mathcal{C}_a \times \mathcal{C}_b$ under the standard genetic code. Each codon pair receives weight $w(c_1, c_2) = 2.0$ for a single transition, 1.0 for a single transversion, 0.25 for two nucleotide differences, and 0.06 for three differences. Blending the shortest mutational bridge equally with the average codon-pair accessibility defines the symmetric accessibility matrix:

$$A_{ab} = \frac{1}{2} \underbrace{\max_{(c_1,c_2) \in \mathcal{C}_a \times \mathcal{C}_b} w(c_1, c_2)}_{\text{shortest mutational bridge}} + \frac{1}{2} \underbrace{\frac{1}{|\mathcal{C}_a|\,|\mathcal{C}_b|} \sum_{c_1 \in \mathcal{C}_a} \sum_{c_2 \in \mathcal{C}_b} w(c_1, c_2)}_{\text{mean codon-pair accessibility}}. \tag{S11}$$

#### S2.2 Eight Partition-of-Unity Site Niches and Protein Markov Kernel

Amino-acid replacements unfold inside heterogeneous structural microenvironments rather than one uniform pool. `SQUINT` captures this biophysical variation through a fixed, alignment-free physicochemical prior comprising eight partition-of-unity site niches ($m = 0, \ldots, 7$) whose memberships $\psi_{m,a} = \exp(\ell_{m,a}) / \sum_{r=0}^{7} \exp(\ell_{r,a})$ sum identically to unity for every residue $a$. Rather than fitting weights to any pre-aligned protein database, the linear logits $\ell_{m,a}$ and relative rates $r_m$ encode textbook structural classes directly from the standardized coordinates $z_{a,k}$. Letting $I_{\text{PGC}}(a) = \mathbb{I}[a \in \{\text{P}, \text{G}, \text{C}\}]$, $q_a^+ = \max(q_a, 0)$, and $q_a^- = \max(-q_a, 0)$, the table below lists all eight niches, relative rates $r_m$, and exact linear logits $\ell_{m,a}$ compiled in `src/models.rs`:

| Niche $m$ | Biophysical microenvironment | Rate $r_m$ | Exact niche membership logit $\ell_{m,a}$ |
|:---:|:---|---:|:---|
| 0 | Hydrophobic aliphatic core | 0.65 | $2.2z_{a,0} - 1.2z_{a,1} - 2.0\lvert q_a\rvert - 0.8z_{a,4} - 2.0I_{\text{PGC}}(a)$ |
| 1 | Aromatic core | 0.55 | $2.6z_{a,4} + 0.8z_{a,2} - 1.5\lvert q_a\rvert$ |
| 2 | Small buried site | 0.75 | $-2.2z_{a,2} - 1.5\lvert q_a\rvert - 1.2z_{a,4} - 1.5\mathbb{I}[a = \text{C}]$ |
| 3 | Polar surface | 1.15 | $1.2z_{a,1} - 0.6z_{a,0} - 2.2\lvert q_a\rvert - 0.8z_{a,4} - 1.5I_{\text{PGC}}(a)$ |
| 4 | Positively charged basic site | 0.95 | $3.2q_a^+ + 0.6z_{a,1} - 1.0z_{a,0}$ |
| 5 | Negatively charged acidic site | 0.95 | $3.4q_a^- + 0.6z_{a,1} - 1.0z_{a,0}$ |
| 6 | Structural backbone / covalent (`P/G/C`) | 0.30 | $3.5I_{\text{PGC}}(a)$ |
| 7 | Unconstrained solvent-accessible drift | 2.20 | 0.3 |

For any target stationary distribution $\pi_{\text{tar}}$, niche $m$ carries total mass $W_m = \sum_a \pi_{\text{tar}}(a)\psi_{m,a}$ and induced equilibrium $\pi_m(a) = \pi_{\text{tar}}(a)\psi_{m,a}/W_m$. Within niche $m$, the continuous-time generator $Q^{(m)}$ sets off-diagonal rate $Q_{ab}^{(m)} \propto A_{ab}\,\phi_m(a, b)\,\pi_m(b)$, where $\phi_6(a, b) = 0.05$ penalizes swaps entering or leaving Pro, Gly, or Cys inside niche 6 and $\phi_m(a, b) = 1$ otherwise. Each generator $Q^{(m)}$ is rescaled so its equilibrium flux equals relative rate $r_m$, while gradual microenvironment remodeling across deep time is modeled by structural niche turnover at rate $\gamma_{\text{turn}} = 0.30$. Calibrating internal time $\tau = t_{\text{aa}} / \left[\sum_m W_m r_m + \gamma_{\text{turn}}(1 - \sum_a \pi_{\text{tar}}(a)^2)\right]$ normalizes initial substitution flux to unity. Matrix exponentials $\exp(\tau Q^{(m)})$ are evaluated to machine precision via scaling-and-squaring ($\|\tau Q^{(m)}/2^s\|_\infty \leq 0.25$) with a 12-term Taylor series:

$$P_{\text{AA}}(b \mid a; t_{\text{aa}}, \pi_{\text{tar}}) = \underbrace{e^{-\gamma_{\text{turn}}\tau} \sum_{m=0}^{7} \psi_{m,a} \left[\exp(\tau Q^{(m)})\right]_{ab}}_{\text{within-niche genetic-code diffusion}} + \underbrace{\left(1 - e^{-\gamma_{\text{turn}}\tau}\right)\pi_{\text{tar}}(b)}_{\text{structural microenvironment turnover}}. \tag{S12}$$

As $t_{\text{aa}} \to 0$, the protein kernel $P_{\text{AA}}$ approaches the identity matrix; as $t_{\text{aa}} \to \infty$, every row converges identically to $\pi_{\text{tar}}$.

##### S2.3 Nucleotide, Telescoping Codon, and Cohort Column-Urn Models

For DNA cohorts, `build_purine_pyrimidine_nt_matrix` builds a unit-flux HKY85 rate matrix $Q_{\text{HKY}}$ with transition/transversion ratio $\kappa = 2.0$ and averages its exact matrix exponential equally across four dyadic rate octaves $r_c \in \{4/15, 8/15, 16/15, 32/15\}$ (mean rate 1.0):

$$P_{\text{NT}}(b \mid a; t_{\text{nt}}, \pi_{\text{tar}}) = \frac{1}{4} \sum_{c=1}^{4} \left[\exp(t_{\text{nt}} r_c Q_{\text{HKY}})\right]_{ab}. \tag{S13}$$

For coding sequences, `SQUINT` decouples synonymous saturation from amino-acid conservation through a telescoping $N_{\text{sense}} \times N_{\text{sense}}$ codon kernel governed by amino-acid divergence $t_{\text{aa}}$ and synonymous divergence $t_{\text{syn}}$. Let $\pi_{\text{aa}}(a) = \sum_{c \in \mathcal{C}_a} \pi_{\text{cod}}(c)$ and $\pi_{\text{syn}}(c \mid a) = \pi_{\text{cod}}(c)/\pi_{\text{aa}}(a)$. The codon transition from $c_1$ (encoding $a_1$) to $c_2$ (encoding $a_2$) factorizes cleanly:

$$P_{\text{cod}}(c_2 \mid c_1; t_{\text{aa}}, t_{\text{syn}}) = \underbrace{P_{\text{AA}}(a_2 \mid a_1; t_{\text{aa}}, \pi_{\text{aa}})}_{\text{mechanistic amino-acid transition}} \times \underbrace{P_{\text{syn}}(c_2 \mid c_1, a_2; t_{\text{syn}})}_{\text{exact conditional codon choice}}. \tag{S14}$$

When $a_1 = a_2$, the synonymous factor $P_{\text{syn}}(c_2 \mid c_1, a_1; t_{\text{syn}})$ comes from exponentiating a unit-normalized within-amino-acid generator $Q_{\text{syn}}^{(a_1)}$ at time $t_{\text{syn}}$, with exchangeability $\kappa = 2.0$ for single transitions, 1.0 for single transversions, 0.08 for two-nucleotide bridges (split Ser, Arg, and Leu boxes), and 0.01 for three-nucleotide jumps. When $a_1 \neq a_2$, finite-time nucleotide proximity tilts target codon selection via $\tilde{w}(c_2) = \pi_{\text{syn}}(c_2 \mid a_2)\left[1 + e^{-t_{\text{syn}}}(s(c_1, c_2) - 1)\right]$, using step favors $s = 4.0$ (single transition), 1.8 (single transversion), 0.4 (two differences), and 0.1 (three differences), renormalized across $\mathcal{C}_{a_2}$. Consequently, $P_{\text{cod}}$ satisfies exact row normalization, approaches the identity as $(t_{\text{aa}}, t_{\text{syn}}) \to (0, 0)$, and cancels $\text{GC}_3$ codon bias to zero nats as $t_{\text{syn}} \to \infty$ while keeping amino-acid homology intact.

Multi-sequence column refinement (Section S4) scores phylogenetically weighted column counts $\mathbf{c}$ using a uniform Dirichlet–Multinomial mixture of biophysical urns via Eq. (S3). Protein and codon columns mix nine urns: one sharp conserved urn ($\boldsymbol{\alpha}^{(0)} = 0.5\pi_0$) plus eight niche urns $\boldsymbol{\alpha}^{(1+m)} = 18.0(0.92\pi_m + 0.08\pi_0)$. DNA columns mix five urns representing conserved ($[0.10]^4$), uniform ($[2.0]^4$), AT-rich ($[4, 1, 1, 4]$), GC-rich ($[1, 4, 4, 1]$), and purine-rich ($[3.5, 1.5, 3.5, 1.5]$) regimes. Pairwise divergence is inferred adaptively by marginalizing over a discrete regime grid: eight log-spaced timescales $t \in \{0.005, 0.02, 0.06, 0.15, 0.32, 0.65, 1.20, 2.00\}$ for DNA and protein, and thirteen $(t_{\text{aa}}, t_{\text{syn}})$ pairs spanning $(0.002, 0.006)$ to $(1.90, 7.50)$ for codons. Together, these first-principles kernels and discrete divergence grids supply calibrated transition probabilities across every evolutionary regime without empirical matrix lookup tables.

#### S3 Sparse Forward–Backward Transducer and Inline Frameshift States

##### Architectural Synopsis

Conditioning alignment scores on a single Viterbi path overstates positional certainty across gaps, loops, and divergent boundaries. This section specifies the exact seven-state copula-tilted Forward–Backward transducer in `src/transducer.rs`, its sparse seed-anchor corridor acceleration with unbanded path normalization, and the three-state inline codon frameshift transducer. Dividing every corridor-restricted forward likelihood by the full unbanded path partition function guarantees strict Kraft sub-probability, while marginalizing across alignment paths and divergence regimes produces calibrated residue posteriors $P_{\text{pos}}$ usable in downstream selection tests.

#### S3.1 Copula-Tilted Emissions and Repeat-Attenuated Normalization

To guarantee that the conditional evolutionary encoder $P_T(Y \mid X)$ never leaks lookahead information or double-counts residue composition, `SQUINT` forms emissions by copula-tilting the causal single-sequence baseline $M_0(\cdot \mid Y_{<j})$ of Eq. (S6). For divergence regime $g$, let $R_g(x, z) = P_{\text{univ}}(z \mid x; g)/\pi_{\text{univ}}(z)$ be the universal copula ratio matrix computed from the alignment-free kernels of Section S2 at default frequencies $\pi_{\text{univ}} = \pi_0$. Because $R_g(x, z) \to 1$ as divergence grows large, copula-tilting collapses cleanly onto $M_0$ at saturation with zero compositional bias. Inside tandem repeats, positional residue identity is partially redundant with the period-1–12 repeat experts already credited inside $M_0$. `SQUINT` therefore quantizes parent bidirectional repeat weight $\rho_i^{(X)}$ and causal target repeat weight $\rho_j^{(Y)}$ onto 65 levels $q \in \{0, \ldots, 64\}$ (setting $q = 0$ when $\rho \leq 0.05$). At lattice cell $(i, j)$, the joint level $q_{ij} = \max(q_i^{(X)}, q_j^{(Y)})$ sets an attenuation exponent $\lambda(q_{ij}) = 1 - 0.78(q_{ij}/64)$ (with $\lambda(0) = 1.0$). Stopping attenuation short of 1.0 preserves an approximately 22% residual homology floor so genuinely conserved structural repeats (such as zinc fingers or leucine-rich repeats) remain alignable while scrambled low-complexity tails drop below the zero-bit threshold. The fine-homology emission probability of target token $y_j$ given parent $x_i$ and prefix $Y_{<j}$ is strictly normalized across all $z \in \Sigma$:

$$P_{\text{hom}}(y_j \mid x_i, Y_{<j}; g) = \frac{M_0(y_j \mid Y_{<j}) \left[ R_g(x_i, y_j) \right]^{\lambda(q_{ij})}}{\underbrace{\sum_{z=0}^{K-1} M_0(z \mid Y_{<j}) \left[ R_g(x_i, z) \right]^{\lambda(q_{ij})}}_{\text{causal site partition } Z_{\text{hom}}(x_i, j, q_{ij})}}. \tag{S15}$$

For coarse unaligned local excursions (states BX and BY), positional colinearity relaxes over a deeper turnover shift: $t_{\text{coarse}} = \min(t + 0.85, 2.50)$ in all modes, with $t_{\text{syn,coarse}} = \min(t_{\text{syn}} + 3.00, 10.0)$ for codons. Averaging the coarse copula over the upstream parent window $W_i = [\max(0, i - \text{span}), i]$ defines $R_{\text{coarse}}(i, z) = |W_i|^{-1} \sum_{u \in W_i} R_{g,\text{coarse}}(x_u, z)$. Using geometric repeat damping $\lambda_c = 1 - 0.85\sqrt{\rho_i^{(X)} \rho_j^{(Y)}}$ whenever $\sqrt{\rho_i^{(X)} \rho_j^{(Y)}} > 0.25$ (and $\lambda_c = 1$ otherwise), the coarse bubble emission law is likewise normalized:

$$P_{\text{coarse}}(y_j \mid X_{W_i}, Y_{<j}; g) = \frac{M_0(y_j \mid Y_{<j}) \left[ R_{\text{coarse}}(i, y_j) \right]^{\lambda_c}}{\sum_{z=0}^{K-1} M_0(z \mid Y_{<j}) \left[ R_{\text{coarse}}(i, z) \right]^{\lambda_c}}. \tag{S16}$$

Unaligned flanks ($\text{PRE}_Y, \text{POST}_Y$) and target insertions (I) emit directly from $M_0(y_j \mid Y_{<j})$ with unit tilt, whereas deletions (D) and parent-bubble steps (BX) emit silently in $Y$.

#### S3.2 Seven-State Transducer Topology and Unbanded Path Normalization

The Forward–Backward automaton runs over seven states: $\mathcal{S}_{\text{FB}} = \{\text{PRE}_Y, \text{M}, \text{D}, \text{I}, \text{BX}, \text{BY}, \text{POST}_Y\}$. Entry selects a parent start index $i \in \{0, \ldots, L_X - 1\}$, placing probability 0.75 on $i = 0$ and $0.25/(L_X - 1)$ on internal starts when $L_X > 1$. Next, the path skips zero (0.75) or a geometric prefix run (0.25, continuation $\eta = 350/351$)

of unaligned target tokens in $\text{PRE}_Y$, then enters match M (0.95) or coarse bubble BX (0.05). Outgoing transitions from match state M scale adaptively with primary divergence $t_{\text{eff}}$:

$$p_{\text{M}\to\text{D}} = p_{\text{M}\to\text{I}} = \tfrac{1}{2}\,\text{clip}\big(0.0008 + 0.038(1 - e^{-t_{\text{eff}}}), 0.0008, 0.045\big), \tag{S17}$$

while coarse bubble entry uses $p_{\text{M}\to\text{BX}} = \text{clip}\big(0.0018 + 0.014(1 - e^{-0.8t_{\text{eff}}}), 0.0018, 0.018\big)$, early exit uses $p_{\text{M}\to\text{end}} = \text{clip}\big(0.25/(L_X + 10), 0.0002, 0.02\big)$, and match continuation takes the complement $p_{\text{M}\to\text{M}} = 1 - p_{\text{M}\to\text{D}} - p_{\text{M}\to\text{I}} - p_{\text{M}\to\text{BX}} - p_{\text{M}\to\text{end}}$. Affine indel states D and I extend with probability 0.65 and return to M with 0.35. Coarse bubble states BX and BY each extend with probability 0.90 and exit with 0.10 along $\text{BX} \to \text{BY} \to \text{M}$. Reaching $i = L_X$ terminates at end-of-sequence with probability 0.75 or enters $\text{POST}_Y$ with 0.25, whereas early exit from $i < L_X$ terminates with 0.25 or enters $\text{POST}_Y$ with 0.75.

Every state that advances $j$ emits a normalized probability distribution over $\Sigma$. Summing the unnormalized Forward likelihood $\alpha_g(Y \mid X)$ across all paths reaching $(L_X, L_Y)$ and dividing by the sequence-independent path partition function $Z_{\text{path}}(L_X, L_Y; g)$ therefore defines an exact conditional distribution over $\Sigma^{L_Y}$:

$$P_T(Y \mid X) = \sum_{g=1}^{G} \frac{1}{G} \underbrace{\frac{\alpha_g(Y \mid X)}{Z_{\text{path}}(L_X, L_Y; g)}}_{\text{exact normalized } P_T(Y|X, L_Y, g)}. \tag{S18}$$

The unbanded path partition function $Z_{\text{path}}(L_X, L_Y; g)$ sets all emissions to 1.0 over the full $(L_X, L_Y)$ grid. For $L_X, L_Y > 64$, `SQUINT` evaluates $Z_{\text{path}}$ via exponent-blocked linear-space dynamic programming with $2^{-96}$ relative pruning and an exact $O(L_Y)$ one-pole geometric convolution for the $\text{PRE}_Y$ and $\text{POST}_Y$ tails, cached per $(L_X, t_{\text{eff}}, \mu_0)$ across a 64-shard table.

##### S3.3 Sparse Seed-Anchor Corridor and Calibrated Posteriors

When $\max(L_X, L_Y) > 96$, `SQUINT` restricts Forward–Backward dynamic programming to an adaptive corridor $\mathcal{C}_{XY}$ (`build_anchor_corridor`) without weakening its lossless bound. Exact and reduced-alphabet seeds are merge-joined and chained in $O(L_X + L_Y + M \log M)$ time via monotonic lookback dynamic programming. Residue anchors are padded by half-width $W = 32$ across short gaps ($\leq 220$ residues) or linear interpolation corridors ($W + 96$) across long insertions. Unanchored pairs use the full lattice whenever $L_X L_Y \leq 2.5 \times 10^6$ and a diagonal band of half-width 384 otherwise. For strict lossless validity, the denominator in Eq. (S18) always uses the full unbanded path partition function $Z_{\text{path}}(L_X, L_Y; g)$ instead of a corridor-restricted sum. Restricting the numerator to $\mathcal{C}_{XY}$ therefore yields a strict Kraft sub-probability ($\sum_Y \tilde{P}_T(Y \mid X) \leq 1$) that can never overstate homology gain. Divergence marginalization evaluates a skeleton subset of regimes plus peak neighbors while preserving the exact $-\ln G$ uniform prior penalty. Backward posteriors are then computed across up to three active regimes $\mathcal{A}$ capturing at least 98.5% of posterior weight $w_g$. Symmetrizing both encoding directions and weighting by the sequence homology posterior $P_{\text{hom}}(X, Y)$ yields the calibrated residue-pair posterior:

$$P_{\text{pos}}(i, j) = P_{\text{hom}}(X, Y) \sum_{g \in \mathcal{A}} w_g \cdot \tfrac{1}{2}\Big[P_{\text{M}}^{(X \to Y)}(i, j; g) + P_{\text{M}}^{(Y \to X)}(j, i; g)\Big], \tag{S19}$$

retaining sparse edges with $P_{\text{pos}} \geq 0.01$ (or conditional posterior $\geq 0.015$).

##### S3.4 Inline Codon Frameshift Transducer and Two-Pass Cohort Audit

Draft genomes and uncurated transcripts routinely harbor $\pm 1$ or $\pm 2$ nucleotide indels that break triplet reading frames. Instead of tripling the seven-state Forward–Backward lattice on every intact pair, `SQUINT` pairs it with a dedicated three-state nucleotide-to-codon frameshift transducer (`attempt_frameshift_repair_with_margin`) operating over raw nucleotides $u \in \{0, \ldots, L_{\mathrm{nt}}\}$ against a clean sister reference of $L_X$ codons. Sister proximity is estimated from shared unambiguous nucleotide 9-mers ($f_9$), selecting telescoping codon log-odds $\ln\left[P_{\mathrm{cod}}(c_2 \mid c_1)/\pi_0(c_2)\right]$ at $(t_{\mathrm{aa}}, t_{\mathrm{syn}}) = (0.04, 0.12)$ for $f_9 \geq 0.40$, $(0.10, 0.32)$ for $f_9 \geq 0.15$, and $(0.25, 0.80)$ otherwise. The frameshift dynamic program tracks three reading-frame states $\mathcal{S}_{\mathrm{FS}} = \{\mathrm{S}_{\mathrm{BASE}}, \mathrm{S}_{\mathrm{EXC}+1}, \mathrm{S}_{\mathrm{EXC}-1}\}$, capturing normal phase and open $+1$ or $-1$ nucleotide compensated excursions. From $\mathrm{S}_{\mathrm{BASE}}$, allowed moves include intact 3-nt codon matches and 3-nt indels (penalty $-4.2$ nats, matching a $\sim 1.5\%$ codon indel rate; terminal overhang $-0.25$; internal stop $-11.0$ nats, or $p \approx 1.7 \times 10^{-5}$). Frameshifting moves add single 1-nt or 2-nt nucleotide skips, 2-nt split-codon deletions (marginalizing the missing base over `ACGT` with $-\ln 4 - 0.8$), and 4-nt split-codon insertions (excising the lowest-scoring extraneous base). Each single frameshift event pays an exact description-length cost combining uniform coordinate and shift-type codes with a 6.0-nat rarity prior ($p_{\mathrm{FS}} \approx e^{-6} \approx 2.5 \times 10^{-3}$ per sequence):

$$c_{\mathrm{FS}} = \underbrace{\ln L_{\mathrm{nt}}}_{\text{coordinate}} + \underbrace{\ln 4}_{\text{shift type}} + \underbrace{6.0}_{\text{rarity prior}} \text{ nats.} \tag{S20}$$

Paired compensating excursions ($\mathrm{S}_{\mathrm{BASE}} \to \mathrm{S}_{\mathrm{EXC}\pm 1} \to \mathrm{S}_{\mathrm{BASE}}$, enabled when $f_9 \geq 0.10$) pay opening cost $\ln L_{\mathrm{nt}} + \ln 2 + 4.5$ nats, per-codon excursion cost 0.30 nats, and closing cost 3.0 nats. A repair is accepted only when the frameshift path beats the exact in-frame baseline by at least 2.0 nats (a Bayes factor $\geq e^2 \approx 7.4$) in Pass A (for sequences with $L_{\mathrm{nt}} \bmod 3 \neq 0$ or internal stops), while Pass B audits cohorts of $N \geq 3$ taxa via shared amino-acid 3-mer runs to catch stealth compensated shifts. Every accepted repair edits the target nucleotide string in place prior to `PreparedSeq` construction and logs a `FrameshiftEvent`, so both the single-sequence baseline $L_0(X)$ and downstream Forward–Backward transducer likelihoods evaluate on the *post-repair* codon string. In standalone pairwise evaluation (`evaluate_pair_homology`), $\Delta L_{\mathrm{FS}}$ is charged per repaired pair on $L_{\mathrm{joint}}$ in Eq. (S9); in multi-sequence cohort assembly (`provenance_cohort_nats` in `src/multiseq.rs`), the summed `FrameshiftEvent` description lengths are charged *once per repaired sequence* across the cohort (alongside tree and gap provenance) rather than per pairwise edge.

#### S4 Tree-Indexed Multi-Scale Assembly and Portable Archive Schema

##### Architectural Synopsis

Collapsing a multi-species cohort into a flat rectangular FASTA file erases the boundary between universal cores, clade-restricted genes, and unalignable loops. This section details how `src/multiseq.rs` partitions sparse pairwise homology graphs into connected evolutionary components, assembles tree-indexed profiles under a Bayes-optimal $P_{\mathrm{eff}} > 0.50$ merge threshold, and classifies columns and doubly anchored bubbles into four homology regimes (universal cores, clade-restricted blocks, compositional bubbles, and clade-locked biophysical switches). We conclude with the lossless SQLite relational schema (`.hdb`) in `src/storage.rs` that supports millisecond locus and clade extraction without re-alignment.

#### S4.1 Homology Components, BioNJ Guide Tree, and Profile Assembly

Given an unaligned cohort of $N$ sequences, `SQUINT` runs the two-pass codon frameshift audit when in codon mode and constructs a sparse candidate pair graph (all $\binom{N}{2}$ pairs for small cohorts; $k$-mer and reduced-alphabet neighbor graphs plus spanning bridges for large families). Pairs with $\Delta L(X, Y) > 0$ form edges whose connected components separate unrelated families cleanly with zero forced merges. Inside each component of $m$ sequences, posterior-weighted divergence estimates $\hat{t}_{ab}$ and shortest-path triangle relaxation produce evolutionary distances $d_{ab}$ and variances $v_{ab}$, which build a variance-weighted `BioNJ` tree (*5*) oriented by midpoint farthest-leaf rooting. Pairwise fine-homology posteriors $P_{\text{pos}}(i, j)$ from Eq. (S19) then assemble bottom-up along the `BioNJ` tree via a five-state subprofile dynamic program (`align_subprofiles_5state`) weighted by taxon redundancy factors $\nu_a$ and distance decay $w_{ab} = \nu_a \nu_b \, \text{rel}_{ab} \, e^{-0.35 \max(d_{ab}, 0)}$ (retaining all active pairs for $m \leq 256$ and the union of top-12 neighbors per taxon for $m > 256$). Here $\text{rel}_{ab} \in [0, 1]$ denotes consensus edge reliability from one- and two-hop consistency pooling (`src/multiseq.rs`): letting $\text{cov}_{ab}^{\text{cons}} = \text{clip}\big(\sum_{p_{ab}^{\text{cons}}(i,j) \geq 0.02} p_{ab}^{\text{cons}}(i, j)/\max(\min(L_a, L_b), 1), 0, 1\big)$ and $w_{\text{tot}}$ be the summed direct-plus-relay pooling weight, direct pairs take $\text{rel}_{ab} = \text{clip}\big(\sqrt{\text{cov}_{ab}^{\text{cons}}}, 0.15, 1.0\big)$, Round-1 relay-only pairs scale by $\text{clip}\big(w_{\text{tot}}/(w_{\text{tot}} + 1.2), 0.05, 0.75\big)$, Round-2 sparse relays ($30 < m \leq 512$) cap at 0.55, and unsupported pairs take $\text{rel}_{ab} = 0$.

To prevent early guide-tree errors from persisting without incurring the $O(L^N)$ cost of exact $N$-way transducer marginalization, topology-free iterative bipartition refinement tests tree splits, Fiedler spectral cuts, and affinity cuts against a tractable cohort assembly surrogate objective (`score_alignment_cohort_mdl`). Whereas pairwise $\Delta L$ (Sections S1–S3) is an exact Kraft-tight coding bound, $\mathcal{J}_{\text{cohort}}$ combines those calibrated pairwise posteriors with heuristic gap-regularity and distance-decay weights for fast multi-sequence profile assembly. For each column $c$ of occupancy $\text{occ}_c \geq 2$, effective taxon mass $N_{\text{tot}}(c) = \sum_{t \in c} \nu_t$, and active pair weight $W_c = \sum_{(a,b) \in c} w_{ab}$, let $\bar{s}_c = W_c^{-1} \sum_{(a,b) \in c} w_{ab} P_{\text{pos}}(i_a, i_b)$ be the weighted mean pairwise posterior and $\bar{b}_c$ the mean coarse-bubble posterior. When $\text{occ}_c \geq 3$, $\bar{s}_c \geq 0.15$, and $\bar{b}_c < 0.40$, connected column components supported by $P_{\text{pos}} \geq 0.10$ earn a biophysical niche-mixture gain $\Delta_{\text{dir},c} = \max\big(0, \ln P_{\text{niche}}(\mathbf{c}) - \sum_t \ln P_{\text{niche}}(x_t)\big)$ from the nine protein or five DNA urns of Section S2. Defining taxon maturity $\eta_c = \max(0, N_{\text{tot}}(c) - 2)/(\max(0, N_{\text{tot}}(c) - 2) + 2)$, bubble gate $g_{\text{bub}}(c) = \text{clip}\big((0.40 - \bar{b}_c)/0.40, 0, 1\big)$, per-pair surplus $\delta_{\text{dir},c} = \Delta_{\text{dir},c}/(\text{occ}_c - 1)$, clamped mean posterior $\tilde{s}_c = \text{clip}(\bar{s}_c, 10^{-4}, 1 - 10^{-4})$, and $\sigma(z) = (1 + e^{-z})^{-1}$ gives the exact reinforced posterior:

$$P_{\text{eff}}(c) = \begin{cases} \sigma\Big(\ln \frac{\tilde{s}_c}{1 - \tilde{s}_c} + 0.65 \, \eta_c \, g_{\text{bub}}(c) \, \delta_{\text{dir},c}\Big), & \text{occ}_c \geq 3, \; \bar{s}_c \geq 0.15, \; \bar{b}_c < 0.40, \; \Delta_{\text{dir},c} > 0, \\ \bar{s}_c, & \text{otherwise,} \end{cases} \tag{S21}$$

which enters the multi-sequence cohort objective:

$$\mathcal{J}_{\text{cohort}} = \sum_{c:\, \text{occ}_c \geq 2} \underbrace{W_c \big(P_{\text{eff}}(c) - \tau_{\text{fine}}\big)}_{\text{Bayes surplus over } \tau_{\text{fine}} = 0.50} - \sum_{(a,b)} w_{ab} \big(0.10 \, n_{\text{indel}}(a, b) + 0.90 \, n_{\text{jump}}(a, b)\big). \tag{S22}$$

Here $\tau_{\text{fine}} = 0.50$ marks the exact Bayes decision boundary ($P_{\text{fine}} > 1 - P_{\text{fine}}$), $n_{\text{indel}}$ counts single-sided gaps between consecutive shared columns, and $n_{\text{jump}}$ penalizes simultaneous double-sided colinearity jumps. After refinement, core columns re-estimate the final `BioNJ` tree, and high-identity followers in massive cohorts ($N > 10^3$) graft onto the colinear skeleton in near-linear time.

#### S4.2 Emergence of the Four Homology Regimes and Anchored Bubbles

Projecting refined columns onto the final rooted tree (`project_alignment_onto_tree_with_extras`) assigns every column $c$ its least common ancestor node $u_{\text{LCA}}(c)$ via an $O(1)$ Euler-tour index. Single-taxon columns ($\text{occ}_c = 1$) are tagged `LineagePrivate`. Multi-taxon columns ($\text{occ}_c \geq 2$) become universal cores (`GlobalFine`) whenever $u_{\text{LCA}}(c) = u_{\text{root}}$ or when deep high-occupancy cores satisfy $m \geq 4$, $3\,\text{occ}_c > 2m$, and mean bubble posterior $\bar{b}_c < 0.35$. Directly auditing this $3\,\text{occ}_c > 2m$ exception shows that ‘promoted’ columns ($u_{\text{LCA}}(c) \neq u_{\text{root}}$ tagged `GlobalFine`) represent 6.38% of `GlobalFine` columns across the 3,000 tetrapod orthologs (131,653/2,064,192 columns in 2,163 genes, including 53,946 Mammalia-only columns across 1,507 genes and zero placental-only columns) and 24.91% of `GlobalFine` human residues across all 19,846 GRCh38-verified TOGA2 mammalian cohorts (2,595,240/10,419,962 residues, or 23.45% of the 11,066,464-aa proteome; 98.08% have $u_{\text{LCA}}$ = Boreoeutheria because Atlantogenata comprises only 36/1,180 TOGA2 assemblies, and exhibit clean gnomAD `MAPS` +0.0572 and 37.99% ClinVar missense pathogenicity [49.02% at $P_{\text{pos}} \geq 0.95$, $\text{occ} \geq 0.80$], confirming that promoted blocks are genuinely ancient conserved scaffolds where basal draft assemblies are missing rather than misclassified young adaptive modules). Inside the 804 Experiment 2 selection cohorts (574 genes), 7.27% of all-site (30,684/422,328) and 4.34% of strict (15,459/356,136) `GlobalFine` codons have $u_{\text{LCA}}(c) \neq u_{\text{root}}$; excluding them (restricting `GlobalFine` strictly to $u_{\text{LCA}} = u_{\text{root}}$) lowers $\omega_{\text{core}}$ from 0.115 to 0.105 (strict $0.083 \rightarrow 0.079$) and widens $\omega_{\text{clade}}/\omega_{\text{core}}$ from $3.13\times$ to $3.42\times$ ($p = 8.9 \times 10^{-130}$; strict $3.51\times \rightarrow 3.69\times$, $p = 1.2 \times 10^{-91}$), confirming that including $> 2/3$-occupancy clade-wide conserved exons in universal cores is conservative. All remaining multi-taxon columns confined to a proper descendant subtree ($u_{\text{LCA}}(c) \neq u_{\text{root}}$) become clade-restricted blocks (`CladeLocalFine`). At every internal split node $u$ with left clade $L_u$ (size $n_L$) and right clade $R_u$ (size $n_R$), `SQUINT` scans columns left to right for clade-exclusive spans bracketed on both flanks by shared anchors ($l_{\text{cnt}} > 0$ and $r_{\text{cnt}} > 0$). Whenever at least $c_{\text{min}}$ majority-occupied columns ($\geq 50\%$ clade presence, with $c_{\text{min}} = 3$ for protein or codon and 9 for DNA) and at least $c_{\text{min}}$ valid symbols accumulate on both sides between two anchors, `SQUINT` emits a doubly anchored bubble record. Each native bubble logs exact taxon spans, hydropathy and charge shifts, and the dominant label among six physicochemical classes: hydrophobic (A, V, I, L, M), aromatic (F, Y, W), polar (S, T, N, Q), basic (K, R, H), acidic (D, E), and special (G, P, C). It also records the uniform-Dirichlet ($\boldsymbol{\alpha} = \mathbf{1}_6$ for protein or codon; $\mathbf{1}_4$ for DNA) shared-versus-split compositional contrast:

$$\Delta L_{\text{macro}} = \ln P_{\text{DM}}(\mathbf{c}_L + \mathbf{c}_R \mid \mathbf{1}) - \ln P_{\text{DM}}(\mathbf{c}_L \mid \mathbf{1}) - \ln P_{\text{DM}}(\mathbf{c}_R \mid \mathbf{1}). \tag{S23}$$

Positive shared compression (calibrated against phylogenetic effective sample sizes and non-orthologous controls in Section S5) characterizes compositional bubbles conserving local spacing grammar or bulk amino-acid composition. Negative shared compression, where two clade-specific models beat one shared model after complexity penalties, isolates clade-locked biophysical switches (Table S10).

#### S4.3 Portable Relational Archive Schema

Rather than stripping clade ownership, posteriors, and unaligned bubble coordinates, `src/storage.rs` serializes every multi-scale cohort into a self-contained SQLite 3 archive (`.hdb`) alongside a plain-text hierarchical NEXUS representation (`.hnex`). Contiguous columns sharing identical scale and owning node collapse into run-length-encoded collinear blocks with B-tree indices across eight tables. Every sequence, phylogeny edge, positional block, doubly anchored bubble, and inline frameshift repair remains queryable in milliseconds without re-alignment:

| SQLite table | Primary key and core columns | Stored content and index role |
| --- | --- | --- |
| `meta` | `key (PK), val` | Format version, mode, genetic code, cohort MDL totals |
| `sequences` | `seq_id (PK), name, comp_id, local_seq_idx, orig_offset, seq_len, raw_seq` | Unedited FASTA (DNA/AA) or frameshift-repaired sense-codon stream (codon; mapped to input CDS via `frameshifts`) |
| `components` | `comp_id (PK), root_node_id, num_columns, num_global_fine_cols, num_clade_local_cols, num_lineage_private_cols, mean_core_posterior, seq_ids_csv, newick_tree` | Per-component Newick tree and column-scale ledger |
| `tree_nodes` | `(comp_id, node_id) PK, is_leaf, label, left_node_id, right_node_id, len_left, len_right, local_seq_idx` | Full binary phylogeny linking owning nodes to leaves |
| `blocks` | `(comp_id, block_id) PK, col_start, col_len, scale, owner_node_id, fine_posteriors_csv, bubble_posteriors_csv` | Run-length collinear blocks; indexed on `(comp_id, col_start)` |
| `block_segments` | `(comp_id, block_id, local_seq_idx) PK, seq_id, start_pos, end_pos` | Exact residue spans; spatial index on `(seq_id, start_pos, end_pos)` |
| `horizon_bubbles` | `(comp_id, bubble_idx) PK, tree_merge_step, split_node_id, left/right_node_id, clade_size, col_span, intervals_str, dominant_biophys_class, macro_biophys_gain_nats, delta_hydropathy, delta_charge` | Doubly anchored bubbles with exact taxon intervals and biophysical shift summaries |
| `frameshifts` | `(comp_id, fs_idx) PK, seq_id, approx_codon_pos, nt_pos, phase_shift, mdl_gain_nats` | Inline codon frameshift repairs and exact MDL bit gains |

##### S4.4 Scalability Benchmarks and Whole-Genome Stress Tests

Exact analytical summation over alignment paths and sparse dynamic programming bring lossless compression scoring to heuristic-aligner runtime across both cluster and browser deployments. Across our empirical benchmark suites, typical vertebrate gene cohorts complete in 2 to 4 seconds (10- to 28-fold faster than frameshift-aware `MACSE` (*6*)), 100 complete primate lentivirus genomes align in 2.5 minutes, and families of up to 27,610 proteins finish in minutes across 128 cores. Across more than 1,100 synthetic, chimeric, and structural cohorts, zero-bit abstention eliminates false merges between unrelated decoy sequences and retains 85.5% pooled (82.8% cohort-mean) core precision below 15% sequence identity, where standard forced aligners fall below 55%. Across all 607 structural benchmarks and 30 HomFam families, this core precision trades lower recall ($Q = 65.1\%$ versus 92.3% overall; 36.8% versus 86.0% on HomFam) to prevent over-alignment, while ultra-large runs reach 45–47

GiB peak RSS and hit 2,400-second caps on 32k/65k 16S cohorts (Tables S6 and S7). On complete primate lentivirus genomes spanning HIV-1 and HIV-2, annotation-free nucleotide alignment resolves terminal repeats, preserves 99.9% coding-frame phase concordance, and separates the lineage-restricted accessory genes *vpu* and *vpx* into non-overlapping clade-local blocks with zero cross-clade collisions (Fig. S1).

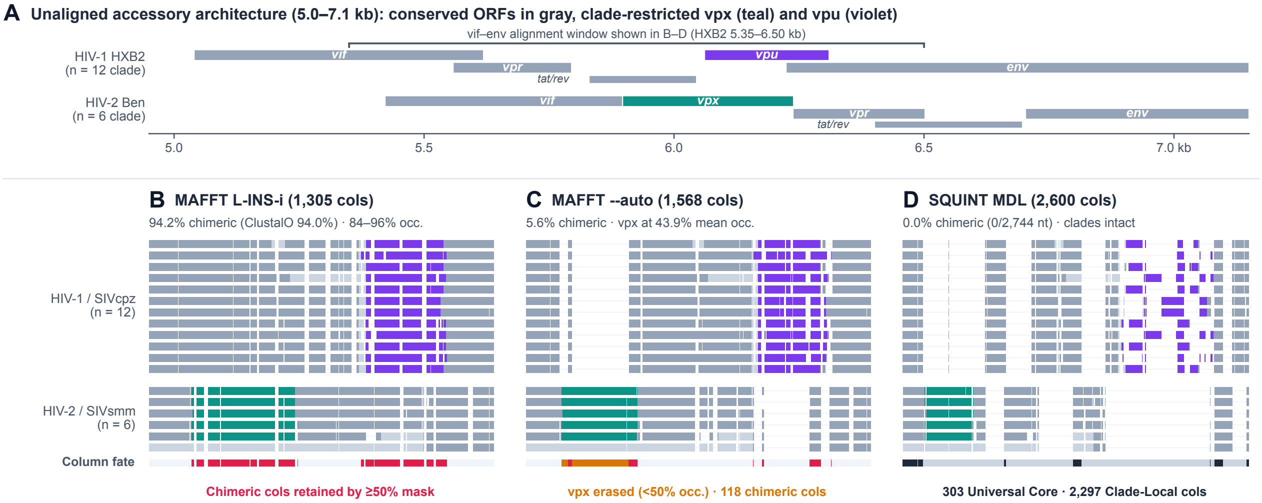


**Figure S1**: Whole-genome stress test showing how forced rectangular alignment and column-wise filtering fail on lineage-restricted accessory genes across 18 complete primate lentivirus genomes. (A) Unaligned central accessory architecture (5.0 to 7.1 kb) comparing HIV-1 and chimpanzee viruses ($n = 12$, encoding *vpu* in violet) with HIV-2 and sooty mangabey or macaque viruses ($n = 6$, encoding *vpx* in teal) between shared conserved genes in gray (one HIV-2 genome lacks upstream GenBank annotations and appears in pale gray). (B to D) Nucleotide alignments across the *vif*-to-*env* window (HXB2 positions 5,350 to 6,500) sharing a common taxon ordering, paired with a bottom status bar indicating column fate. (B) Iterative consistency alignment (`MAFFT L-INS-i`, 1,305 columns; 94.2% genome-wide *vpx*/*vpu* chimeric pairing, `Clustal Omega` (*7*) 94.0%) packs 95.3% of *vpx* columns onto HIV-1 genes at 96.4% mean occupancy and 88.6% of *vpu* columns onto HIV-2 genes at 84.0% mean occupancy, so standard occupancy filters retain chimeric columns (crimson bar). (C) Progressive alignment (`MAFFT` –auto, 1,568 columns; 5.6% chimeric pairing) staggers *vpx* to 43.9% mean occupancy, causing a 50% gap mask to erase an intact clade-specific gene (amber bar) while retaining 118 chimeric boundary columns (crimson ticks). (D) Minimum Description Length compression in `SQUINT` (2,600 multi-sequence columns shown; 652 single-sequence insertion columns omitted for visual clarity) anchors shared flanking genes in universal core columns (303 columns, dark slate bar) while isolating *vpx* (341 columns) and *vpu* (618 columns) into non-overlapping clade-local blocks with zero cross-clade collisions.

### S5 Statistical Protocols and Negative-Control Audits

#### Architectural Synopsis

Inference beyond positional alignment and inside clade-restricted domains faces four recurrent confounds: phylogenetic pseudoreplication, low-complexity alignment error, genomic $GC_3$ isochore drift, and finite-state regression to equilibrium. This section specifies the exact statistical tests, calibration nulls, and adversarial controls executed in Experiments 1, 2, and 3A. Every covariate, threshold, and rate-matrix normalization matches the compiled analysis scripts on disk verbatim, and all numerical summaries appear in Tables S2–S5.

#### S5.1 Experiment 1: Domain-Agnostic Anchored-Bubble MDL and Matched Nulls

Experiment 1 evaluates anchored bubbles without structural or motif priors across 80 deep vertebrate protein families (Track 1A, $\sim 450$ Myr, comprising 35 disorder hubs, 25 condensate scaffolds, and 20 folded controls), 98 primate lentivirus *env* sequences (Track 1B), and 14 viral proteomes spanning lentiviruses, betacoronaviruses, and filoviruses. To prevent densely sampled clades from inflating MDL counts, leaves inside each child clade $C \in \{L_u, R_u\}$ receive Gerstein–Sonnhammer–Chothia (GSC) weights computed directly from `tree_nodes` branch lengths. Those GSC weights rescale to the exact phylogenetic effective taxon count:

$$N_{\text{eff}}(C \mid u) = \text{clip}\left( \frac{B_{\text{tot}}(C \mid u)}{\bar{d}(C \mid u)},\, 1,\, |C| \right), \tag{S24}$$

where $B_{\text{tot}}(C \mid u)$ sums all subtree branch lengths below $u$ (including stem length) and $\bar{d}(C \mid u)$ is the mean depth from $u$ to extant leaves. Phylogenetically weighted count vectors $\mathbf{c}_L, \mathbf{c}_R$ are scored under the exact Krichevsky–Trofimov (KT) universal code ($\alpha = 0.5$ in Eq. (S3)) across both the 20-amino-acid alphabet (`AA20`) and six physicochemical classes (`PHYS6`), giving shared-versus-split gain $\Delta L_{\text{KT}} = L_{\text{KT}}(\mathbf{c}_L) + L_{\text{KT}}(\mathbf{c}_R) - L_{\text{KT}}(\mathbf{c}_L + \mathbf{c}_R)$. Local sequence grammar uses conditional KT code lengths summed over transition rows for lag-1 bigrams ($x_i \to x_{i+1}$) and lag-2 gapped bigrams ($x_i \to x_{i+2}$), benchmarked against within-sequence residue shuffles that hold exact amino-acid composition fixed.

Two matched non-orthologous nulls calibrate compositional conservation across deduplicated human loci (Track 1A, $n = 233$) and HXB2 loci (Track 1B, $n = 17$). Under Null 2, each left clade $L_u$ pairs against length-matched non-orthologous right-clade bubbles drawn from other proteins or loci and rescaled to identical effective residue count $N_R$, defining orthologous compression surplus $\Delta L_{\text{surplus}} = \Delta L_{\text{KT}}(\text{orthologous}) - \overline{\Delta L}_{\text{KT}}(\text{non-orthologous})$. A within-sequence residue shuffle preserves exact counts while testing lag-1/lag-2 grammar ($p_{\text{shuf}} \leq 0.05$ vs. bulk compositional conservation), and a clade-split permutation test confirms significant clade-locked biophysical switches ($\Delta L_{\text{KT}} < 0$ paired with 500 clade-label permutations when $|L_u|, |R_u| \geq 2$, comparing observed pooled `PHYS6`/`AA20` Jensen–Shannon divergence against permuted splits at $p = (1 + n_{\text{ge}})/501 \leq 0.01$, or $\Delta L_{\text{KT}} \leq -3.0$ nats on singleton sister splits). Under the strict disorder-matched Null 2-IDR ($n = 208$ loci with `AlphaFold` mean pLDDT $< 50$ (*8*)), non-orthologous donors are restricted exclusively to disordered bubbles (pLDDT $< 50$), eliminating order-versus-disorder composition bias. Post-hoc attribution cross-checks blind spacing-grammar, bulk-composition, neutral, and biophysical-switch calls against MobiDB (*9*), condensate databases, `AlphaMissense` scores (*10*), and HXB2 gp160 variable-loop boundaries (V1–V5).

#### S5.2 Leverage-Guarded PIC, Third-Codon GC Conditioning, and Clade Controls

The 3,000-ortholog RefSeq tetrapod atlas was built from 95 curated, phylogenetically balanced tetrapod targets queried in NCBI RefSeq `assembly_summary.txt`, picking the highest-quality latest assembly per taxid (ranked reference $>$ representative $>$ chromosome $>$ scaffold). Ninety-one RefSeq genomes resolved: 67 mammals spanning monotremes, marsupials, Afrotheria, Xenarthra, cetaceans, pinnipeds, bats, carnivores, ungulates, primates (including human), rodents, and lagomorphs, alongside 15 birds, 7 reptiles, and 2 amphibians. Strict 1:1 orthologs were parsed from NCBI `gene_orthologs.gz` anchored on *Homo sapiens* (taxid 9606), requiring exact 1-to-1 cardinality per species and completeness $\geq 80\%$ overall ($\geq 72/91$), $\geq 80\%$ of mammals, $\geq \max(8, 65\%)$ of birds, and $\geq \max(5, 55\%)$ of reptiles and amphibians. Passing strict 1:1 ortholog groups were ranked by descending taxon completeness (breaking ties by ascending NCBI human GeneID) without functional, disorder, or evolutionary-rate pre-filtering, retaining the top 3,000 cohorts. For each species and gene, the longest full-length RefSeq protein isoform ($\geq 30$ residues, breaking length ties in favor of curated `NP_` over predicted `XP_` accessions) was extracted alongside its exact matched CDS from `cds_from_genomic.fna.gz` with zero reference-projected clipping.

Across the 14 viral proteomes and this 3,000-ortholog tetrapod atlas, doubly anchored bubbles are extracted between consecutive solid universal-core anchors ($\geq 75\%$ taxon occupancy and $\geq 3$ columns). Retaining intervals present in $\geq 60\%$ of taxa at median length $\geq 6$ residues yields 6,997 tetrapod loci across 1,878 genes (1,252 multi-bubble genes; 1,236 contributing contrast pairs). Seven intensive or polymer traits are computed per tip: log residue length $\ln L$, net charge per residue, fraction of charged residues, mean Kyte–Doolittle hydropathy, aromatic fraction, polar fraction, and special glycine-proline-cysteine fraction. Shuffle-corrected periodicity $z$-scores across lags 1 to 6 test same-residue and dyad spacing against within-sequence shuffles. Intra-protein and inter-gene co-evolution across bubble pairs uses Felsenstein phylogenetically independent contrasts (PIC) (*11*) computed on each `SQUINT` tree with minimum branch length $10^{-4}$. To stop single deep clade jumps from manufacturing extreme correlations, every contrast pair $(\mathbf{u}, \mathbf{v})$ must pass a strict leverage guard: at least 15 nonzero contrasts in both traits ($\mathrm{nz}_u \geq 15, \mathrm{nz}_v \geq 15$ across tetrapods; $\geq 10$ across viral families) and maximum single-contrast leverage $\max_k u_k^2 / \sum_m u_m^2 \leq 0.45$ ($\leq 0.50$ viral; symmetrically for $\mathbf{v}$). Origin-through Pearson correlation $r_{\mathrm{PIC}} = (\mathbf{u}^\top \mathbf{v})/(\|\mathbf{u}\|_2 \|\mathbf{v}\|_2)$ is paired with Spearman rank correlation $\rho_{\mathrm{PIC}}$, leave-one-contrast-out jackknife minimum $|r|_{\mathrm{jk}}$, and Benjamini–Hochberg FDR $q$-values. Because frequent recombination in betacoronaviruses produces widespread topological discordance across structural genes (normalized Robinson–Foulds distance $\mathrm{nRF} = 0.474$–$0.614$ across the full `S`, conserved `S2`-core, `N`, and `M` trees on 60 shared genomes), we re-evaluated all reported inter-gene pairs across all four gene trees while additionally conditioning on complete-genome GC fraction, gene-specific third-codon $\mathrm{GC}_3$, and betacoronavirus subgenus indicators (Table S2 Panel B). Inter-gene electrostatic coupling strengthens or persists cleanly across `S`/`S2`/`N` topologies and GC/$\mathrm{GC}_3$ conditioning for `S S2'` $\times$ `M C-tail` ($r_{\mathrm{PIC}} = +0.457$ to $+0.483$; $r_{\mathrm{GC3}} = +0.457$ to $+0.484$; subgenus+$\mathrm{GC}_3$ $+0.553$ to $+0.634$, $q \leq 0.0064$; leverage-filtered on `M_tree`) and `N SR-linker` $\times$ `M C-tail` ($+0.441$ to $+0.556$; $r_{\mathrm{GC3}} = +0.444$ to $+0.561$; `N_tree` $p = 0.0022$, $q = 0.064$; `M_tree` has $\mathrm{nz}_v = 9 < 10$, unfiltered $r = +0.399$, $p = 0.0066$). Conversely, `S CH/CD` $\times$ `N NTD` holds on `S`, `N`, and `M` ($r = +0.459$ to $+0.642$, $q \leq 0.018$) while weakening on `S2` ($+0.299$, $q = 0.214$), and `S SD1/SD2` $\times$ `N CTD` (`N-X-S/T` motif density) remains positive across all four trees ($r = +0.452$ on `S`, $+0.360$ on `S2`, unfiltered $+0.315$ [$p = 0.012$] on `N`, and $+0.256$ [$p = 0.049$] on `M`), whereas `N CTD` $\times$ `M C-tail` and `S SD1/SD2` $\times$ `M C-tail` are topology-sensitive and attenuate on `M_tree`.

To isolate biophysical co-evolution from lineage-specific genomic isochore drift (*12*), gene-level third-codon-position GC ($\mathrm{GC}_3$) is tallied from the matched coding sequences (`.cds.fa`) across all 3,000 tetrapod genes to form tri-variate contrasts $(\mathbf{u}, \mathbf{v}, \mathbf{w}_{\mathrm{GC3}})$. Origin-through residualization $\tilde{\mathbf{u}} = \mathbf{u} - (\mathbf{u}^\top \mathbf{w}_{\mathrm{GC3}} / \|\mathbf{w}_{\mathrm{GC3}}\|_2^2)\mathbf{w}_{\mathrm{GC3}}$

(and identically for $\tilde{\mathbf{v}}$) defines the exact $GC_3$-controlled partial-PIC statistic:

$$r_{\mathrm{GC3}} = \frac{\tilde{\mathbf{u}}^\top \tilde{\mathbf{v}}}{\|\tilde{\mathbf{u}}\|_2 \, \|\tilde{\mathbf{v}}\|_2}, \qquad t_{\mathrm{GC3}} = r_{\mathrm{GC3}} \sqrt{\frac{m-2}{1 - r_{\mathrm{GC3}}^2}}, \tag{S25}$$

tested across all 112,726 intra-protein pairs (1,236 genes) against a two-sided $t$-distribution ($m - 2$ df) and benchmarked against both 3,000 matched cross-protein nulls and 1,000 (plus 10,000) gene-clustered bootstrap replicates to control strictly for within-gene pair correlation (Table S2 Panel C). For net charge (`ncpr`: 16,443 pairs across 1,009 multi-bubble genes), both pair-weighted gene-clustered bootstrapping ($\bar{r}_{\mathrm{GC3}} = -0.00474$, 95% CI $[-0.00680, -0.00280]$, cluster-Wald $p_{\mathrm{cl}} = 3.80 \times 10^{-6}$, $0/1{,}000$ nonnegative bootstrap draws; 10,000-rep $p_{\mathrm{cl}} = 2.52 \times 10^{-6}$) and unweighted gene-level means ($\bar{r}_{\mathrm{gene}} = -0.00642$, 582 negative vs. 427 positive genes, gene Wilcoxon $p_{\mathrm{gene}} = 3.63 \times 10^{-5}$, cluster-Wald $p = 0.0165$) confirm negative charge homeostasis as a gene-wide phenomenon. Verified pairwise $GC_3$-controlled hits require $q_{\mathrm{GC3}} \leq 0.01$, Spearman $p_\rho \leq 0.005$, jackknife $|r|_{\mathrm{jk}} \geq 0.30$, and $|r_{\mathrm{GC3}}| \geq 0.40$ (yielding 52 hits, 15 compensatory negative). Two explicit negative-control audits further guard against tip pseudoreplication. For marine mammal convergence, sister-clade contrasts pair cetaceans against terrestrial ungulates, pinnipeds against terrestrial carnivores, and manatee against terrestrial afrotherians; exact one-sided binomial sign tests evaluate whether two-way ($n = 1,222$) and three-way ($n = 550$) sign concordance exceeds 50%. For endothermy convergence, four-clade trait shifts matching mammals and birds against reptiles and amphibians (Mann–Whitney $p \leq 0.02$) are benchmarked against a phylogenetically matched pseudo-control (mammals + reptiles versus birds + amphibians) and re-tested after linear $GC_3$ residualization. Double-locked clade biophysical switches (Mammal versus Sauropsid; Placental versus Marsupial/Monotreme) are ranked by lock ratio $\mathrm{JS}_{\mathrm{between}}/\overline{\mathrm{JS}}_{\mathrm{within}}$.

To discover under-reported non-positional grammars across 5,901 doubly anchored tetrapod bubbles (1,757 genes meeting paired mammal–sauropsid taxon coverage, distinct from the 5,904 4D-calibrated bubbles across 1,749 genes in Section S5.4; median length $\geq 8$ residues for scaling/chirality, $\geq 12$ for dipoles, $\geq 16$ for collars, and $\geq 20$ for medium-range lags), we evaluated six orthogonal statistics (Fig. S8 and Table S2 Panel E): (i) extensive versus intensive scaling via origin-through PIC regression $\beta_{\mathrm{PIC}} = (\mathbf{u}_{\ln(N+0.5)}^\top \mathbf{u}_{\ln L})/\|\mathbf{u}_{\ln L}\|_2^2$ on bubbles with length CV $\geq 0.14$ and max/min $\geq 1.45$, defining stoichiometric-counting loci by $\bar{N} \geq 2.0$, $\beta_{\mathrm{PIC}} \leq 0.28$ (95% upper bound $< 0.65$), and leverage-guarded $r_{\mathrm{PIC}}(N/L, \ln L) \leq -0.42$ ($p \leq 10^{-4}$); (ii) exact finite-population permutation $z$-scores for $N \to C$ dipoles ($u_i = i/(L-1) - 0.5$), outer-25% folded-anchor exit collars ($e_i = 1$ at flanks, 0 inside), and five-bin symmetric distance-from-anchor profiles (0–10% through 40–50%), requiring mammalian $\geq 88\%$ and sauropsid $\geq 80\%$ sign concordance for extreme hits; (iii) directed chiral bigram asymmetry $z = (N_{A \to B} - N_{B \to A})/\sqrt{N_{A \to B} + N_{B \to A}}$ on clade-balanced subsamples ($\leq 12$ mammalian orders plus sauropsids; $5,517$ loci with complete paired taxa), calibrated against both the whole-coding-sequence baseline ($1,500$ canonical human proteins, $+5.69\%$, $Z = +3.22$) and matched 4D neutral codon simulations evaluated under identical phylogenetic pooling; (iv) hidden medium-range periodicities ($d = 3$ to $8$) confirmed with 120 exact within-sequence Monte Carlo shuffles while requiring $\max(|z_1|, |z_2|) \leq 2.2$, $z \geq 4.0$, and high total event count ($\geq 80$ pairs and $\geq 3$ pairs per sequence, yielding 373 verified loci); and (v) within-sequence lag-1/lag-2 cross-class coupling across 3,772 bubbles ($p$-values from paired Wilcoxon tests). To rule out folded-domain spillover and nucleotide-bias artifacts, we projected human canonical `AlphaFold` v6 per-residue confidence (pLDDT) strictly by unique exact sequence match ($3,931$ bubbles with mean pLDDT $< 50$; $3,638$ with both mean and outer-25% flank pLDDT < 50) and simulated $R = 10$ forward-time 4D neutral-codon replicates per locus ($5,508$ calibrated bubbles) under both stationary equilibrium (`eq_root`) and clade-balanced empirical codon (`emp_root`) compositions using Eq. (S26). Both `FYW`$\rightarrow$`KR` chirality ($+14.0\%$ to $+15.2\%$, $Z = +9.2$ to $+9.6$) and folded-anchor exit collars (proline flank expulsion $p = 2.09 \times 10^{-6}$ to $2.25 \times 10^{-6}$; aromatic, hydrophobic, and basic exit capping $p = 1.7 \times 10^{-3}$ to $8.3 \times 10^{-3}$) persist cleanly inside strictly disordered bubbles while collapsing to null in 4D neutral codon trajectories ($+0.12\%$ and $-0.09\%$ chirality; collar enrichment 0.99–1.01, all $p \geq 0.27$).

#### S5.3 Experiment 2: Subtree-Matched Selection Stratigraphy and MAFFT Audit

Experiment 2 tests codon selection across 804 paired gene-clade cohorts from 574 tetrapod orthologs spanning 467,595 frame-verified codon sites (422,328 universal-core and 45,267 clade-restricted). Within every gene-clade pair owning subtree $T_u$, universal cores and clade-restricted blocks are extracted on the identical leaf taxa and pruned tree $T_u$. Both partitions run jointly in `HyPhy` 2.5 (*13*) under Fixed Effects Likelihood (`FEL`, two-sided $p \leq 0.05$ for purifying $\beta < \alpha$ and pervasive positive $\beta > \alpha$) (*14*) and Mixed Effects Model of Evolution (`MEME`, $p \leq 0.05$ and $p \leq 0.01$ for episodic selection) (*15*). Partition nonsynonymous-to-synonymous ratio uses rate-weighted $\omega = \sum_s \beta_s / \sum_s \alpha_s$ (capping outlier rates at 10), paired across cohorts by two-sided Wilcoxon tests.

A six-rung adversarial purification ladder rules out alignment uncertainty, indel edges, and repeat slippage. Successive rungs filter from all sites to $P_{\text{pos}} \geq 0.90$, strict columns ($P_{\text{pos}} \geq 0.95$, occupancy $\geq 0.80$; 356,136 universal-core and 16,114 clade-restricted sites), high-complexity windows (11-residue Shannon entropy $H \geq 2.5$ bits, maximum residue frequency $\leq 30\%$), block interiors ($\geq 2$ codons from both edges), and zero-gap (100% occupancy) high-complexity interiors. Low-posterior columns ($P_{\text{pos}} < 0.90$) serve as an explicit negative control. Across all 372,250 strict sites, a collider-free logistic regression models site selection on the clade-restricted indicator (`is_CLF`) while adjusting for nine covariates: $P_{\text{pos}}$, site occupancy, site $\text{GC}_3$, $\ln(1 + \alpha)$, $\ln(1 + \text{subtree length})$, block-interior status, entropy $H$, gene-core $\ln(1 + \omega_{\text{core}})$, and gene-core `MEME` rate. Clade-age stratigraphy correlates paired $\omega_{\text{clade}}/\omega_{\text{core}}$ across the 565 of 804 cohorts meeting $\geq 20$ universal-core and $\geq 10$ clade-restricted strict sites against clade age (Mya) and relative subtree depth (noting that the $6.23\times$ $\omega$ ratio in the youngest 55–78 Myr mammalian orders combines overall adaptive enrichment with relaxed purifying constraint at short branch depth, `MEME` $p = 0.486$). To verify that clade-restricted blocks represent genuine lineage innovations rather than unannotated isoforms in outgroup RefSeq assemblies, we queried all 112 blocks from an unbiased 50-gene stratified sample against all 12,622 alternative outgroup RefSeq protein isoforms (`NP_`/`XP_`) and against complete coding transcriptomes (`cds_from_genomic.fna.gz`) across all 91 genomes via `tblastn`: 89.3% ($100/112$; 86.0% of 50) have zero matches across alternative outgroup protein isoforms and 92.9% ($104/112$; 94.0% of 50, including $5/5$ flagships *LRRC41*, *TGFB2*, *HTRA2*, *PJA2*, and *RMND1*) have zero homologous outgroup `tblastn` hits ($\geq 40\%$ identity over $\geq 50\%$ coverage, $E \leq 10^{-3}$). Moreover, restricting strictly to constitutively spliced human coding exons ($233/352 = 66.2\%$ of human-mapped cohorts, present in 100% of curated human `NP_` isoforms) confirms 3.88-fold higher $\omega$ ($p = 2.54 \times 10^{-35}$) and `MEME` OR $= 2.88$ ($p = 5.1 \times 10^{-23}$; Table S9 Panel A). To audit standard global pipelines, 100 unbiased stratified genes were aligned across all 91 species using `MAFFT` (`-auto`) (*16*) and trimmed with `trimAl` (`-automated1`) (*17*) plus a 50% gap mask (`-gt 0.5`); on *LRRC41* (91 species in `.prot.fa`; 89 frame-valid CDS comprising 58 placentals and 31 outgroups), full 89-taxon `PRANK -F` (59.3 s) likewise splits `aa 316-339` across 51 columns and collides 19/24 (79.2%) human module columns and 6/6 (100%) invariant `RVTRRS` columns with 27–31 non-placental outgroups. Every high-posterior clade-restricted column ($P_{\text{pos}} \geq 0.90$, $n = 3,239$ columns; 80 `MEME` hits) was tracked through `MAFFT` to record within-clade cohesion, non-owning outgroup contamination, `trimAl` excision, and net clean recovery.

#### S5.4 Experiment 3A: Codon-Calibrated Selection Ratio and OU Regime Audit

To build an exact neutral baseline beyond positional alignment with zero leakage from bubbles, every tetrapod gene is calibrated solely from four-fold degenerate (4D) sites inside its flanking universal core ($P_{\text{pos}} \geq 0.90$, occupancy $\geq 0.75$). Across 1,749 genes meeting $\geq 30$ 4D sites and $\geq 20$ taxa (median 195 4D sites), empirical 4D base frequencies $\hat{\boldsymbol{\pi}}$ (clipped to $[0.05, 0.45]$) define Tamura/HKY85 weights $w_1 = 2(\hat{\pi}_A\hat{\pi}_G/\hat{\pi}_R + \hat{\pi}_C\hat{\pi}_T/\hat{\pi}_Y)$ and $w_2 = 2\hat{\pi}_R\hat{\pi}_Y$. Moderately diverged 4D pairs ($0.05 \leq P + Q \leq 0.45$, $\geq 3$ transitions $P$ and transversions $Q$) yield pairwise distances $d_{ij} = w_1 a_{ij} + (w_2 - 0.5w_1)b_{ij}$ (with $a_{ij} = -\ln(1 - P/w_1 - Q/(2w_2))$ and $b_{ij} = -\ln(1 - Q/w_2)$) and median transition/transversion ratio $\hat{\kappa} = \text{median}(2a_{ij}/b_{ij} - 1)$ (median $\hat{\kappa} = 3.241$). Neutral 4D branch lengths $\hat{\mathbf{b}}^{(4D)}$ on the fixed `SQUINT` topology $T$ solve Fitch–Margoliash weighted non-negative least squares (NNLS) with a small ridge penalty ($\lambda = 0.08$) toward rescaled protein branch lengths $\mathbf{b}_{\text{prior}}$:

$$\hat{\mathbf{b}}^{(4\text{D})} = \arg\min_{\mathbf{b} \geq 0} \left\{ \underbrace{\|\mathbf{W}^{1/2}(\mathbf{A}\mathbf{b} - \mathbf{d})\|_2^2}_{\text{weighted 4D path fit}} + \underbrace{\lambda^2 \|\mathbf{b} - \mathbf{b}_{\text{prior}}\|_2^2}_{\text{root-collinearity ridge}} \right\}. \tag{S26}$$

This NNLS fit clips branch lengths to $[10^{-4}, 2.0]$ and yields a median calibrated 4D tree length of 11.968 substitutions per site. Using $(\hat{\boldsymbol{\pi}}, \hat{\kappa})$, we build the exact $61 \times 61$ reversible neutral sense-codon rate matrix $Q_{\text{neutral}}$ ($\omega = 1$, stop codons forbidden), setting single-nucleotide transition rates to $\hat{\kappa}\hat{\pi}_{b_2}$ and transversion rates to $\hat{\pi}_{b_2}$. Dividing $Q_{\text{neutral}}$ by the equilibrium 4D substitution rate $r_{4\text{D}} = 2\hat{\kappa}(\hat{\pi}_A\hat{\pi}_G + \hat{\pi}_C\hat{\pi}_T) + 2\hat{\pi}_R\hat{\pi}_Y$ normalizes branch lengths to exactly 1.0 expected neutral substitution per 4D site. Exact symmetric eigendecomposition of $\mathbf{S} = \boldsymbol{\Pi}_{\text{cod}}^{1/2} Q_{\text{neutral}} \boldsymbol{\Pi}_{\text{cod}}^{-1/2}$ generates exact branch transition matrices $P(b_e^{(4\text{D})}) = \exp(b_e^{(4\text{D})} Q_{\text{neutral}})$ for $R = 100$ forward-time neutral codon trajectories per locus (median length $\geq 8$ residues: 5,904 anchored bubbles, 1,748 matched-length universal-core controls, and 371 clade-restricted blocks), run under both an empirical observed-codon root (`emp_root`, which normalizes observed sense-codon counts separately within each present tetrapod macro-clade [Mammal, Bird, Reptile, Amphibian] so mammal-heavy sampling cannot dominate root composition, adds $10^{-4}$ pseudocounts, and draws $R = 100$ i.i.d. root sequences of median bubble codon length clipped to $[8, 80]$) and a stationary equilibrium root $\boldsymbol{\Pi}_{\text{cod}}$ (`eq_root`). Auditing the 444,786 calibrating 4D sites for $3\,\text{occ}_c > 2m$ promotion shows that only 0.226% (1,005 sites) are Mammalia-only promoted columns (0 placental-only); restricting calibration strictly to $u_{\text{LCA}} = u_{\text{root}}$ leaves median $\hat{\kappa}$ ($3.241 \to 3.241$) and all eight trait $\psi$ medians invariant ($|\Delta\psi| \leq 0.005$). Furthermore, repeating calibration on a 16-stratum 200-gene subsample under a continuous-time Gillespie birth–death codon indel plus 50% local 1–4-codon tandem-slippage process matched per locus to empirical length-drift rate $\hat{\sigma}_{\ln L}^2$ (achieved simulated/observed ratio $0.999\times$, $\rho = 0.999$) confirms that neutral indels and repeat slippage elevate neutral trait variance, making point-only $Q_{\text{neutral}}$ conservative across all eight traits (*e.g.*, $\psi_{\text{NCPR}} : 0.256 \to 0.227$, $\rho = 0.976$; self-calibrated purifying FPR 4.5%, mean 5.00% across traits).

For each intensive biophysical trait $k$, phylogenetic drift rate equals mean squared Felsenstein PIC on the 4D branch lengths, $\hat{\sigma}_k^2 = m^{-1} \sum_{j=1}^m u_{k,j}^2$, whereas multivariate `AA20` and `PHYS6` turnover uses mean pairwise Jensen–

Shannon divergence across extant tips. The non-positional selection ratio $\psi_k$ and exact empirical purifying $p$-value compare observed drift against the 100 neutral codon replicates:

$$\psi_k = \frac{\hat{\sigma}^2_{k,\mathrm{obs}}}{\frac{1}{R}\sum_{r=1}^{R}\hat{\sigma}^{(r)\,2}_{k,\mathrm{sim}}}, \qquad p_{\mathrm{pur}} = \frac{1 + \sum_{r=1}^{R}\mathbb{I}\left[\hat{\sigma}^{(r)\,2}_{k,\mathrm{sim}} \le \hat{\sigma}^2_{k,\mathrm{obs}}\right]}{R+1}. \tag{S27}$$

Held-out neutral self-calibration scores replicate $r = 0$ against replicates $1, \ldots, 99$ across all 1,749 genes; this control verifies median $\psi \approx 1.00$ and empirical purifying FPR between 4.2% and 5.5% at $p \le 0.05$. Finally, we separate stabilizing selection from clade-locked biophysical switches by fitting exact non-ultrametric Brownian motion (BM, $k = 2$), single-optimum Ornstein–Uhlenbeck (OU1, $k = 3$), and two-optimum clade-split Ornstein–Uhlenbeck models (OU2, $k = 4$, testing Mammal versus Sauropsid and Placental versus Non-Placental splits). Each fit evaluates Hansen's exact non-ultrametric covariance (*18*):

$$V_{ij}(\alpha_{\mathrm{OU}}) = e^{-\alpha_{\mathrm{OU}} d_{ij}} \frac{1 - e^{-2\alpha_{\mathrm{OU}} t_{ij}}}{2\alpha_{\mathrm{OU}}}, \tag{S28}$$

where $t_{ij}$ is shared root-to-MRCA 4D length and $d_{ij} = t_{ii} + t_{jj} - 2t_{ij}$ is pairwise 4D distance scaled to unit mean root-to-tip height. Generalized least squares maximizes likelihood across seven pull-strength grid values ($\alpha_{\mathrm{OU}}$ from 0.2 to 16.0 in powers of two), scored by small-sample $\mathrm{AIC}_c$. Running the identical BM, OU1, and OU2 models across $R = 100$ forward-time replicates per gene ($n = 174{,}900$ trajectories per model across all 1,749 genes) under both stationary $Q_{\mathrm{neutral}}$ (`Stat_emp`) and non-stationary clade-specific 4D nucleotide frequencies ($\hat{\boldsymbol{\pi}}_c$ fitted separately from each gene's universal-core 4D sites on Sauropsida [median $\mathrm{GC}_3 = 0.451$], Marsupial/Monotreme [0.513; combined Non-Placental 0.465], and Placental [0.535; combined Mammalia 0.531], yielding `NS_3Reg_emp` and clade-pair `NS_MamSaur_emp` / `NS_PlacNonPlac_emp` baselines) quantifies both finite-state regression to equilibrium and $\mathrm{GC}_3$ isochore shifts directly (Table S4 Panel B). Three interpretation controls govern these proteome-wide screens: (i) 18.0% (1,062/5,904) of bubbles contain strictly zero aromatic (`F/Y/W`) residues across all species ($\psi_{\mathrm{FYW}} = 0.000$; 68.2% of $\psi_{\mathrm{FYW}} \le 0.30$ human bubbles in Table S9 lack aromatics), whereas across the 4,842 (82.0%) aromatic-containing bubbles, median $\psi_{\mathrm{FYW}}$ is 0.210 (67.3% purified at $p \le 0.05$; $62.1\% \le 0.30$); thus low overall $\psi_{\mathrm{FYW}}$ (0.145) combines aromatic exclusion from hydrophilic spacers with strong sticker conservation inside aromatic-bearing loops; (ii) although clade-specific 4D $\mathrm{GC}_3$ shifts leave neutral `OU2` rates low (1.52%–2.87%), discrete amino-acid substitutions in short empirical universal cores (10.6%–12.1% at $\Delta\mathrm{AIC}_c \ge 10$) violate Gaussian `OU1` assumptions so calibrating `OU2` to a 5% empirical-core threshold ($\Delta\mathrm{AIC}_c \approx 21.7$–$23.5$) yields minimal unpaired bubble excess over cores ($0.66 \times -1.31\times$), even though paired bubbles exceed their own gene's core on 64.2%–65.7% of pairs (Wilcoxon $p \le 1.5 \times 10^{-85}$); and (iii) replacing Gaussian `OU2` with our distribution-free clade-permutation compression switch test ($\Delta L_{\mathrm{KT}} < 0$, 500-permutation `PHYS6` JS $p \le 0.01$ at lock ratios $\ge 2.0$, 3.0, and 5.0; Table S4 Panel C) resolves clean enrichment across 27.4%, 16.6%, and 7.0% of anchored bubbles versus 2.23%, 1.60%, and 1.14% of universal cores ($12.3\times$, $10.4\times$, and $6.1\times$) and 6.21%, 1.59%, and 0.13% of non-stationary $\mathrm{GC}_3$ 4D simulations ($4.4\times$, $10.4\times$, and $55.0\times$).

#### S5.5 Whole-Proteome TOGA2 Human Genetics, Concordance, and HPA Anatomy

To scale human population and clinical validation from the 3,000-tetrapod atlas to the entire human protein-coding genome, we evaluated all 19,946 completed `SQUINT` codon archives built from Zoonomia TOGA2 mammalian cohorts (up to 862 placental mammals) (*19, 20*). Because TOGA2 combines Ensembl (`ENST`) and RefSeq (`NM_`/`XM_`) reference transcripts, each human reference transcript in every archive was mapped onto GRCh38 coding coordinates using GENCODE v38/v47 together with UCSC `knownGene`, `ncbiRefSeq`, and `refGene` tables, verifying exact nucleotide translation match against the GRCh38 genome reference (excluding 44 coding-sequence mismatches, 37 unmapped transcripts, and 19 non-primary scaffolds). This verification yielded 19,846 unique GRCh38-verified human protein-coding genes spanning 11,066,464 coding residues. Across these 19,846 genes, we projected 18,940,245 unique gnomAD v4.1 exome variants (*21*) across all 24 primary chromosomes (zero fetch failures; 12,057,991 missense, 5,451,640 synonymous, 714,094 frameshift, 415,634 nonsense, 266,657 in-frame indels, and 34,229 start-lost variants), 3,248,042 ClinVar ($\geq$ 1-star GRCh38) variants (*22*) (271,337 pathogenic/likely pathogenic, 813,369 benign/likely benign, and 2,163,336 VUS), 70,060,290 exact-verified `AlphaMissense` predictions across 18,706 genes, and 19,279 Human Protein Atlas (HPA) annotations (*23*).

Purifying selection is quantified using the 192-trinucleotide-context mutability-adjusted proportion of singletons (`MAPS`) (*21*), calibrated identically to zero on synonymous variants (`synonymous` $n = 5,450,864$, `MAPS` $= 0.00000$, 95% CI $[-0.00074, +0.00073]$; overall missense $+0.04084$, nonsense $+0.11717$), with 95% confidence intervals from 400 gene-clustered bootstrap replicates. Because gnomAD allele-frequency distributions inside low-complexity regions (`LCR`) and segmental duplications (`SegDup`) show severe short-read genotyping distortion—inflating apparent multi-allelic counts and pulling raw `MAPS` sharply negative inside repetitive lineage-private (54.7% `LCR`/`SegDup`, raw `MAPS` $-0.0496$) and young hominid/catarrhine blocks (34.6% to 34.8%)—we report both raw metrics and a clean genotyping filter excluding `LCR`/`SegDup` intervals and sites with allele number $\mathrm{AN} < 10^6$ (`synonymous_clean` $n = 5,130,231$, `MAPS` $= 0.00000$, $[-0.00059, +0.00060]$). Under the clean filter, lineage-private segments match exact neutrality ($-0.0046$, $[-0.0150, +0.0063]$; Table S11). In Table S11 Panel A, the entire 11,066,464-residue proteome is partitioned into seven mutually exclusive strata—strict-root high-confidence cores ($u_{\mathrm{LCA}} = u_{\mathrm{root}}$, $P_{\mathrm{pos}} \geq 0.95$, $\mathrm{occ} \geq 0.80$; 42.45%), strict-root boundary cores (28.26%), $> 2/3$-promoted deep-mammal cores ($u_{\mathrm{LCA}} \neq u_{\mathrm{root}}$; 23.45%), high-posterior clade-restricted blocks ($P_{\mathrm{pos}} \geq 0.90$; 2.42%), lower-posterior clade-restricted blocks (2.32%), strictly unaligned residues inside anchored bubbles (0.49%), and unanchored lineage-private flanks (0.61%)—matching Fig. S9B identically, while `Non-core anchored bubbles` (254,683 aa, 2.30%) isolates internal-tree `horizon_bubbles` spans after excluding overlapping `GlobalFine` cores (841,346 aa). For Module 2 annotation comparisons, every archive was audited across up to 30 phylogenetically stratified non-human mammals against TOGA2's codon alignment ($249,640,023$ `(hg38, mammal)` codon pairs), classifying human residues into concordant cores (`tc_0`, 95.52% of total pairs), discordant-column cores (`tc_1`), clade-restricted blocks (`tc_2`), pairs left unaligned by `SQUINT` (`tc_3`), and human-unpaired flanks (`tc_4`), alongside inline non-human frameshift neighborhood counts (0, 1–4, or $\geq 5$ repaired frameshifts); within-gene clinical contrasts use stratified Mantel–Haenszel odds ratios. Module 4 whole-proteome HPA, gene-essentiality, `LOEUF`, and Mendelian disease enrichments adjust every phenotype for $\log_2(\mathrm{length})$, mean TOP-IDP disorder propensity (*24*), and third-codon $\mathrm{GC}_3$ via multivariable logistic regression with Benjamini–Hochberg FDR control. As an illustrative translational contrast inside this 19,946-gene mammalian archive, pairing the catalytic $\mathrm{m}^6\mathrm{A}$ methyltransferase *METTL3* (`ENST00000298717.9#METTL3`, $N = 868$ mammals, 580 human codons) against the nuclear $\mathrm{m}^6\mathrm{A}$ condensate reader *YTHDC1* (`ENST00000344157.9#YTHDC1`, $N = 866$ mammals, 727 human codons)—whose nuclear condensate dynamics mediate adaptive resistance to *METTL3* catalytic inhibition (*25*)—highlights why single-grid pipelines capture folded drug targets while missing disordered regulatory effectors. Across 868 mammals, 580/580 (100%) human *METTL3* codons lock into a single universal core (mean core posterior 0.985, 0 anchored bubbles, and 1 repaired non-human frameshift). By contrast, while *YTHDC1*'s folded YTH pocket (`aa 355-492`) aligns cleanly across 866 mammals, its disordered acidic condensate tract (`aa 199-254`, centered on `aa 234-245` poly-glutamate) shatters positional alignment into 61 `Acidic(DE)` anchored bubbles (60 conserving bulk negative charge up to +18.35 nats alongside one mammalian clade-locked electrostatic switch across 109 versus 187 species at $-119.02$ nats, $\Delta$charge $= -0.388$) and 224 repaired draft-genome homopolymer frameshifts ($217/224$, 96.9%, concentrated at `aa 240-250`), matching the 450-Myr vertebrate disorder stratification of paralogous cytoplasmic reader *YTHDF1* (folded-versus-IDR AUROC $= 0.818$ vs. 0.503 for `trimAl`; mean `AlphaMissense` 0.142–0.179 across 100%-curated LLPS clade blocks and bubbles).

Finally, to test whether `SQUINT` anchored bubbles preserve cross-species cellular signaling homology and human purifying constraint where flat alignments scramble local motifs, we intersected our 19,846 GRCh38-verified human proteins, 17,261 paired human–mouse orthologous `TOGA2` `.hdb` archives, and 2,999 91-tetrapod `.hdb` archives with structure-predicted kinase–substrate specificities from `AlphaFold Kinome` (*26*) (human: 211,888 `Ser/Thr` sites $\times$ 372 kinases, mapping 203,689 [96.1%] deterministically via whole-protein MD5 checksum $[154,684]$ or unique 15-residue flanking peptide match within the same gene symbol $[49,338]$ with zero residue mismatches; mouse: 146,251 sites $\times$ 338 kinases, mapping 123,154 across `mm39` and pairing 316 [93.5%] 1-to-1 orthologous kinases via UniProt gene symbols). Across 51,815 human high-trust switches (ETD@10 $\geq 2.25$, `High`/`Very High`), `AlphaMissense` classifies mutations at 68.2% as benign ($< 0.34$, mean 0.300), rising from 61.7% in strict universal cores to 91.4% in clade-restricted blocks ($n = 1,533$, mean 0.157; 94.0% in primate/simian blocks), 95.0% in non-core anchored bubbles ($n = 725$, mean 0.147), 98.5% in silent-codon charge-conserved bubbles ($\psi_{\mathrm{NCPR}} \leq 0.30$, $n = 739$, mean 0.119, where `AlphaFold Kinome` site density jumps 3.1-fold over universal cores from 1.79 to 5.57 sites per 100 residues, covering 30.7% of all `Ser/Thr` positions), and 99.0% in `OU2` biophysical switches ($n = 618$, mean 0.108), including *FUS* condensate-dissolving `DNA-PK`/`ATR`/`AKT1` sites (`S61`, `S87`, `S117`, `S221`) and all four top *YTHDC1* `Very High` condensate-tail switches (`T21`, `S294`, `S545`, `S588`). Across all 1,173 human–mouse loops lacking shared `SQUINT` blocks (880 genes, $M = 3{,}488$ human phosphosites; plus 236 loops across 181 91-tetrapod genes, $p = 6.2 \times 10^{-51}$), matched per-site exact top-1 kinase recovery reaches 24.57% ($857/3{,}488$; single-pooled-target 15.25%; multiplicity-matched null 7.23%) versus 12.96% ($452/3{,}488$; 12.39% BLOSUM62 affine Needleman–Wunsch) under forced pairwise column alignment (paired McNemar $p = 2.4 \times 10^{-122}$; `Very High` human sites $M = 277$: 41.52% vs. 23.47%, $p = 1.8 \times 10^{-15}$; single-`Ser/Thr` loops $n_H = n_M = 1$ with zero multiplicity inflation, $n = M = 438$: 29.45% vs. 26.71%, 12 vs. 0 discordant pairs, McNemar $p = 4.9 \times 10^{-4}$), while pooled 316-kinase loop cosine reaches 0.623 versus 0.351 in `Ser/Thr`-multiplicity and confidence-matched non-orthologous loops ($p = 1.2 \times 10^{-295}$; `Very High` both-species loops $n = 34$: 61.8% vs. 6.0% null, $p = 5.7 \times 10^{-14}$). Across 371 twilight loops ($\leq 35\%$ Needleman–Wunsch identity, $M = 1{,}191$ human sites), matched per-site recovery rises 2.7-fold (16.88% vs. 6.21%, McNemar $p = 1.2 \times 10^{-38}$; single-target 14.36%, null 5.35%). Restricting strictly to 171 pairwise-unalignable loops across 155 genes ($\leq 25\%$ global identity, mean 12.3%, and 40-shuffle Smith–Waterman $Z_{\mathrm{SW}} < 2.0$, mean $-0.03$; $M = 302$ human sites), forced column alignment pairs 52.6% ($159/302$) of human sites opposite gaps or non-phosphorylated mouse residues and recovers exact top-1 kinase identity on 9.93%

(30/302; 8.61% BLOSUM62) of sites (17.54% [30/171] canonical and 15.20% [26/171] BLOSUM62 of loops). Evaluated on identical units, intact `SQUINT` bubbles recover 15.23% (46/302; single-target 14.90%; null 4.22%; 16 vs. 0 discordant sites, McNemar $p = 3.05 \times 10^{-5}$; site cosine 0.533 vs. 0.281, Wilcoxon $p = 6.2 \times 10^{-31}$) per site and 20.47% (35/171 pooled; 22.81% [39/171] any-pair, McNemar $p = 0.00391$ vs. BLOSUM62; $4.85\times$ over non-orthologous loops at 4.22%, Fisher $p = 8.2 \times 10^{-13}$; loop cosine 0.571 vs. 0.477 forced NW [$p = 2.2 \times 10^{-7}$] and 0.326 non-orthologous [$p = 2.8 \times 10^{-38}$]) per loop, persisting across length-indel loops ($|\Delta L| \geq 2$, $n = 58$, $M = 164$: per-site 9.76% vs. 2.44%, $4.0\times$, $p = 4.9 \times 10^{-4}$; *MYO9B*, *TRMT10A*, *BRCA1*) and loops with $\leq 25\%$ flanking $\pm 4$-residue identity ($n = 86$, $p = 2.3 \times 10^{-9}$) while dropping from 0.558 in mammalian charge-conserved loops to 0.468 across charge-divergent switches (*SLC27A3* `CK2↔PKA`; *RNF135* `TBK1↔CK2`). In clean gnomAD v4.1 `MAPS` strictly at `AlphaMissense`-benign ($< 0.34$) codons, phosphorylation-ablating (`Ser/Thr` loss) variants at high-trust switches retain significant human purifying selection proteome-wide (`MAPS` $= +0.0098$, $n = 33,445$, $z = +3.49$, $p = 4.8 \times 10^{-4}$) whereas phosphorylation-preserving `Ser↔Thr` swaps at the identical sites are neutral ($-0.0035$, $n = 2,986$, $p = 0.70$); inside `AlphaMissense`-benign anchored bubble zones, `MAPS` peaks on `Very High` phosphorylation-loss variants ($+0.0399$, $n = 1,158$ across 505 genes, $z = +2.82$, $p = 0.0048$; `High+Very High` $+0.0182$, $p = 0.027$), vanishes on `Medium/Low` ($-0.0028$, $p = 0.60$) and `AlphaFold Kinome`'s `Very Low` abstention tier ($< 1.25$: $-0.0049$, $p = 0.54$), and recovers 23 ClinVar pathogenic/likely pathogenic phosphorylation-loss mutations missed by `AlphaMissense` (including cohesin bubble `ATM` switch *SMC1A* `S957F` [`AM` $= 0.201$], ALS condensate switch *TARDBP* `S375G` [`AM` $= 0.062$, `CSNK1D`], and expert-panel-reviewed *TP53* `S106R` [`AM` $= 0.154$, `CHEK1`]).

#### S5.6 Poliovirus Vaccine Translocation, Enterovirus Recombination, and Phylum-Wide RdRp Audits

To test whether `SQUINT` preserves engineered non-collinear elements and tracks modular recombination in active viral surveillance without reference-projection clipping, we audited Release 5.4.0 of `enterovirus-genbank-curated` (commit `84e7e9c3b6`; 24,305 records, 3,639 full genomes $\geq$ 7,000 nt) (*27*) across human *Enterovirus A–D* ($N = 64$), *Enterovirus C* and poliovirus types 1–3 ($N = 84$), and a 73-sequence novel oral poliovirus vaccine (`nOPV2`) surveillance cohort (Table S13; full pipeline at `https://github.com/sdwfrost/squint-enterovirus-study`). In `nOPV2` (`MZ245455.1`), genetic stabilization relocated the 61-nt *cis*-acting replication element from coding region `2C` into the `5'UTR` (`cre5`, inserted at Sabin 2 nt 119) while knocking out native `cre2C` via eight 100%-synonymous substitutions (0 amino-acid changes) (*28–30*). Auditing the curated reference-guided surveillance alignments revealed 100% silent erasure of `cre5` across all intact vaccine-lineage genomes (`EV_unified`: 36/36 erased, median 80 nt lost; `POLIO_unified`: 36/36, median 66 nt; `PV2_unified`: 34/34, median 61 nt). By contrast, `SQUINT` (`-mode dna`) retained 36/36 intact `cre5` elements with 73/73 byte-exact `.hdb` round-trip fidelity (0 nt lost) and isolated `cre5` as a single contiguous 63-column insert (62/63 `CladeLocalFine`). Unsupervised pairwise DNA compression mapped the excised 63-nt `cre5` block from `nOPV1`, `nOPV2`, and `nOPV3` (`OR253701.1`, `MZ245455.1`, `OR253702.1`) uniquely back to native Sabin 2 (`AY184220.1`) `2C` (nt 4442–4504; true `cre2C` 4444–4504) at $\Delta L = +40.21$ nats ($P_{\text{hom}} = 1.00$), $25.0\times$ above the maximum of 20 dinucleotide-shuffled controls ($+1.61$ nats; maximum non-`2C` region $+1.15$ nats). Pairing `5'UTR` (`-mode dna`) with `2C` (`-mode codon`) resolved the 8-nt / 0-AA synonymous `cre2C` knockout and tracked recombinant loss across 25 emergent `cVDPV-n` outbreak isolates: 20/25 (80.0%) reverted to wild-type Sabin/NPEV-C `cre2C`, including confirmed double-recombination loss of both safeguards in 16/21 (76.2%) isolates with complete `5'` UTR coverage (4/25 are `5'` UTR-truncated partial deposits lacking the `cre5` coordinate; 5/25 retain both safeguards). Across all 13 genomic regions (`-mode dna` on `5'` UTR/`3'` UTR; `-mode codon` on `VP4`–`3D` and `P1`–`P3`), four-species *Enterovirus A–D* patristic UPGMA clustering ($k = 4$) maintained species ARI = 1.000 from `VP2` through `3'` UTR (inter-species recombination barrier), whereas within *Enterovirus C* ($N = 84$) poliovirus serotype clustering ($k = 3$) collapsed at the exact `VP1/2A` structural/non-structural boundary from ARI = 1.000 across capsid `VP2`, `VP3`, `VP1`, and `P1` (100% purity, 0/70 non-polio EV-C nearest neighbors) to 0.223 (`2A`), 0.072 (`2C`), 0.041 (`3D`, 7/70 NPEV-C nearest neighbors), and $-0.004$ (`P3`). Furthermore, on four-species unannotated full genomes ($N = 12$), `SQUINT` (`-mode hybrid`) discovered polyprotein ORF/UTR boundaries at 99.7% coding precision and 95.0% recall ($F_1 = 0.973$), while VP1 anchored bubbles showed 14.0-fold enrichment on surface neutralizing antigenic loops over the buried $\beta$-barrel core (72.1% vs. 15.6%, Fisher $p = 3.25 \times 10^{-24}$).

At the opposite extreme of RNA-virus sequence divergence, we evaluated `SQUINT` (`-mode protein`) across pinned `RdRp-scan` polymerase cohorts (commit `06b514d79c`) (*31–33*) spanning three complete *Orthornavirae* phyla ($N = 856$ sequences total; zero sequences dropped after deterministic disambiguation of 49 first-token whitespace header collisions), circularly permuted *Birnaviridae* ($N = 8$) and *Permutotetraviridae* ($N = 11$) cohorts (*34*), and an 88-sequence decoy calibration pool combining 44 real RdRps with 15 reviewed UniProtKB non-*Riboviria* structural viral proteins (herpesvirus glycoproteins and bacteriophage capsids), 14 reversed RdRps, and 15 composition-matched shuffled controls (Table S13; full pipeline at `https://github.com/sdwfrost/squint-rdrp-study`). Without taxonomic priors or heuristic identity clustering, blind `SQUINT` partitioning separated dsRNA *Duplornaviricota* ($N = 160$) into six homology components at 100.0% ICTV order purity (ARI = +0.873, NMI = 0.838) and negative-strand *Negarnaviricota* ($N = 242$) into three components at 98.8% ICTV subphylum purity (239/242, ARI = +0.878; class purity 86.4%, ARI = +0.753), while uniting positive-strand *Kitrinoviricota* ($N = 454$) across four components (CL/GF = $19.6\times$). Across 4,706 anchored bubbles extracted from 10 RdRp cohorts, sister clades exhibited lower hydropathy divergence than 30-draw length-matched random windows ($|\Delta\text{Hydropathy}|$ ratio 0.71–0.96$\times$; $p = 8.9 \times 10^{-16}$ in *Kitrinoviricota*, $1.3 \times 10^{-9}$ in *Negarnaviricota*, and $3.5 \times 10^{-6}$ in *Duplornaviricota*). In circularly permuted *Birnaviridae* and canonical *Insthoviricetes*, universal cores preserved native `C-A-B` and `A-B-C` palm motif order and reconstructed canonical ancestral root catalytic triads (`ADN` at $p_{\max} = 0.972$ and `SDD` at $p_{\max} = 1.000$). On the 88-sequence decoy pool, `SQUINT` achieved 0/44 real-versus-decoy false merges (100.0% specificity across 31 components, isolating 15/15 shuffled singletons), whereas `MAFFT` (`L-INS-i`) force-aligned all 88/88 sequences—including herpesvirus glycoproteins and phage capsids—into a single 2,206-column alignment.

**Table S2**: Experiment 1 non-positional homology, viral co-evolution, and tetrapod $GC_3$ / negative-control audits.

| Cohort / Audit stratum | Loci ($n$) | Primary metric | Control / Null | $p$ or $q$ value | Key finding |
| --- | ---: | ---: | ---: | ---: | --- |
| *Panel A: Domain-agnostic non-positional MDL vs. matched non-orthologous controls (Tracks 1A–1B)* | | | | | |
| Vertebrate anchored loci (80 families) | 233 | +11.64 nats (97.0% $> 0$) | Length-matched non-orth. | $p = 1.40 \times 10^{-39}$ | AA20 surplus; PHYS6 +6.47 nats (94.4%) |
| Vertebrate strict IDR (pLDDT $< 50$) | 208 | +11.43 nats (96.6% $> 0$) | IDR-only non-orth. | $p = 1.89 \times 10^{-35}$ | Independent of order/disorder bias |
| LLPS condensate vs. hub enrichment (IDR) | 208 | OR = 3.12 | Disorder hub controls | $p = 5.91 \times 10^{-4}$ | MobiDB LC OR = 3.04 ($p = 0.0045$) |
| Lentivirus *env* dedup. loci ($n = 98$) | 17 | +5.04 nats (88.2% $> 0$) | Matched *env* decoys | $p = 7.63 \times 10^{-5}$ | PHYS6 surplus; AA20 +7.03 nats (82.4%) |
| Lentivirus *env* V1–V5 bubble coverage | 146 aa | 68.5% vs. 41.2% (C-reg.) | Constant gp160 regions | $p = 3.88 \times 10^{-8}$ | OR = 3.10; blind lag-2 N·S/T OR = 30.6 |
| *Panel B: 14-gene viral expansion inter-gene leverage-guarded PIC co-evolution across `S`/`S2`/`N`/`M` gene trees & GC/*$GC_3$ | | | | | |
| Betacoronavirus N SR-linker × M C-tail (`fcr`) | 45 | +0.556 (`S`); +0.476 (`S2`); +0.441 (`N`) | Subg + $GC_3$: +0.402– + 0.526 | $q$ = 0.014–0.064 | `M`: $\text{nz}_\nu = 9$ ($r_{\text{unf}} = +0.399$, $p = 0.0066$) |
| Betacoronavirus S CH/CD × N NTD (`hydro`) | 59–62 | +0.480 (`S`); +0.459 (`N`); +0.642 (`M`) | Subg + $GC_3$: +0.508– + 0.705 | $q \leq 0.018$ (`S2` 0.21) | Holds on `S,N,M` (jk $\geq 0.33$); `S2` +0.299 |
| Betacoronavirus S S2’ × M C-tail (`ncpr`) | 47–48 | +0.465 (`S`); +0.457 (`S2`); +0.483 (`N`) | Subg + $GC_3$: +0.553– + 0.634 | $q$ = 0.032–0.040 | `M`: lev 0.76 ($r_{\text{unf}} = +0.360$, $p = 0.011$) |
| Betacoronavirus S SD1/SD2 × N CTD (`glycan`) | 59–62 | +0.452 (`S`); +0.360 (`S2`) | Subg + $GC_3$: +0.469 / +0.379 | $q$ = 0.027 / 0.078 | `N,M` $\text{nz}_\nu < 10$ ($r_{\text{unf}} = +0.315, +0.256$, $p < 0.05$) |
| Betacoronavirus N CTD × M C-tail (`fcr`) | 59–60 | +0.431 (`S`); +0.343 (`S2`); +0.282 (`N`) | Subg + $GC_3$: +0.23 to −0.04 | $q = 0.040 \rightarrow 0.996$ | Attenuates on `M` ($r = +0.113$, $p = 0.39$) |
| Betacoronavirus S SD1/SD2 × M C-tail (`fcr`) | 59–60 | −0.413 (`S`); −0.292 (`S2`); −0.308 (`N`) | Subg + $GC_3$: −0.24 to −0.13 | $q = 0.043 \rightarrow 0.858$ | Attenuates on `M` ($r = -0.177$, $p = 0.17$) |
| Lentivirus *gag* CypA loop × *vif* | 80 | $r_{\text{PIC}} = +0.458$ (`log_len`) | $\text{jk}_{\text{min}} = 0.274$ | $q = 0.023$ | Spearman $\rho = +0.509$ ($p = 1.4 \times 10^{-6}$) |
| *Panel C: 3,000-tetrapod atlas (6,997 bubbles; 112,726 pairs across 1,236 genes)* $GC_3$ *& 1,000 gene-clustered bootstrap* | | | | | |
| Special (`GPC`) fraction | 21,819 (1,182g) | $\bar{r}_{\text{raw}} = +0.0354$ | $\bar{r}_{\text{GC3}} = +0.0127$ [+0.010, +0.016] | $p_{\text{cl}} = 4.9 \times 10^{-20}$ | Gene-mean +0.0176 ($p_{\text{gene}} = 5.2 \times 10^{-18}$) |
| Polar (`STNQ`) fraction | 23,243 (1,211g) | $\bar{r}_{\text{raw}} = +0.0256$ | $\bar{r}_{\text{GC3}} = +0.0089$ [+0.007, +0.011] | $p_{\text{cl}} = 4.3 \times 10^{-21}$ | Gene-mean +0.0134 ($p_{\text{gene}} = 4.5 \times 10^{-10}$) |
| Log bubble length (`log_len`) | 4,373 (671g) | $\bar{r}_{\text{raw}} = +0.0261$ | $\bar{r}_{\text{GC3}} = +0.0231$ [+0.018, +0.029] | $p_{\text{cl}} = 5.1 \times 10^{-16}$ | Gene-mean +0.0210 ($p_{\text{gene}} = 5.0 \times 10^{-6}$) |
| Aromatic (`FYW`) fraction | 7,227 (653g) | $\bar{r}_{\text{raw}} = +0.0070$ | $\bar{r}_{\text{GC3}} = +0.0020$ [−0.001, +0.005] | $p_{\text{cl}} = 0.215$ (NS) | Abolished under $GC_3$ & gene clustering ($p_{\text{gene}} = 0.74$) |
| Hydropathy / Charge frac. (`fcr`) | 23.2k/16.4k (1.2k/1.0k g) | +0.0045 / +0.0042 | +0.0036 / +0.0034 | 5.2e-6 / 3.7e-4 | Gene Wilcoxon $p_{\text{gene}}$ = 0.080 / 0.028 |
| Net charge (`ncpr`) | 16,443 (1,009g) | $\bar{r}_{\text{raw}} = -0.0039$ | $\bar{r}_{\text{GC3}} = -0.0047$ [−0.0068, −0.0028] | $p_{\text{cl}} = 3.80 \times 10^{-6}$ | Gene-mean −0.0064 ($p_{\text{gene}} = 3.63 \times 10^{-5}$, 582/1,009 neg.) |
| *Panel D: Exact phylogenetic negative-control audits across 3,000 tetrapod genes* | | | | | |
| Marine 2-way sign test (Cetacea + Pinnipedia) | 1,222 | 631 same vs. 591 opp. (51.6%) | 50.0% neutral binomial | $p = 0.132$ | Collapses to null (no systemic convergence) |
| Marine 3-way confirmation (Manatee) | 550 | 280 same vs. 270 opp. (50.9%) | 50.0% neutral binomial | $p = 0.351$ | Collapses to null under exact sign test |
| Endotherm AA20 convergence (Mam+Bird) | 3,517 | 293 beats phylogeny | 670 pseudo (Mam+Rep) | $p = 1.00$ | Avian branch length + Bernardi $GC_3$ |
| Endotherm `GPC` bias & CDS $GC_3$ | 293 | +251 vs. −42 (85.7% +) | $GC_3$: 0.546/0.509 vs. 0.479/0.462 | — | Tracks warm-blooded $GC_3$ isochore rise |
| *Panel E: Unsupervised six-axis scan for novel non-positional grammars (5,901 tetrapod bubbles across 1,757 genes; Fig. S8)* | | | | | |
| Polymer vs. stoichiometric scaling | 1,087 / 1,282 | $\beta_{\lvert Q \rvert} = 0.424$ vs. $\beta_{\text{VILM}} = 0.900$ | *MAP7* (−0.067), *MYT1L* (0.123) | 1.6e-15 / 3.2e-33 | *MAP7* APAPAS spacer buffers charged domain |
| $N \rightarrow C$ polarity dipoles (strict) | 367 loci | *ESF1* $z = -5.61$ (200 aa); *RUNX2* +4.75 | 100% Mam & Saur concordance | — | *ESF1* K-rich N → acidic C; *PHF14* $z = -4.44$ |
| Anchor-exit collar segregation | 2,222 / 2,038 | pLDDT $< 50$: Pro −0.069; FYW +0.060 | 4D neutral IDR flat ($p \geq 0.27$) | 2.3e-6 / 1.7e-3 | Strict outer-25% Pro 2.1e-6; K/R, VILM $p \leq$ 4.2e-3 |
| Chiral bigrams ($A \rightarrow B \neq B \rightarrow A$) | 5,517 / 3,638 | `FYW`→`KR` +14.8% (pLDDT $< 50$ +15.2%) | Whole CDS +5.7%; 4D neut. +0.12% | $Z$ = +12.1 / +9.6 | *NCOA5* `R`→`D` 219:1; *DDX42* `R`→`H` 190:0 |
| Hidden medium-range ($d$ = 3–8) | 373 loci | *YLPM1* lag-7 $z = 20.5$; *PTPN13* lag-4 12.1 | $\lvert z_{1,2} \rvert \leq 2.2$, obs $\geq 80$, 120 MC shuf | — | *CAPRIN2* lag-3 $z = 11.4$; all pLDDT $< 50$ |
| Lag-1 cross-class anti-clustering | 3,772 loci | `FYW`↔`DE` $\bar{z} = -0.236$; `VILM`↔`KR` −0.432 | Within-seq shuffle null | 3.5e-71 / 4.0e-32 | Self-clustering `DE`→`DE` +0.924 (3.7e-10) |

**Table S3**: Experiment 2 paired subtree-matched selection stratigraphy across 804 gene-clade cohorts (574 tetrapod orthologs).

*Panel A: Adversarial purification ladder (universal-core `GlobalFine` vs. clade-restricted `CladeLocalFine` on matched subtrees)*

| Filter rung | Core sites | Clade sites | $\omega_{\text{core}}$ | $\omega_{\text{clade}}$ | $\omega_{\text{clade}}/\omega_{\text{core}}$ | `MEME` $p \leq 0.05$ OR ($p$) | `FEL` pos. OR |
|---|---|---|---|---|---|---|---|
| Low-posterior control ($P_{\text{pos}} < 0.90$) | 31,523 | 16,932 | 0.308 | 0.391 | 1.27× | 1.40 ($6.0 \times 10^{-10}$) | 1.72 |
| All frame-verified sites | 422,328 | 45,267 | 0.115 | 0.360 | 3.13× | 3.16 ($1.9 \times 10^{-231}$) | 4.63 |
| Posterior $P_{\text{pos}} \geq 0.90$ | 390,805 | 28,335 | 0.099 | 0.336 | 3.41× | 3.12 ($4.1 \times 10^{-127}$) | 4.77 |
| Strict ($P_{\text{pos}} \geq 0.95$, occ. $\geq 0.80$) | 356,136 | 16,114 | 0.083 | 0.292 | 3.51× | 3.13 ($2.3 \times 10^{-65}$) | 4.69 |
| Strict + high complexity ($H \geq 2.5$, max $\leq 30\%$) | 315,192 | 9,347 | 0.076 | 0.321 | 4.21× | 3.21 ($9.5 \times 10^{-38}$) | 4.83 |
| Block interior + high complexity | 273,956 | 4,917 | 0.070 | 0.310 | 4.41× | 3.35 ($1.4 \times 10^{-20}$) | 5.23 |
| Zero-gap (100% occ.) interior + high complexity | 231,772 | 3,572 | 0.069 | 0.321 | 4.67× | 3.94 ($5.5 \times 10^{-20}$) | 6.41 |

*Panel B: Phylogenetic clade-age stratigraphy (strict sites; Spearman vs. age $\rho = -0.328$, $p = 1.32 \times 10^{-15}$, $n = 565$ pairs)*

| Clade stratum (approx. divergence age) | Core sites | Clade sites | $\omega_{\text{core}}$ | $\omega_{\text{clade}}$ | $\omega_{\text{clade}}/\omega_{\text{core}}$ | `MEME` $p \leq 0.05$ OR | `MEME` $p$ |
|---|---|---|---|---|---|---|---|
| Non-Mammalia (352 Mya) | 38,114 | 1,494 | 0.087 | 0.187 | 2.16× | 2.84 | $7.9 \times 10^{-7}$ |
| Amniota (319 Mya) | 5,920 | 240 | 0.037 | 0.126 | 3.38× | 6.05 | $1.1 \times 10^{-3}$ |
| Sauropsida (280 Mya) | 95,783 | 3,553 | 0.087 | 0.271 | 3.13× | 3.35 | $8.5 \times 10^{-19}$ |
| Mammalia / Theria (160–180 Mya) | 22,058 | 868 | 0.073 | 0.164 | 2.25× | 2.28 | $5.2 \times 10^{-3}$ |
| Eutheria / Placentals (99 Mya) | 125,384 | 6,773 | 0.088 | 0.291 | 3.32× | 3.00 | $3.8 \times 10^{-32}$ |
| Aves / Birds (98 Mya) | 36,873 | 1,362 | 0.067 | 0.293 | 4.39× | 4.72 | $1.2 \times 10^{-10}$ |
| Young mammalian orders (55–78 Mya) | 32,004 | 1,824 | 0.089 | 0.552 | 6.23× | 1.60 | 0.486 |

*Panel C: Collider-free 9-covariate logistic regression ($n = 372,250$ strict sites) and 100-gene `MAFFT` + `trimAl` fate audit*

| Selection endpoint / Global-aligner stratum | Units ($n$) | Adjusted OR / Intact | 95% CI / Contam. | Wald $z$ / Clipped | Clean kept | `MEME` hits (clean) | Summary |
|---|---|---|---|---|---|---|---|
| Logistic reg.: `MEME` episodic ($p \leq 0.05$) | 372,250 | aOR = 1.75 | [1.54, 1.99] | $z = +8.53$ | $p = 1.5 \times 10^{-17}$ | — | Robust to 9 covariates |
| Logistic reg.: `FEL` pervasive pos. ($p \leq 0.05$) | 372,250 | aOR = 3.11 | [2.53, 3.81] | $z = +10.84$ | $p = 2.1 \times 10^{-27}$ | — | Strong pervasive excess |
| Logistic reg.: `FEL` purifying ($p \leq 0.05$) | 372,250 | aOR = 0.355 | [0.337, 0.375] | $z = -38.07$ | $p < 10^{-300}$ | — | Deep purifying depletion |
| `MAFFT` + `trimAl`: Clade blocks ($P_{\text{pos}} \geq 0.90$) | 3,239 cols | 100.0% intact | 78.1% outgroup | 31.5% clipped | 6.7% (216) | 80 (3 clean = 3.8%) | Double bind erases 96.2% |
| `MAFFT` + `trimAl`: Eutheria / Aves / Cetart. | 938/354/75 | 100% intact | 92.9/79.9/29.3% | 25.8/40.7/98.7% | 67/71/53* | 30/9/0 total | Primates: 52.8% clipped |

*Clean intact columns prior to `trimAl` excision; in Cetartiodactyla, `trimAl` deletes 74 of 75 clade-restricted columns (98.7%) while clipping only 1.7% of universal cores.

**Table S4**: Experiment 3A unified codon-calibrated non-positional selection ruler ($\psi$), exact Hansen (1997) BM/OU1/OU2 fits, and distribution-free clade-permutation switch audits across 5,904 tetrapod bubbles (1,749 calibrated genes; median 195 4D sites, $\hat{\kappa} = 3.241$, 4D tree length 11.968).

*Panel A: Median non-positional selection ratio $\psi$ (% purified at $p \leq 0.05$) across homology regimes and sensitivity nulls*

| Biophysical axis | Universal core | Clade block | Bubble (`emp_root`) | Bubble (`eq_root`) | Null self-cal. | Paired $\rho$ (Core vs. B) | Bubble Wilcoxon $p$ |
|---|---|---|---|---|---|---|---|
| | ($n = 1,748$) | ($n = 371$) | ($n = 5,904$) | ($n = 5,904$) | ($n = 1,749$, FPR) | ($n = 5,902$) | ($\psi < 1$, `emp`) |
| Aromatic (`FYW`) | 0.000 (96.7%) | 0.081 (58.0%) | 0.145 (72.6%) | 0.107 (81.2%) | 0.918 (4.5%) | +0.298 | $< 10^{-300}$ |
| Net charge (`NCPR`) | 0.008 (96.3%) | 0.145 (72.0%) | 0.289 (69.1%) | 0.376 (57.2%) | 0.936 (5.1%) | +0.408 | $< 10^{-300}$ |
| Charge frac. (`FCR`) | 0.010 (96.3%) | 0.176 (71.2%) | 0.370 (64.8%) | 0.434 (56.1%) | 0.950 (5.5%) | +0.384 | $< 10^{-300}$ |
| Hydropathy (`KD`) | 0.020 (97.1%) | 0.260 (76.3%) | 0.434 (71.2%) | 0.425 (71.6%) | 0.957 (4.9%) | +0.322 | $< 10^{-300}$ |
| Special (`GPC`) | 0.009 (98.1%) | 0.316 (59.6%) | 0.641 (42.6%) | 0.641 (43.0%) | 0.945 (5.3%) | +0.183 | $3.4 \times 10^{-287}$ |
| Polar (`STNQ`) | 0.041 (96.0%) | 0.461 (52.0%) | 0.715 (39.4%) | 0.758 (35.1%) | 0.963 (4.2%) | +0.253 | $8.4 \times 10^{-223}$ |
| `PHYS6` JS drift | 0.056 (99.8%) | 0.345 (79.2%) | 0.671 (55.0%) | 0.702 (50.4%) | — | +0.173 | $< 10^{-300}$ |
| `AA20` JS drift | 0.135 (99.8%) | 0.440 (82.2%) | 0.756 (63.2%) | 0.775 (57.7%) | 1.000 (4.9%) | +0.267 | $< 10^{-300}$ |

*Panel B: Exact non-ultrametric Hansen (1997) BM vs. OU1 vs. OU2 audit (real bubbles vs. stationary & non-stationary $GC_3$ 4D nulls)*

| Axis | Real bubbles ($n$) | Real OU1 / Null | Real OU2 ($\geq 10$) | Stat. 4D OU2 | NS-4D $GC_3$ OU2 | Core OU2 ($\geq 10$) | Bubble / Core (vs. NS-4D) |
|---|---|---|---|---|---|---|---|
| Net charge (`NCPR`) | 5,765 | 34.9% / 33.4% | 15.3% | 1.48% | 1.52% | 11.5% ($n = 1,233$) | 1.33× (10.1×) |
| Charge frac. (`FCR`) | 5,661 | 29.7% / 35.9% | 15.7% | 1.48% | 1.54% | 10.6% ($n = 1,126$) | 1.48× (10.2×) |
| Hydropathy (`KD`) | 5,901 | 32.6% / 22.8% | 13.7% | 1.34% | 1.68% | 12.1% ($n = 1,626$) | 1.13× (8.2×) |
| Special (`GPC`) | 5,880 | 27.0% / 36.3% | 13.0% | 1.22% | 2.87% | 10.7% ($n = 1,124$) | 1.22× (4.5×) |

*Panel C: Distribution-free clade-permutation compression switch test ($\Delta L_{\text{KT}} < 0$, 500-perm `PHYS6` JS $p \leq 0.01$; Fig. 5D)*

| Clade split & lock threshold | Eligible bubbles | Bubble switches | Universal cores | Stat. 4D null | NS-4D $GC_3$ null | Bubble / Core | Bubble / NS-4D |
|---|---|---|---|---|---|---|---|
| Any split (lock $\geq 2.0$) | 5,867 | **27.44%** (1,610) | 2.23% (39/1,748) | 4.20% | 6.21% | **12.3**× | **4.4**× |
| Mammal vs. Sauropsid (lock $\geq 2.0$) | 5,496 | **23.27%** (1,279) | 1.89% (33/1,748) | 1.65% | 2.87% | **12.3**× | **8.1**× |
| Any split (lock $\geq 3.0$) | 5,867 | **16.60%** (974) | 1.60% (28/1,748) | 0.97% | 1.59% | **10.4**× | **10.4**× |
| Any split (lock $\geq 5.0$) | 5,867 | **6.99%** (410) | 1.14% (20/1,748) | 0.16% | 0.13% | **6.1**× | **55.0**× |

Note: OU1 ($\geq 4$) denotes fraction with $\Delta\text{AIC}_c(\text{BM} - \text{OU1}) \geq 4$; OU2 ($\geq 10$) denotes $\Delta\text{AIC}_c(\text{OU1} - \text{OU2}) \geq 10$ across Mammal/Placental splits. Null columns evaluate $R = 100$ replicates per calibrated gene ($n = 174,900$ trajectories) under empirical roots (`emp_root`) for stationary $Q_{\text{neutral}}$ (`Stat`) and non-stationary clade-fitted 4D $\hat{\pi}$ (`NS-4D`: Sauropsida $GC_3 = 0.451$, Marsupial/Monotreme 0.513, Placental 0.535; two-regime `NS_MamSaur_emp` yields 1.51%, 1.55%, 1.69%, 2.61%). Core OU2 (10.6%–12.1%) shows that empirical bubbles exceed universal cores modestly (1.13 × –1.48×) despite 4.5 × –10.2× excess over 4D forward nulls; flagship switches rely on double-locked criteria. For `FYW`, 18.0% of bubbles have $\sigma^2_{\text{obs}} = 0$ (median $\psi_{\text{FYW}} = 0.210$, 62.1% $\leq 0.30$ across 4,842 aromatic-containing loci).

**Table S5**: Forensically verified flagship genes across all four homology regimes (Experiments 1, 2, and 3A).

| Gene | Regime | Clade / Transition | Human locus (aa) | Verified quantitative signature | Functional / structural context |
|---|---|---|---|---|---|
| *LRRC41* | Clade-restricted | Eutheria ($n = 58$ valid CDS of 60) | 316–339 (51 strict) | $\omega = 0.282$ vs. 0.029 (9.7×; 8.9× strict); 4 `FEL+MEME` | Constitutive linker (60/60 euth, 0/31 out); `RVTRRS` inv. |
| *TGFB2* | Clade-restricted | Eutheria ($n = 58$) | 120–143 (Iso. B) | $\omega = 0.475$ vs. 0.024 (19.6×); 3 `MEME`, 2 `FEL` pos. | Spliced LAP exon 2B (`P61812-2`, C132/S133) |
| *HTRA2* | Clade-restricted | Eutheria ($n = 59$) | 1–18 (42 strict) | $\omega = 0.502$ vs. 0.048 (10.6×); `MEME` $p = 9.2 \times 10^{-5}$ | MTS leader upstream of PARL/AVPS core |
| *PJA2* | Clade-restricted | Eutheria ($n = 59$) | 128 strict codons | $\omega = 0.245$ vs. 0.053 (4.6×); 4 strict `MEME` hits | Absent in all 29 non-mammalian outgroups |
| *IRAG1* | Clade-restricted | Eutheria ($n = 56$) | 66 strict codons | $\omega = 0.573$ vs. 0.139 (4.1×); 3 all-site `MEME` hits | Absent in all 28 non-mammalian outgroups |
| *RMND1* | Clade-restricted | Aves ($n = 15$) | 50 strict codons | $\omega = 0.379$ vs. 0.062 (6.1×); 5 all-site `MEME` hits | Structured avian adaptive domain |
| *ADRA2A* | Comp. bubble | Tetrapods ($n = 80$) | 269–306 × 350–376 | $r_{\text{GC3}} = +0.767$ (`log_len`), $q = 1.1 \times 10^{-11}$, jk = 0.739 | ICL3 bubbles bracket GRK2 cassette; PKC S375 |
| *IRS1* | Comp. bubble | Tetrapods ($n = 80$) | 121–140 × 818–841 | $r_{\text{GC3}} = -0.560$ (`ncpr`), $q = 2.1 \times 10^{-4}$; $\psi_{\text{NCPR}} = 0.008$ | 700-aa PH–PTB / C-IDR charge homeostasis |
| *BAZ1A* | Comp. bubble | Tetrapods ($n = 84$) | 761–767 × 1286–1292 | $r_{\text{GC3}} = -0.586$ (`ncpr`), $q = 2.9 \times 10^{-5}$, jk = 0.489 | 525-aa chromatin-remodeler charge balance |
| *AFF4* | Comp. bubble | Tetrapods ($n = 76$) | 136–149 × 157–163 | $r_{\text{GC3}} = +0.707$ (`polar`), $q = 1.8 \times 10^{-8}$; $\psi_{\text{NCPR}} = 0.000$ | SEC condensate scaffold polar coupling |
| *GJD2* | Biophys. switch | Mammal vs. Sauropsid | 120–138 (19 vs. 4 aa) | $\text{JS}_{\text{P6}} = 0.331$, lock 215×; 53% Gly loop | Cx36 loop +1 aa after CaMKII domain (99–119) |
| *BCL11B* | Biophys. switch | Placental vs. Marsup. | 570–587 (18 vs. 4 aa) | $\text{JS}_{\text{P6}} = 0.387$, lock 105×; `SKSL` to G/V/P | Inter-ZF tract; Ub-K585 adjacent to SUMO2-K591 |
| *SMC5* | Biophys. switch | Placental vs. Marsup. | 842–860 (19 vs. 4 aa) | $\text{JS}_{\text{P6}} = 0.177$, lock 296×; $\psi_{\text{NCPR}} = 0.013$ | Loop in PDB 9LWL (+2 aa before SMC6 helix) |
| *CHRM4* | Biophys. switch | Mammal vs. Sauropsid | 277–288 (12 vs. 11 aa) | $\text{JS}_{\text{P6}} = 0.296$, lock 15.8×; Gln 21%→0%, Pro 2%→58% | ICL3 Pro-rich `PxxPxR` flip (+2 aa of Ser/Thr) |
| *CRAMP1* | Biophys. switch | Placental vs. Marsup. | 52–72 (19 vs. 20 aa) | $\text{JS}_{\text{P6}} = 0.221$, lock 21.9×; Asn 35%→0%, Gly 0%→21% | Isomeric Asn-to-Gly chromatin switch |
| *SFPQ* | Biophys. switch | Amniote vs. Amphibian | 12–274 (219 vs. 268 aa) | $\Delta L_{\text{KT}} = -58.0$ nats; Gln 24%→10%, Gly 8%→24% | Paraspeckle condensate Q-to-G switch |

### S6 Benchmark Validation, Scaling, and Structural-Boundary Audits

All alignment, scaling, and empirical flagship benchmarks were executed on a 128-core ARMv8 Neoverse Slurm cluster (256 GiB per node) using native builds of `SQUINT`, `MAFFT` v7.525 (*16*), `MUSCLE` v5.3 (*35*), `FAMSA` 2.5.2 (*36*), `PRANK` v.250331 (*37*), and `MACSE` v2.07 (*6*). Every worker timed child processes via kernel `wait4` accounting, recorded peak resident set size, enforced hard process-group timeouts, and verified exact agreement between linear-time core-pair scoring and brute-force pairwise summation at startup. Across 6,203 tool-cohort evaluations in Tracks 2 through 4, all runs completed with zero cluster errors and zero out-of-memory terminations. To test behavior where ancestral homology is known exactly, we first ran a 132-cohort parametric simulation sweep in `IQ-TREE` 2.4.0 `AliSim` (*38, 39*) across five eight-taxon regimes (three replicates per divergence point). These regimes span homogeneous amino-acid Poisson ($L = 220$), LG ($L = 220$), and Jukes–Cantor DNA ($L = 300$), a matched-rate structured fold (`LG+C60`, five 26-residue cores at rate 0.55 plus four loops at rate 1.65), and a balanced binary tree sweeping root divergence $\tau = 6b$ from 0.6 to 10.8 (Fig. S2). Table S6 and Figs. S3–S4 compile empirical coding and frameshift accuracy across 342 cohorts (Track 2A, including `BAliBASE`-derived coding benchmarks (*40*)), structural twilight calibration across 607 cohorts (Track 2B), multi-domain and dirty-cohort boundary audits across 140 cohorts (Track 4), and empirical vertebrate and `AlphaFold` flagship validations (*8, 13, 19*). Specifically, the 130-vertebrate frameshift selection benchmark (3,757 uncurated coding sequences: 75 general `XM_*`-dominated RefSeq tetrapod genes, 25 known mammalian antiviral arms-race positive controls, 15 Zoonomia `mam120`, and 15 `VGP` assemblies) runs identical `HyPhy` 3.0 `BUSTED`, `BUSTED-E` (explicit alignment-error-sink rate class), and `MEME` scans on raw `MAFFT` (`-auto`, frame-naïve codon-sliced) versus `SQUINT` codon archives (549 inline frameshifts repaired, retaining 99.4% core and 99.2% full taxa versus 66.3% under strict frame-filtering): `SQUINT` drops median `BUSTED-E` error-sink weight 20.4-fold ($0.00040 \rightarrow 0.00002$, paired Wilcoxon $p = 3.6 \times 10^{-10}$; all 100 tetrapod genes $0.00040 \rightarrow 0.00004$, $p = 2.9 \times 10^{-11}$), eliminates 100% ($63 \rightarrow 0$) of lineage-private `MEME` site artifacts, and lowers general-gene `BUSTED` ($p \leq 0.05$) calls from 53/73 (72.6%) to 30/75 (40.0%; 30.7% at $p \leq 0.01$), rescuing 27/53 (50.9%) false-positive genes via inline frameshift repair (*CREBBP* [6 FS: $p = 1.1 \times 10^{-46} \rightarrow 0.49$], *SHH*, *GAPDH*, *TP53*, *PAX6*) and `XM_*` overhang/bubble segregation (*MECP2* [0 FS: $3.2 \times 10^{-53} \rightarrow 0.50$] and *PCSK9* [0 FS: $4.7 \times 10^{-33} \rightarrow 0.44$]), while retaining 20/25 (80.0%) antiviral positive controls in `squint_core` and 21/25 (84.0%) in `squint_full` (of the five non-significant core controls, *DHX58* [0.25] and *TLR3* [0.051] were already non-significant in `MAFFT`, *NPC1* was a `MAFFT` error-sink artifact [`BUSTED-E` $p = 0.33$], *BST2* reaches $p = 0.028$ in `squint_full` and $p = 8.6 \times 10^{-8}$ in Chiroptera, and *RSAD2* is $p = 0.078$ with 11 `MEME` sites). Table S7 reports ultra-large scaling across 30 HomFam protein families (*7*) (up to 27,610 sequences), nine Greengenes 16S rRNA tiers (*41*) (up to 65,536 sequences under a 2,400-second timeout cap), five pan-serotype dengue virus genome tiers (up to 914 complete 10.7-kb genomes), and 128-core strong-scaling curves measured on exclusive non-oversubscribed compute nodes. Finally, Fig. S5 and Table S8 summarize targeted comparator, mechanistic-ablation, and hyperparameter-sensitivity audits executed on an isolated 32-core Apple Silicon workstation. These controls evaluate global `MAFFT` paired with `trimAl` (*16, 17*), phylogeny-aware `PRANK` (*37*), and `ClipKIT` (*42*) across 100 unbiased Experiment 2 genes, a 25-gene clade-stratified Experiment 2 subset, and HIV-1 Group M gp160, alongside an exact memoryless i.i.d. ablation of the repeat-aware local null $L_{\text{ind}}$ and 2- to 4-fold perturbations across all four non-derived prior and surrogate-assembly constant families. Table S9 compiles matched-background biological anatomy across all 3,000 atlas genes mapped 100% to UniProtKB Swiss-Prot, Human Protein Atlas, and human RefSeq exon structures. It also summarizes human population and clinical constraint across 3,493,407 gnomAD v4.1 exome variants, 717,724 ClinVar variants ($\geq 1$ star), and 34.0 million `AlphaMissense` substitutions in 2,986 GRCh38-verified human genes (192-stratum trinucleotide plus chrX MAPS calibration on 1,024,347 synonymous SNVs).

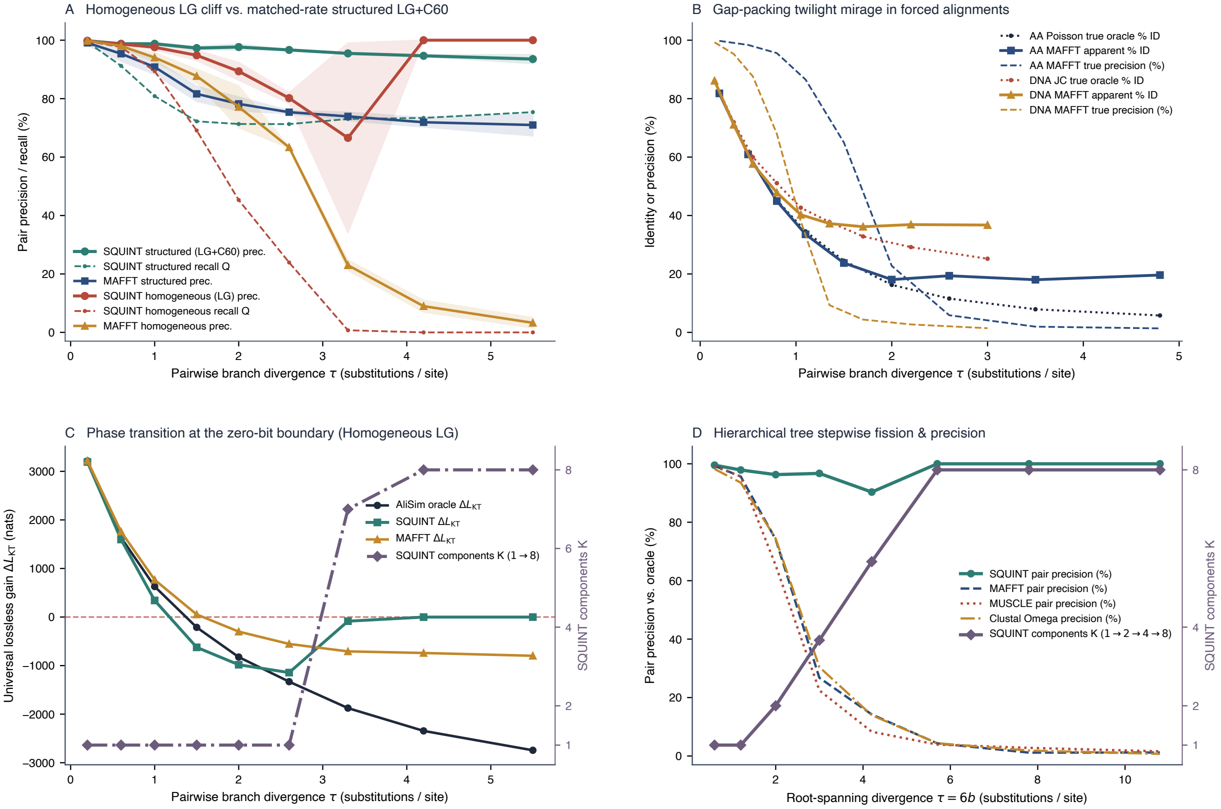


**Figure S2**: Known-truth parametric simulation sweep across mutational saturation (132 `IQ-TREE AliSim` eight-taxon cohorts across five generative models, mean ± SD over three replicates). (A) Homogeneous LG proteins cross a sharp information-theoretic saturation cliff ($\tau \approx 3.3$ to 4.2 substitutions per site) where `SQUINT` abstains while `MAFFT` collapses to 3.3% precision; under a matched-rate, matched-indel structured fold (`LG+C60`), `SQUINT` stays locked in one component at 93.5% precision at $\tau = 5.5$ versus 71.0% for `MAFFT`. (B) Gap-packing mirage: past saturation, `MAFFT` outputs 19.6% (AA) and 36.7% (DNA) apparent column identity even as true precision drops to 1.4%. (C) Universal lossless compression gain ($\Delta L_{\mathrm{KT}}$) versus `SQUINT` component count $K$; once $\Delta L \leq 0$, `SQUINT` undergoes clean phase fission from $K = 1$ to $K = 8$ unaligned singletons with zero false pairings. (D) Balanced eight-taxon tree showing stepwise scale fission ($K = 1 \rightarrow 2 \rightarrow 4 \rightarrow 8$) maintaining 90.3% to 99.5% precision and zero cross-root false pairings while standard aligners collapse below 2% precision.

#### S6.1 Empirical Runtime Complexity, Pre-Alignment Prediction, and Landmark Acceleration

To quantify empirical proteome-scale complexity and identify factors visible directly from unaligned FASTA inputs, we analyzed 19,923 homogeneous-ledger completed human-anchored mammalian codon cohorts ($N = 2$

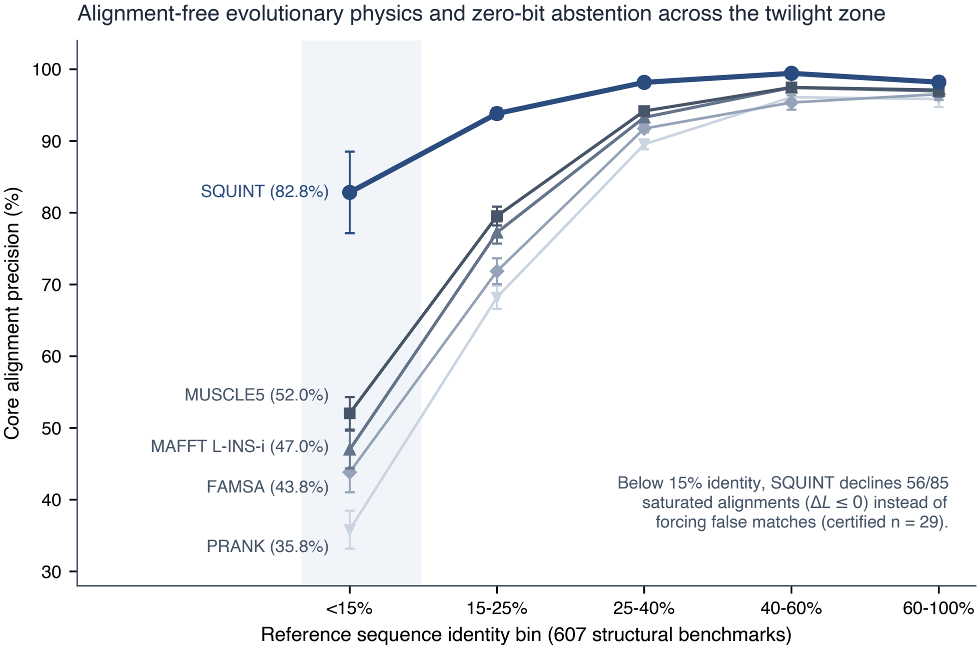


**Figure S3**: Core alignment precision across reference sequence-identity bins on 607 structural protein benchmarks (Track 2B, mean ± SE). Using alignment-free genetic-code and physicochemical rates with zero-bit abstention, `SQUINT` declines 56 of 85 saturated cohorts below 15% identity ($\Delta L \le 0$) and maintains 82.8% mean core precision on certified alignments ($n = 29$), compared with 35.8% to 52.0% for standard aligners.

**Table S6**: Alignment, frameshift, twilight-zone, multi-domain, dirty-cohort, and empirical flagship benchmarks (Tracks 2A, 2B, 4, and vertebrate/`AlphaFold` audits).

*Panel A: Track 2A coding and frameshift stress suite (342 cohorts: 141 `bali2dnaf`, 141 `bali2dna`, 30 `mam120`, 30 `vgp`)*

| Tool | Completed | Core Prec | Recall ($Q$) | F1 | Phase Conc. | Med. / Tot. Wall (s) | Frameshift and rejection audit |
| --- | --- | --- | --- | --- | --- | --- | --- |
| **`SQUINT` (codon)** | **342 / 342** | **99.05%** | 92.30% | 95.56% | **99.73%** | 1.70 / 1,822.8 | 93.6% FS seq TP, 0 FP (`bali2dnaf`) |
| `MACSE` v2.07 | 342 / 342 | 96.75% | **96.15%** | 96.45% | 98.92% | 22.17 / 18,949.7 | 100.0% FS seq TP, 0 FP (10.4× slower) |
| `MAFFT L-INS-i` | 342 / 342 | 97.28% | 95.91% | **96.59%** | 88.23% | **0.69 / 585.9** | 0% FS aware; 85.4% phase (`bali2dnaf`) |
| `MUSCLE5` | 342 / 342 | 96.52% | 95.54% | 96.03% | 88.06% | 1.49 / 3,560.2 | 0% FS aware; 85.5% phase (`bali2dnaf`) |
| `PRANK` (`-DNA`) | 340 / 342 | 95.12% | 91.68% | 93.36% | 79.00% | 40.67 / 38,605.0 | 2 timeouts; 74.5% phase (`bali2dnaf`) |
| `PRANK` (`-codon`) | 116 / 342 | 97.69% | 91.57% | 94.53% | 100.00% | 0.34 / 54,327.4 | 191 rejected (141 `bali2dnaf`), 35 TO |

*Panel B: Track 2B structural twilight-zone calibration (607 cohorts; pooled Core Prec / Recall $Q$, `SQUINT` cohort-mean Prec in parentheses)*

| Identity bin ($n$) | `SQUINT` Prec (mean) | `SQUINT` $Q$ / OA | Abstained | `MAFFT L-INS-i` | `MUSCLE5` | `FAMSA` 2 | `PRANK` (`-prot`)* |
| --- | --- | --- | --- | --- | --- | --- | --- |
| $<$ 15% (85) | **85.54%** (82.84%) | 2.71% / 74.34% | 56 / 85 | 49.13% / 23.84% | 54.57% / 27.39% | 44.62% / 23.49% | 36.45% / 14.22% |
| 15–20% (82) | **93.08%** (92.75%) | 12.27% / 68.85% | 28 / 82 | 73.84% / 53.83% | 74.08% / 54.17% | 65.88% / 46.47% | 62.03% / 33.57% |
| 20–30% (163) | **98.94%** (95.85%) | 60.81% / 56.72% | 7 / 163 | 95.51% / 88.53% | 95.54% / 88.93% | 94.16% / 85.45% | 83.76% / 60.01% |
| 30–40% (131) | **99.23%** (98.91%) | 59.84% / 59.24% | 2 / 131 | 96.80% / 93.06% | 96.95% / 92.69% | 96.34% / 91.37% | 93.15% / 81.57% |
| $\ge$ 40% (146) | **99.78%** (99.11%) | 66.59% / 61.52% | 0 / 146 | 97.08% / 92.71% | 96.95% / 91.87% | 94.89% / 88.74% | 95.39% / 84.77% |
| All cohorts (607) | **99.67%** (96.48%) | 65.05% / 61.08% | 93 / 607 | 96.87% / 92.33% | 96.79% / 91.61% | 94.94% / 88.72% | 93.52% / 80.44% |

*Panel C: Track 4 multi-domain (`BB40`/`BB50`), non-circular dirty cohorts (75), and empirical vertebrate/`AlphaFold` flagships*

| Suite / Flagship ($n$) | Primary metric | `SQUINT` | Baseline comparisons and key outcome |
| --- | --- | --- | --- |
| `bali3_BB40` (49 ext.) | Prec / $Q$ / OverAln | **99.28%** / 71.56% / **45.68%** | `MAFFT` L 97.67% (65.67% OA); `MUSCLE5` 97.74% (64.84%); `FAMSA` 96.88% (69.53%); `PRANK` 18/49 ok |
| `bali3_BB50` (16 ins.) | Prec / $Q$ / OverAln | **99.46%** / 58.92% / **58.89%** | `MAFFT` L 96.32% (75.06% OA); `MUSCLE5` 96.38% (74.73%); `FAMSA` 94.94% (77.56%); `PRANK` 6/16 ok |
| `Shuffle_AB_vs_BA` (20) | Cross-domain FDR | **0.036%** | `MAFFT` L 2.58%, E 2.67%; `MUSCLE5` 2.01%; `FAMSA` 8.93% (AA); `MACSE` 0.26% (8/10); `PRANK` 11.61% AA |
| `Chimeric_Fusion_Bridge` (20) | Pure X↔Y FDR | **0.091%** | `MAFFT` L 35.13%, E 34.80%; `MUSCLE5` 34.24%; `FAMSA` 34.93%; `MACSE` 37.68%; `PRANK` 31.05–31.96% |
| `Shotgun_Disjoint_Fragments` (20) | Disjoint-contig FDR | **1.22%** | `MAFFT` L 10.93%, E 14.34%; `MUSCLE5` 12.86%; `FAMSA` 28.13%; `MACSE` 1.33%; `PRANK` 34.23% AA / 3.74% DNA |
| `Tandem_Repeat_CNV` (15 AA) | Core Prec (repeat ratio $wr$) | **99.55%** ($wr = 0.79$) | `MAFFT` L 96.14% (1.53), E 97.33% (1.50); `MUSCLE5` 96.92% (1.56); `FAMSA` 96.53% (1.47); `PRANK` 91.89% |
| 130 vertebrate cohorts (3,757 seqs) | FS repair / Error-sink drop | **549** FS; 20.4× `BUSTED-E` drop | Retains 99.4%/99.2% taxa; rescues 27/53 general genes (*CREBBP*, *MECP2*, *PCSK9*); retains 20–21/25 (80–84%) arms races |
| 80 vertebrate families (43,153 aa) | Folded vs. IDR AUROC | **0.945** (median, $n = 73$) | vs. `MAFFT L-INS-i` 0.715, `MAFFT -auto` 0.715, `trimAl` 0.554; cuts `MEME` IDR hits 3.8× (765 → 199) |

*In Panel B, `PRANK` (`-prot`) completed 524/607 cohorts (83 timeouts); `OverAln (OA)` denotes the non-core pair fraction aligned outside reference structural cores (90.2%–94.4% for comparators below 15% ID, distinct from Panel A 100% – Core Prec in Table S7). In Panel C, $wr$ denotes repeat-copy expansion ratio relative to baseline homologous pairs ($wr > 1$ indicates cross-copy repeat over-merging; distinct from the 97.51% true-pair CNV recall in Table S8D), and “20.4× `BUSTED-E` drop” denotes the reduction in median `HyPhy-3 BUSTED-E` alignment-error-sink weight ($p = 3.6 \times 10^{-10}$).

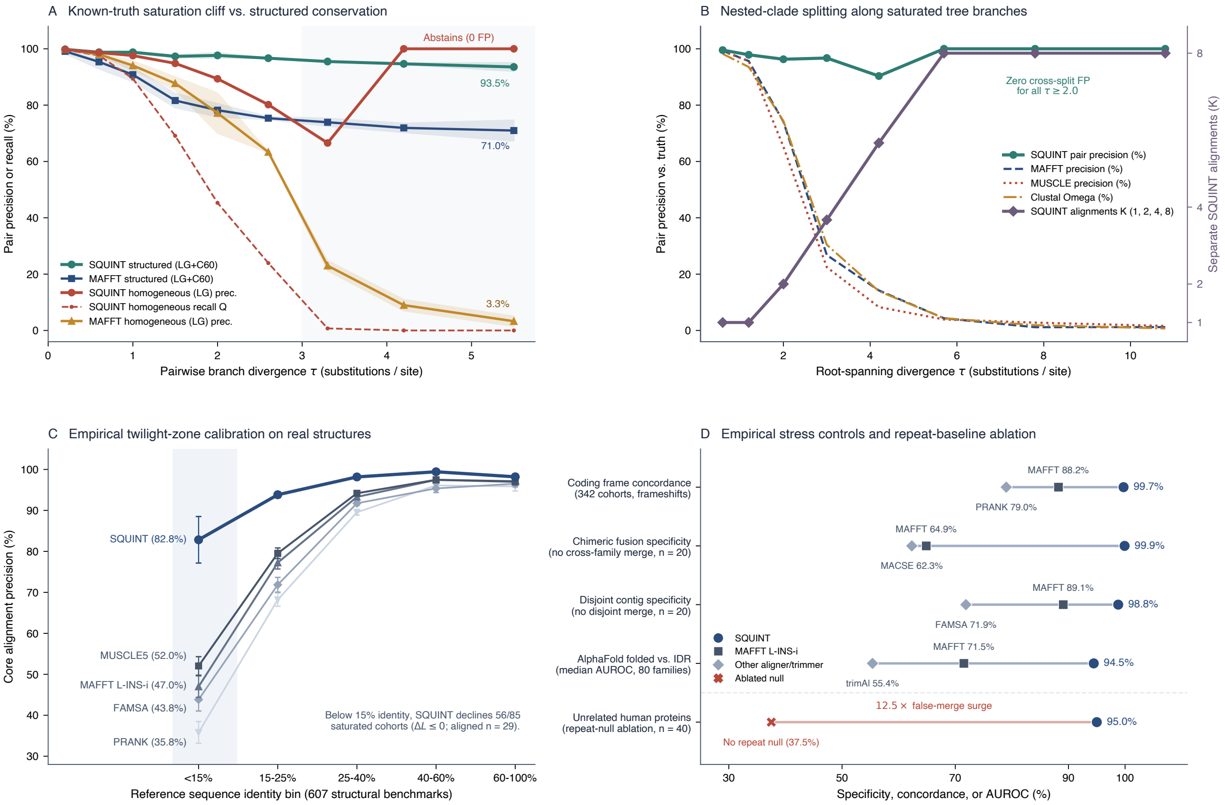


**Figure S4**: Unified validation of `SQUINT` across known-truth simulations, curated structural benchmarks, empirical stress controls, and repeat-baseline ablation (consolidating core curves from Figs. S2–S3 in Panels A–C alongside empirical controls in Panel D). (A) Forward-time `AliSim` divergence sweep comparing homogeneous LG proteins against a matched-rate structured fold model (`LG+C60`, mean ± SD across three replicates). Past mutational saturation ($\tau \geq 3.3$), `MAFFT` collapses to 3.3% precision on homogeneous LG while `SQUINT` abstains with zero false pairings; under `LG+C60`, `SQUINT` stays aligned at 93.5% precision at $\tau = 5.5$ versus 71.0% for `MAFFT`. (B) Eight-species nested-clade tree sweep showing `SQUINT` splitting cleanly along saturated internal branches ($K = 1, 2, 4, 8$ separate alignments, plum) while preserving 90.3% to 99.5% precision and zero cross-split false pairings. (C) Core alignment precision across reference sequence-identity bins on 607 structural benchmarks (mean ± SE); below 15% identity, `SQUINT` declines 56 of 85 saturated cohorts and maintains 82.8% precision versus 35.8% to 52.0% for standard aligners. (D) Unified empirical stress controls and repeat-baseline ablation across 342 coding-frameshift cohorts, chimeric fusions ($n = 20$), disjoint contigs ($n = 20$), 80 `AlphaFold` vertebrate families, and 40 unrelated human protein pairs.

**Table S7**: Ultra-large protein, 16S rRNA, and complete viral genome scaling plus 128-core strong-scaling parallelism on exclusive nodes (Track 3).

*Panel A: Ultra-large scaling across HomFam proteins (16 threads), Greengenes 16S rRNA (32 threads), and DENV1–4 genomes (32 threads)*

| Suite / Stratum | Tool | Completed | Core Prec / FDR | Recall ($Q$) / Phase | OverAln | Med. Wall (s) | Peak RSS and execution notes |
|---|---|---|---|---|---|---|---|
| HomFam all 30 | **`SQUINT`** | **30 / 30** | **98.13%** | 36.82% | **1.87%** | 44.69 | 45.2 GiB; handles Sec (`U`) |
| ($N$ = 1,068–27,610) | `FAMSA` 2 | 30 / 30 | 86.00% | **85.99%** | 14.00% | **1.09** | 0.7 GiB |
| | `MUSCLE5` (`-super5`) | 29 / 30 | 89.35% | 84.82% | 10.65% | 64.25 | 1.5 GiB; 1 timeout (`p450`) |
| | `MAFFT` (`-auto` / `parttree`) | 28 / 30 | 88.17 / 82.86% | 80.14 / 68.81% | 11.83 / 17.14% | 4.35 / 3.83 | 4.0 / 1.7 GiB; 2 errors (Sec `U`) |
| HomFam 10k–30k | **`SQUINT`** | **10 / 10** | **98.32%** | 32.13% | **1.68%** | 337.7 | 45.2 GiB (`adh` 21k: 99.76% Prec) |
| (10 largest families) | `FAMSA` 2 / `MUSCLE5` | 10 / 9 | 76.34 / 83.71% | 76.93 / 71.90% | 23.66 / 16.29% | 4.0 / 279.2 | 0.7 / 1.5 GiB (1 `MUSCLE5` TO) |
| | `MAFFT` (`-auto` / `parttree`) | 9 / 9 | 74.42 / 70.04% | 57.75 / 47.26% | 25.58 / 29.96% | 46.2 / 24.1 | 4.0 / 1.7 GiB (1 Sec `U` error) |
| Greengenes 16S rRNA | **`SQUINT`** | 7 / 9 | **99.83%** | 63.01% | **0.17%** | 226.1 | 47.2 GiB ($\leq$ 16,384); 2,400 s cap at 32k/65k |
| ($N$ = 256–65,536) | `MAFFT` (`-auto` / `parttree`) | **9 / 9** | 99.15 / 99.00% | 98.73 / 98.52% | 0.85 / 1.00% | **8.58** / 133.5 | 1.8 / 1.8 GiB (all 9 tiers ok) |
| | `MUSCLE5` (`-super5`) | 2 / 9 | 99.79% | 99.79% | 0.21% | $>$ 2,400 | 6.0 GiB; 7 timeouts ($N \geq$ 1,024) |
| DENV1–4 genomes | **`SQUINT`** | **5 / 5** | **0.117%** FDR | 99.81% phase | — | 60.75 | 19.1 GiB; 196.8 s at 914; `.hdb` 13.8 ms–3.63 s |
| ($N$ = 50–914, 10.7 kb) | `MAFFT` (`-auto`) | 5 / 5 | 0.133% FDR | 99.85% phase | — | **14.67** | 1.3 GiB (all 5 scales ok) |
| | `MAFFT` (`parttree`) / `MUSCLE5` | 3 / 2 | 0.070 / 0.055%* | 99.77 / 99.56% | — | 1,278 / $>$ 2,400 | Timeouts at $N \geq 500$ / $N \geq 250$ |

*Panel B: 128-core strong-scaling wall times (s) on exclusive compute nodes ($T = 1$ to $T = 128$ threads)*

| Workload | $T = 1$ | $T = 2$ | $T = 4$ | $T = 8$ | $T = 16$ | $T = 32$ | $T = 64$ | $T = 128$ | Speedup | Baseline scaling reference |
|---|---|---|---|---|---|---|---|---|---|---|
| `homfam_glob` (3,983 AA) | 225.59 | 117.98 | 62.45 | 34.48 | 20.81 | 13.92 | 10.87 | **9.89** | **22.8**× | `mafft_parttree`: 2.44→2.43 s (1.00×); `FAMSA`: 1.51→0.40 s |
| `gg16s_N8192` (8,192 DNA) | TO | TO | TO | 1,367.51 | 812.55 | 536.93 | 426.07 | **402.86** | **3.39**×[†] | `mafft_parttree`: 254.85→257.63 s (0.99× flat) |
| `denv_N250` (250 × 10.7 kb) | 1,223.92 | 630.77 | 325.30 | 174.12 | 98.26 | 60.96 | 44.87 | **39.22** | **31.2**× | `mafft_parttree`: 1,322.88→1,319.78 s (1.00× flat; 33.7× slower) |

*Mean cross-feature FDR over completed smaller DENV scales only ($N \leq 250$ / $N \leq 100$); `SQUINT` achieved the lowest FDR at every scale (99.54%–99.97% phase). In Panel A, `OverAln` equals 100% − Core Prec (false-positive core pair rate). [†]Speedup vs. $T = 8$ ($>$ 5.96× vs. 2,400 s cap).

*Panel C: Empirical complexity fits across 19,923 mammalian codon runs (16-thread homogeneous EPYC, $L_{\text{mean}} \geq 300$ nt)*

| Model / Stratum | Cohort ($n$) | $R^2$ / $R^2_{\text{CV}}$ | RMSE (ln s) | Med. Err | p90 Err | Fitted scaling law or parallel efficiency |
|---|---|---|---|---|---|---|
| Ledger size-only (`M1`) | 15,897 | 0.776 | 0.72 | 1.52× | 3.19× | $W_{16} \approx 1.21 \times 10^{-6}\, N^{0.616}\, L_{\text{max}}^{1.902}$ s |
| Ledger + shape + $f_N$ (`M2`) | 15,897 | 0.852 | 0.59 | 1.42× | 2.53× | $W_{16} \approx 1.18 \times 10^{-6}\, N^{0.664}\, L_{\text{mean}}^{1.763}\, (L_{\text{max}}/L_{\text{mean}})^{1.158}\, e^{1.14 f_N}$ s |
| 5-fold CV: size-only (`M1`) | 1,000 | 0.773 | 0.669 | 1.51× | 3.02× | Size baseline on unbiased stratified FASTA sample |
| 5-fold CV: + 9-mer infl. (`M3`) | 1,000 | 0.879 | 0.488 | 1.34× | 2.25× | $W_{16} \approx 1.38 \times 10^{-7}\, N^{0.713}\, L_{\text{mean}}^{1.848}\, (L_{\text{max}}/L_{\text{mean}})^{0.449}\, k_{\text{infl}}^{1.189}$ s |
| 5-fold CV: full pre-align (`M4`) | 1,000 | **0.899** | **0.446** | **1.30**× | **2.12**× | +CV$(L)$, $d_J$, $f_N$; ±1 SD: $\ln L$ +1.10, $\ln N$ +0.54, $\ln k_{\text{infl}}$ +0.31, $f_N$ +0.23 |
| Tier 1 / 2 / 3 parallel eff. | 17,935 / 1,899 / 89 | — | — | — | — | 86.0% (16T, 43.2 s) / 93.1% (16T, 793.0 s) / 93.4% (32T, 4,202 s) |

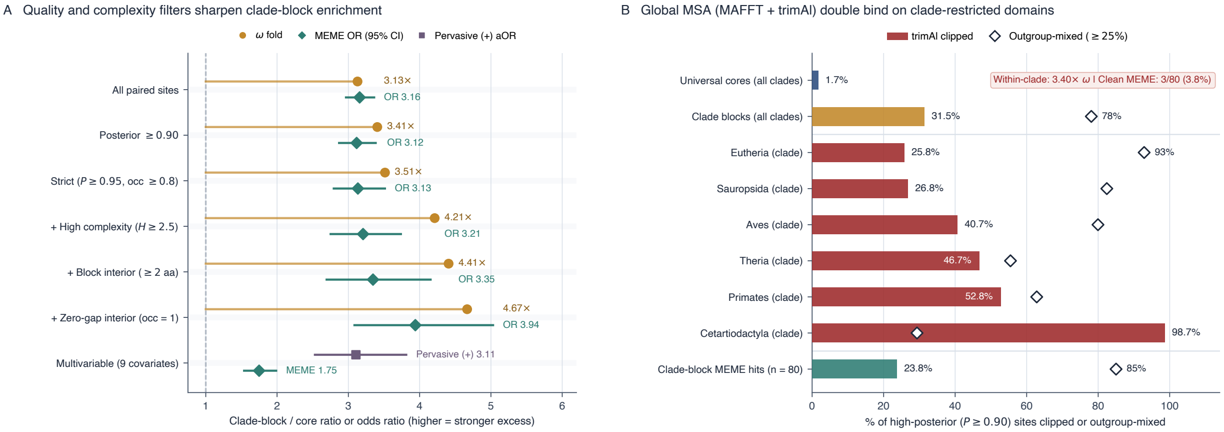


**Figure S5**: Sensitivity filter ladder and global alignment double bind on clade-restricted domains. (A) Progressive filtering from all paired sites to strict ($P \geq 0.95$, occupancy $\geq 0.80$), high-complexity ($H \geq 2.5$ bits), and zero-gap block interiors monotonically amplifies clade-restricted enrichment in $\omega$ (3.13- to 4.67-fold) and `MEME` episodic positive selection (odds ratio 3.16 to 3.94). Nine-covariate multivariable regression confirms the enrichment (pervasive `FEL` aOR = 3.11, episodic `MEME` aOR = 1.75; Table S3). (B) Global alignment (`MAFFT` paired with `trimAl`) audit across 100 unbiased tetrapod orthologs. Untrimmed `MAFFT` mixes non-homologous outgroups ($\geq 25\%$ occupancy) into 78.1% of clade-restricted columns (85% of `MEME` hits; 93% in eutherians), whereas `trimAl` (`-automated1`) spares universal cores (1.7% clipped) but deletes 31.5% of clade-restricted columns overall and 98.7% in cetartiodactyls, so only 3 of 80 (3.8%) adaptive sites survive cleanly.

to 880 species, median 855; mean unaligned length $L_{\text{mean}} = 9$ to 20,051 nt, median 1,174 nt; excluding 23 wider-thread Tier 3 reruns included in the 19,946 completed TOGA2 archives of Section S5.5 (*20*)) alongside 29 timeout or out-of-memory failures (Fig. S7 and Table S7 Panel C). Across 15,897 cohorts ($L_{\text{mean}} \geq 300$ nt) executed on homogeneous 16-thread EPYC nodes, wall-clock runtime stays low (median 52.0 s overall; 86.0% to 93.4% parallel efficiency from 16 to 32 threads) and obeys a tight sublinear-in-$N$, sub-quadratic-in-$L$ scaling law. On an unbiased 1,000-gene subsample benchmarked with 5-fold cross-validation, sequence count $N$ and maximum length $L_{\text{max}}$ alone explain 77.3% of log-runtime variance ($W_{16} \propto N^{0.616} L_{\text{max}}^{1.902}$, 90th-percentile error 3.02×), whereas adding fast $O(32L)$ pre-alignment sequence descriptors computed before any alignment begins raises $R^2_{\text{CV}}$ to **0.899** (RMSE = 0.446 log-seconds, median fold error 1.30×, 90th-percentile 2.12×). Specifically, 9-mer union inflation across 32 subsampled sequences ($k_{\text{infl}} = |\bigcup \text{9-mers}| / \overline{|\text{9-mers}_i|}$) alone lifts $R^2_{\text{CV}}$ from 0.773 to 0.879 (+0.31 log-seconds per SD in the full model, alongside +0.23 per SD for ambiguous-`N` sequence fraction $f_N$, +0.11 for length $\text{CV}(L)$, and +0.11 for mean 9-mer Jaccard distance $d_J$, with GC fraction and internal repeat fraction negligible at −0.02). Once $L_{\text{mean}}$, $\text{CV}(L)$, and divergence are included, the $L_{\text{max}}/L_{\text{mean}}$ outlier ratio drops out (−0.07 coefficient): cohort cost is driven by typical sequence length rather than single long splice isoforms. This pre-alignment signature cleanly explains extreme runtime outliers—such as *NLRP1* ($L_{\text{mean}} = 3.75$ kb, $k_{\text{infl}} = 13.0$, timing out at 1,800 s where typical 3.75-kb genes finish in $\sim 4$ min) and *PKD1L1* ($k_{\text{infl}} = 24.9$)—while ultralong diverged loci above 22 kb (*DST*, *SYNE1*, *OBSCN*, *MUC16*, and 108-kb *TTN*) hit 240 GiB dynamic-programming memory ceilings whereas *CCDC168* and *SYNE2* complete cleanly in 5,822 and 7,730 s on 64 threads.

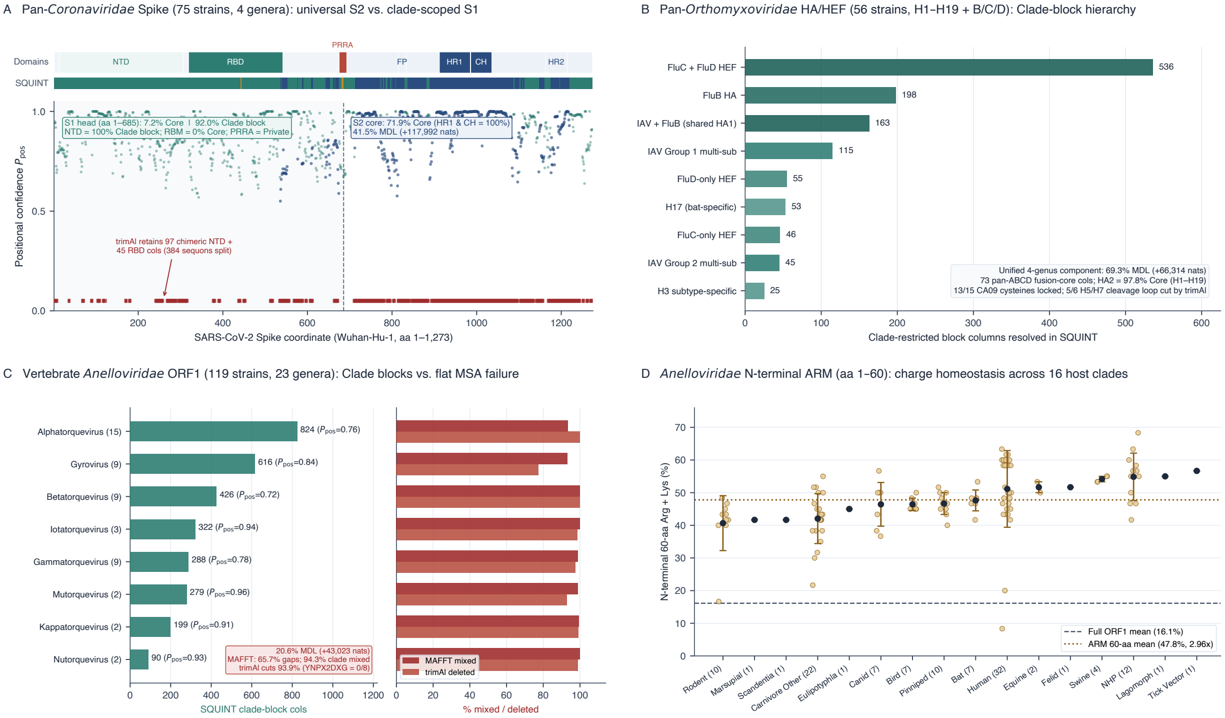


**Figure S6**: Cross-genus and family-wide viral multi-scale homology dissection across *Coronaviridae*, *Orthomyxoviridae*, and *Anelloviridae*. (A) Pan-*Coronaviridae* spike proteins ($n = 75$ strains across all four genera, 41.5% MDL compression gain) mapped onto SARS-CoV-2 Wuhan-Hu-1 (`YP_009724390.1`). `SQUINT` positional confidence ($P_{\text{pos}}$) locks the universal S2 fusion machinery (71.9% universal core; 100% of HR1 and central helix) while keeping 100% of NTD and 96.9% of RBD genus-scoped and isolating the `PRRA` furin insert cleanly; `trimAl` retains 97 chimeric NTD and 45 RBD columns while `MAFFT` shatters 384 of 2,163 glycosylation sequons. (B) Pan-*Orthomyxoviridae* hemagglutinins ($n = 56$ strains spanning influenza A subtypes `H1` through `H19` alongside influenza B, C, and D, 69.3% MDL gain). Universal anchors lock 73 pan-genus core positions and 97.8% of the `HA2` stalk across `H1`–`H19` while separating influenza C/D 9-O-acetylesterase (536 clade-restricted columns) and `H5`/`H7` polybasic cleavage loops (5 of 6 residues deleted by `trimAl`). (C) Vertebrate *Anelloviridae* ORF1 capsids ($n = 119$ strains across 23 genera, 20.6% MDL gain). Left: genus-scoped clade-restricted capsid columns resolved in `SQUINT` ($8,449$ total). Right: `MAFFT` mixes foreign genera into 94.3% of clade-restricted columns while `trimAl` deletes 93.9% of columns overall, including all eight sites of canonical `YNPX2DXG`. (D) N-terminal arginine-rich DNA-packaging arm charge homeostasis (47.8% ± 9.3% arginine plus lysine, 2.96-fold above full ORF1) preserved across 16 vertebrate host clades despite zero positional alignment.

Mechanistically, the sharp split between $N^{0.71}$ taxon scaling and $L_{\text{mean}}^{1.85}$ length scaling reflects how `SQUINT`'s two-stage architecture allocates exact path integration. Across closely related taxa, sparse $k$-mer neighbor graphs and linear-time high-identity follower grafting prevent quadratic $O(N^2)$ pair blowup at $N \approx 850$, leaving tree assembly sublinear in $N$ ($N^{0.66}$ to $N^{0.73}$, steepest at $N^{0.85}$ below $N = 700$). Along sequence length $L$, however, shared 9-mer anchors partition conserved regions into narrow corridors, whereas sequence divergence ($k_{\text{infl}}$) and missing-data fragments ($f_N$) erode those anchors so Forward–Backward path integration must widen toward full $O(L^2)$ dynamic programming over long unaligned spans (matching the empirical exponent climbing from 1.51 at smaller $N$ to 1.87 above 3 kb). Conserved 1,200-nt 850-taxon cohorts therefore finish in $\sim 16$ s at 16 threads versus $\sim 34$ s for typical cohorts and $\sim 102$ s for diverged cohorts, rising to 22–147 min at 15 kb.

Breaking the remaining bottlenecks on $N > 10^4$ cohorts (such as 32k–65k 16S rRNA datasets) and $> 20$ kb multi-domain genes motivates subquadratic landmark acceleration along both axes, although conditional Minimum Description Length scoring imposes strict structural requirements that prevent naive metric shortcuts. Along the taxon axis, evaluating conditional code lengths against $M \ll N$ phylogenetic medoids or representative landmarks reduces $O(N^2)$ neighbor discovery to $O(NM)$ and accelerates multi-sequence assembly. However, directional conditional MDL gains $\Delta L_{\text{dir}}(X \to Y) = L_0(Y) - \left[L_{\text{hom}}(X \to Y) - L_0(X)\right]$ (prior to the pairwise symmetrization in Eq. (S9)) are asymmetric and non-metric—violating both symmetry and the triangle inequality because each sequence carries its own causal local baseline $L_0$—so aggressive triangle-inequality landmark pruning risks false abstention across deeply diverged sub-clades; landmarks therefore must act strictly as candidate-edge proposals while every retained component edge and $\Delta L = 0$ stopping boundary remains certified by exact conditional coding. Along the sequence-length axis, recursive landmark anchor chaining offers a more direct route around the $O(L^2)$ Forward–Backward ceiling on giants such as *TTN* and *MUC16*: pinning high-confidence k-mer landmarks splits an alignment into shorter independent windows while preserving Kraft tightness by adding exact universal prefix codes for inter-landmark coordinate offsets, paired with linear-memory checkpointed Forward–Backward sweeps across any remaining unanchored bubble.

**Table S8**: Targeted comparator (`PRANK`, `MAFFT L-INS-i`, `ClipKIT`), repeat-aware null ablation, and hyperparameter sensitivity controls.

*Panel A: Exp 2 clade-stratified subset ($N = 25$ tetrapod genes, 91 taxa/gene; 708 high-posterior clade-restricted cols, 16 MEME hits)*

| Pipeline | Completed | Med. Wall | Outgroup Contam. | Trimmer Excised | Net Clean Clade Cols | Clean MEME ($p \le 0.05$) |
|---|---|---|---|---|---|---|
| MAFFT -auto / L-INS-i* + trimAl | 25 / 25 | 39.5 / 64.9 s | 73.7% (522/708) | 31.8% (225/708) | 12.0% (85/708) | 6.25% (1/16) |
| MAFFT -auto / L-INS-i* + ClipKIT | 25 / 25 | 39.5 / 64.9 s | 73.7% (522/708) | 0.0% (0/708) | 26.3% (186/708) | 12.50% (2/16) |
| PRANK -protein / -codon (default, 180 s cap) | 0 / 25 | > 180 s | — | — | — | 25 / 25 timeouts |
| PRANK -protein -t=<tree> -once + trimAl[†] | 8 / 25 | 266–376 s | 55.4% (118/213) | 28.2% (60/213) | 18.3% (39/213) | 0.0% (0/4; 4/4 contam.) |
| PRANK -protein -t=<tree> -once + ClipKIT[†] | 8 / 25 | 266–376 s | 55.4% (118/213) | 0.5% (1/213) | 44.1% (94/213) | 0.0% (0/4; 4/4 contam.) |

*Panel B: HIV-1 Group M gp160 ($N = 34$ LANL subtypes + HXB2; 345 hypervariable N-X-S/T sequons across V1/V2-hv/V4/V5)*

| Aligner / Mode | Wall Time | Total Cols | 18 Disulfide Cys | Pooled HV Shatter | Const. Shatter | ClipKIT / trimAl HV Kept |
|---|---|---|---|---|---|---|
| **SQUINT** (prot 8t / codon 8t) | **4.2 s** / 40.7 s | anchored | **18 / 18** | **0.0% (0/345)** | **0.0%** | Isolated bubbles |
| MAFFT L-INS-i (= -auto) | 3.4 s | 942 | 15 / 18 | 27.5% (95/345) | 2.1% | 100.0% / 76.5% HXB2 |
| PRANK -protein -once / +F -once | 475 / 482 s | 1,118 / 1,209 | 15 / 18 | 58.8% / 64.5% | 5.8% / 7.3% | 100–94% / 95–81% HXB2 |
| PRANK (default 5-iter prot / +F / codon) | > 600 / > 300 s | timeout | — | (53.9% partial) | (8.6% partial) | 3 / 3 timeouts |

*Panel C: Repeat-aware local null ($L_{\text{ind}}$) ablation (Full SQUINT vs. memoryless i.i.d. background $\pi_0$)*

| Audit cohort | Full SQUINT | i.i.d. Ablated | Ratio / Delta | Mechanistic interpretation |
|---|---|---|---|---|
| 40 non-homologous human protein pairs | **5.0%** (2/40; 6.2 nats) | 62.5% (25/40; 286.8) | **12.5× FPR / 46.3× gain** | Repeat-aware $L_{\text{ind}}$ blocks cross-family false merges |
| 80 human vs. reversed protein decoys | **33.8%** (27/80; 164.5) | 73.8% (59/80; 1,789) | **2.2× FPR / 10.9× gain** | FUS decoy flips 0.0→107.3 nats; BRD4 0.0→101.4 |
| FUS (000_FUS) QGSY Core / cohort gain | **81.8%** / 28,617 nats | 89.7% / 36,089 nats | +7.9 pp / +26.1% | i.i.d. null inflates fish-mammal QGSY over-alignment |
| 80 vertebrate families AlphaFold AUROC | 0.9446 | 0.9458 | Wilcoxon $p = 0.90$ | Within-family boundaries driven by kernel + FB sum |

*Panel D: Targeted hyperparameter sensitivity sweep (2×–4× perturbations across 4 heuristic families; 8/8 SHA-256 baseline check)*

| Constant family (sweep range) | struct30 Prec | struct30 $Q$ | FUS AUROC (Cores) | gp160 Core / Cys | gp160 V3 Core | Specific ground-truth control |
|---|---|---|---|---|---|---|
| Production defaults | **0.9621** | **0.3639** | **0.9918** (100%) | **99.85%** / 18/18 | **98.22%** | Tandem CNV recall **97.51%**; 0/229 FS FP |
| Niche temp (0.75–1.33×) & turn (0.15–0.60) | 0.9279–0.9914 | 0.3089–0.3941 | 0.9914–0.9919 (100%) | 99.67–99.87% / 18/18 | 98.05–98.65% | Smooth monotonic Pareto knee at default |
| Repeat attenuation $\alpha_{\text{rep}} \in [0.00, 0.95]$ | 0.9602–0.9621 | 0.3607–0.3639 | 0.9909–0.9921 (100%) | 99.84–99.86% / 18/18 | 98.22–98.65% | CNV recall peaks at $\alpha = 0.78$ (97.5% vs. 93.5%) |
| Surrogate weights (±2× gap/jump; $d$: 0.25–0.70) | 0.9586–0.9622 | 0.3374–0.3679 | 0.9918 (100%) | 99.85–99.86% / 18/18 | 98.22–98.39% | Negligible shift ($\Delta\text{Prec} \le 0.0035$) |
| Frameshift prior/margin (4, 1)–(8, 3) nats | Clean bali2dna ($n = 20$, 229 seqs): 0/229 FP (0.00%), phase 1.0000 | | | Frameshifted bali2dnaf ($n = 20$): 95–100% TP, 0 extra FP, phase 0.9963 | | |

*Because $N = 91 < 200$, MAFFT -auto dispatches to byte-identical L-INS-i on 25/25 genes. [†]Eight shortest genes (565–846 aa; 213 strict clade-restricted cols, 4 MEME hits) finishing in 1-pass guided mode. In Panel C, SQUINT already uses identical matched geometric priors $L_{\text{geo}}(L; \mu_0 = 350)$ in both $L_{\text{ind}}$ and $L_{\text{hom}}$ (PreparedSeq), canceling length priors identically; matching both identically to Elias–Rissanen $L_{\mathbb{N}}$ yields bit-for-bit identical decoy merges (27/80 = 33.75%, 164.55 nats; 2/40 = 5.0%, 6.18 nats) and struct30 accuracy (Prec = 0.9629, $Q = 0.3746$), confirming that the 33.8% reversed-decoy rate reflects authentic palindromic repeats in $X$ versus rev($X$) (still cutting decoy FPR 2.2× and gain 10.9× vs. i.i.d.). By contrast, an asymmetric mismatch ($L_{\mathbb{N}}$ in $L_{\text{ind}}$ vs. $L_{\text{geo}}$ in $L_{\text{hom}}$) inflates reversed decoys to 70.0% (56/80) and unrelated pairs to 55.0% (22/40; struct30 Prec = 0.9133), whereas the reverse mismatch ($L_{\text{geo}}$ vs. $L_{\mathbb{N}}$) lowers reversed decoys to 16.25% (13/80) while raising structural cohort abstentions from 9/30 to 12/30.

**Table S9**: Matched-background biological anatomy (3,000 atlas genes) and human population/clinical genetics (gnomAD v4.1, ClinVar, `AlphaMissense` across 2,986 GRCh38-verified genes).

*Panel A: Clade-restricted exon/structural anatomy (352 human-present cohorts) and length/disorder/bubble-controlled pathway enrichments*

| Stratum / Biological Class | Units ($n$) | $\omega_{\text{clade}}/\omega_{\text{core}}$ or aOR | Wilcoxon / $p_{\text{adj}}$ | FDR $q$ / MEME OR | Control / Background | Key verified signature |
|---|---|---|---|---|---|---|
| Constitutive coding exons (all NP_) | 233 (5,443 sites) | **3.88×** | $2.54 \times 10^{-38}$ | MEME OR 2.88 | Paired universal core | 66.2% of cohorts; folded domains 4.56× |
| Alt-spliced NP_-variable exons | 111 (2,703 sites) | 6.25× | $1.25 \times 10^{-17}$ | MEME OR 3.19 | Paired universal core | 31.5% of cohorts (e.g., *TGFB2* exon 2B) |
| Clade-restricted: Voltage-gated ion channels | 574 vs. 3,000 | **aOR = 3.67** | $5.3 \times 10^{-4}$ | $q = 0.0084$ | Len + disorder ctrl | HPA Testis 2.62×, Immune 1.84× (MEME+ 2.28×) |
| Clade-restricted: Housekeeping proteins | 574 vs. 3,000 | **aOR = 0.66** | $2.2 \times 10^{-5}$ | $q = 0.00035$ | Len + disorder ctrl | Strongly depleted (MEME+ aOR = 0.58) |
| Comp. bubbles: Nuclear vs. Mito | 2,559 vs. 127 | $\phi_{\text{FYW}}$ 0.085 vs. 0.299 | $2.7 \times 10^{-4}$ | KW $6.7 \times 10^{-47}$ | Gene-clustered OLS | Nuclear NCPR 0.221 vs. Mito 0.572; PM GPC 0.574 |
| Biophys. switches (Mam.): Brain / CNS (HPA) | 399 vs. 1,878 | **aOR = 1.90** | $3.8 \times 10^{-4}$ | $q = 0.0057$ | Len + dis + bubbles | Synapse aOR = 1.52 ($q = 0.034$); cell cycle 0.28 |
| Biophys. switches (Plac.): Pol II TF / Immune | 376 / 713 genes | **aOR = 2.30 / 2.16** | 9.0e-5 / 7.8e-4 | $q = 0.0067$ / 0.0071 | Len + dis + bubbles | Per-bubble TF 1.64 ($p$ = 6.4e-6); Immune 1.55 |

*Panel B: Human gnomAD v4.1 (3.49M variants; clean non-LCR/SegDup, AN $\ge 10^6$ + raw MAPS), ClinVar ($\ge 1$ star, 718k), and **AlphaMissense** (34.0M)*

| Homology Regime / Stratum | Human AA | Mean AM (% Path) | Clean / Raw $n$ | Clean MAPS [95% CI] (Raw) | LCR/SD % | ClinVar Mis P/B (In-frame P/B) |
|---|---|---|---|---|---|---|
| Universal core strict (occ $\ge$ 80%, $P \ge 0.95$) | 1,741,073 | 0.581 (38.6%) | 1.74M / 1.78M | **+0.0598** [0.058, 0.061] (+0.0600) | 1.70% | **12,933 / 18,548** (41.1%; indel 89.6%) |
| Clade-restricted Mam. ($\omega_{\text{clade}} < 0.2$) | 2,908 | 0.183 (3.2%) | 4,042 / 4,328 | **+0.0268** [0.014, 0.040] (+0.0287) | 2.01% | 2 / 76 (40/292 all coding; $p = 0.032$ vs. $\omega > 0.5$) |
| Clade-restricted Mam. (all; $\omega > 0.5$) | 18,427 | 0.157 (1.6%) | 22,836 / 24,008 | **+0.0115** [0.004, 0.019] (+0.0135) | 2.51% | 7 / 392 (310 coding P/LP; 21/21 MAFFT contam.) |
| Anchored bubbles (strictly unaligned in 450 Myr) | 58,291 | 0.151 (1.7%) | 70,838 / 75,947 | **+0.0092** [0.005, 0.014] (+0.0107) | 5.28% | 11 / 1,950 (0.56%; zero core/clade overlap) |
| Anchored bubbles (all compositional/neutral) | 160,859 | 0.164 (2.3%) | 197,259 / 206,683 | **+0.0141** [0.012, 0.017] (+0.0150) | 3.65% | 55 / 4,541 (1.2%; MH OR 29.1 vs. Core; indel 18.6%) |
| Biophys. switches (double-locked Mam/Plac) | 14,704 | 0.186 (3.7%) | 18,191 / 19,997 | **+0.0152** [0.007, 0.023] (+0.0164) | 6.72% | 5 / 337 (*BCL11B* +0.123, *SMC5* +0.092, *GJD2* +0.056) |
| Synonymous / Nonsense sanity check | 2,116,610 | — | 997k / 64.1k clean | −0.0000 / +0.1719 (clean) | — | 192-stratum trinuc + chrX exact calibration |

*Panel C: Charge-disrupting vs. neutral mutations inside charge-purified ($\phi_{\text{NCPR}} \le 0.30$) vs. neutral ($\phi_{\text{NCPR}} > 0.70$) bubbles (clean non-LCR/SegDup, AN $\ge 10^6$)*

| Mutation class & cohort | Purified MAPS ($n$) | Neutral Ctrl MAPS ($n$) | Interaction OR | $p$ / $p_{\text{cluster}}$ | ClinVar P/B (OR, $p$) | **AlphaMissense-benign** (< 0.34) check |
|---|---|---|---|---|---|---|
| Tetrapod $\lvert\Delta q\rvert = 2$ (charge-reversing, all) | +0.0206 (1,047) | −0.0157 (1,749)[†] | 1.187 (raw 1.224) | 0.046 / 0.064 | 0 / 15 | Raw $p_{\text{cl}} = 0.027$; clean ctrl 95% CI [−0.040, +0.007] |
| Tetrapod $\lvert\Delta q\rvert \ge 1$ (charge-altering, non-CpG) | +0.0098 (10,673) | −0.0014 (13,600) | **1.062** (raw 1.078) | 0.060 / 0.065 | **7 / 174 vs. 4 / 556*** | **AM** < 0.34: **OR 1.072** ($p = 0.037$, $p_{\text{cl}} = 0.044$) |
| Tetrapod charge-loss (K/R/D/E→0, non-CpG) | **+0.0199** (3,756) | +0.0016 (5,928) | **1.094** (raw 1.113) | 0.051 / 0.066 | (**OR 5.59**, $p = 0.0062$)* | **AM** < 0.34: **+0.0182 vs.** −0.0038, **OR 1.105** ($p_{\text{cl}} = 0.050$) |
| 19,846-gene TOGA2 non-core bubbles ($\lvert\Delta q\rvert \ge 1$) | **+0.0457** (513, AM< 0.34) | −0.0064 (2,658) | **1.242** (loss **1.325**) | 0.0074 / **0.0175** | **36 / 775 vs. 25 / 1,517** | **ClinVar OR = 2.82** ($p$ = 9.5e-5); AM< 0.34 loss **3.66×** (4.5e-6) |
| Tetrapod aromatic-loss ($\phi_{\text{FYW}} \le 0.30$, all) | +0.0005 (897) | +0.0023 (713) | 1.014 | 0.90 / 0.90 (NS) | 0 / 19 (NS) | 68.2% of $\phi_{\text{FYW}} \le 0.30$ bubbles lack FYW |

*Complete 11-variant tetrapod $\phi_{\text{NCPR}} \le 0.30$ ClinVar P/LP ledger: $|\Delta q| \ge 1$ (7/181 = 3.87% across 6 genes: *CLCN1* E724A [AM 0.102], *COL17A1* R1303Q [0.081] & G1274E [0.928], *KMT2A* G47R [0.620], *PKD1* G3585R [0.188], *SLC16A2* R297S [0.137], *VWF* R1399C [0.371]) vs. $\Delta q = 0$ (4/560 = 0.71% across 4 genes: *CLCN1* E724D [0.105], *MLH1* Q701H [0.088], *PKD1* A71P [0.278], *VWF* Q1402P [0.276]); Fisher OR = 5.59 ($p = 0.0062$), within-gene Mantel–Haenszel OR = 7.10 (exact conditional $p = 0.043$; AM < 0.34: 4/170 vs. 3/552, OR = 4.41, MH OR = 6.81). Whole-proteome TOGA2 charge-conserved non-core bubbles (110,416 aa): $|\Delta q| \ge 1$ 36/811 (4.44%, 17 genes) vs. $\Delta q = 0$ 25/1,542 (1.62%, 10 genes), OR = 2.82 ($p = 9.5 \times 10^{-5}$; charge-loss 22/409 = 5.38%, OR = 3.45, $p = 6.8 \times 10^{-5}$; AM < 0.34 disordered bubble charge-loss 26/758 [3.43%] vs. 29/3,019 [0.96%], OR = 3.66, $p = 4.5 \times 10^{-6}$, MH OR = 2.54, $p = 0.022$). [†]Clean filter removes 160 LCR/SegDup/low-AN SNVs from $|\Delta q| = 2$ neutral controls.

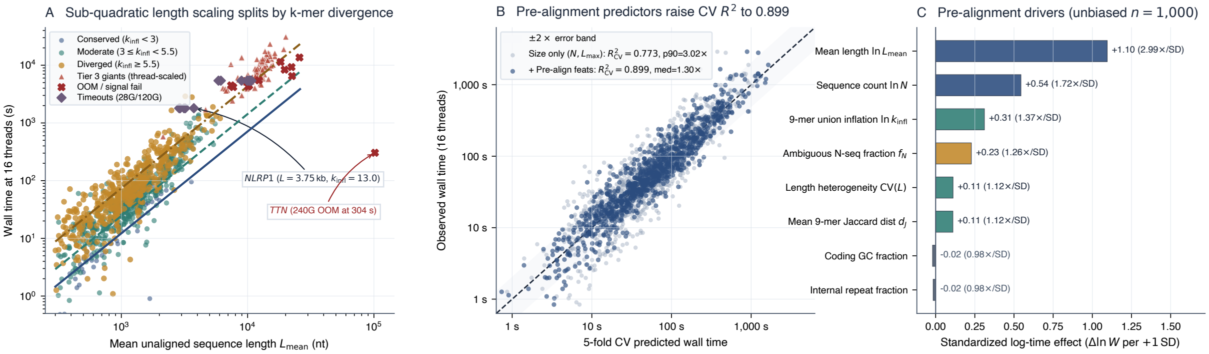


**Figure S7**: Empirical runtime complexity and pre-alignment prediction across 19,923 completed mammalian codon alignments (plus 29 timeouts or out-of-memory runs). (A) Wall-clock time at 16 threads versus mean unaligned length $L_{\text{mean}}$, stratified by pre-alignment 9-mer union inflation $k_{\text{infl}}$ (conserved $< 3$, moderate 3 to 5.5, diverged $\geq 5.5$), thread-scaled Tier 3 giants (terracotta triangles), timeouts (plum diamonds), and signal/memory failures (crimson crosses), with M4 curves overlaid at $N = 850$. Highly diverged anchors (*NLRP1*, $k_{\text{infl}} = 13.0$) multiply DP corridor cost severalfold, while $> 22$ kb ultra-giants such as *TTN* hit 240 GiB memory ceilings. (B) Five-fold cross-validated predicted versus observed wall time on an unbiased 1,000-gene homogeneous 16-thread sample ($L_{\text{mean}} \geq 300$ nt), comparing size-only prediction ($N, L_{\text{max}}$; $R^2_{\text{CV}} = 0.773$) against the full pre-alignment model ($R^2_{\text{CV}} = 0.899$, median fold error $1.30\times$, 90th percentile $2.12\times$; shaded $\pm 2\times$ band). (C) Standardized pre-alignment drivers ($\Delta \ln W$ per +1 SD): mean length, taxon count, 9-mer union inflation, ambiguous-`N` sequence fraction, length heterogeneity, and 9-mer Jaccard distance.

**Table S10**: Natural hierarchy of four sequence homology regimes resolved by lossless compression.

| Homology regime | Subtypes / key signature | Compression criterion | Fate in standard MSAs | Empirical examples |
|---|---|---|---|---|
| Universal core | Root positional order | Residue order compresses at root | Retained unless frameshifted | FUS RRM/ZnF/NLS; Env C1–C5 |
| Clade-restricted block | Lineage-specific exons/domains | Residue order compresses in clade $u$ | Chimeric pairing or gap-masked | FUS mammalian RGG1; *TGFB2* |
| Compositional bubble | Spacing-grammar / bulk composition | One shared grammar/alphabet beats null | Misaligned noise or trimmed | FUS QGSY/RGG1; Env V1–V5; *IRS1* |
| Clade-locked biophysical switch | Clade-locked biophysical shift | Two clade models beat one shared model | Forced alignment across states | FUS fish/tetrapod; *GJD2*; *BCL11B* |

**Table S11**: Whole-proteome TOGA2 human genetics (*20*) (19,846 GRCh38-verified genes; 18.94M gnomAD v4.1, 3.25M ClinVar, 70.1M `AlphaMissense`, and 19,279 HPA annotations).

*Panel A: Seven-way mutually exclusive proteome partition (11,066,464 aa) + non-core bubble rollup (clean non-LCR/SegDup,* AN $\geq 10^6$ *& raw MAPS)*

| Stratum / Regime | Human AA (%) | Mean AM ($< 0.34$) | Raw MAPS | Clean MAPS [95% CI] | LCR/SD % | ClinVar P/B (%, in-frame) |
|---|---|---|---|---|---|---|
| 1. Strict-root core ($u_{\text{LCA}}=u_{\text{root}}$, $P \geq 0.95$, occ$\geq$0.8) | 4,697,627 (42.45%) | 0.438 (47.3%) | +0.0470 | **+0.0458** [0.0450, 0.0466] | 3.01% | **29,380 / 45,984** (39.0%; indel 86.8%)* |
| 2. Strict-root boundary core ($P<0.95$ or occ$<$0.8) | 3,127,095 (28.26%) | 0.312 (67.1%) | +0.0270 | +0.0276 [0.0265, 0.0286] | 5.68% | 11,725 / 49,272 (19.2%; indel 45.6%) |
| 3. Promoted deep-mammal core ($u_{\text{LCA}} \neq u_{\text{root}}$, 3occ$>2m$) | 2,595,240 (23.45%) | 0.469 (44.0%) | +0.0575 | **+0.0572** [0.0559, 0.0586] | 3.73% | **18,447 / 30,106** (38.0%; HC 49.0%) |
| 4. Clade-restricted block ($P_{\text{pos}} \geq 0.90$) | 267,581 (2.42%) | 0.239 (79.0%) | +0.0172 | **+0.0175** [0.0149, 0.0199] | 9.32% | 304 / 5,040 (5.69%; indel 10.7%) |
| 5. Clade-restricted block ($P_{\text{pos}} < 0.90$) | 256,475 (2.32%) | 0.219 (82.7%) | −0.0042 | +0.0047 [0.0015, 0.0081] | 22.34% | 69 / 3,827 (1.77%; indel 4.0%) |
| 6. Strictly unaligned inside anchored bubble | 54,628 (0.49%) | 0.228 (83.8%) | −0.0603 | −0.0206 [−0.0355, −0.0050] | **57.28%** | 3 / 1,234 (0.24%; human VNTRs) |
| 7. Unanchored lineage-private flank | 67,818 (0.61%) | 0.301 (68.5%) | −0.0366 | +0.0137 [0.0040, 0.0249] | **51.61%** | 0 / 300 (0.00%; combined priv. −0.0046) |
| *Rollup:* All `GlobalFine` / All strict ($1 + 3_{\text{HC}}$) | 10.42M / 6.48M | 0.409 / 0.459 | +0.0431 / +0.0524 | +0.0429 / **+0.0513** | 4.02 / 2.95% | 32.2% / **41.8%** (indel 67.9% / 85.7%) |
| *Rollup:* Non-core anchored bubbles (excl. `GlobalFine`)[†] | 254,683 (2.30%) | 0.220 (83.3%) | −0.0048 | **+0.0088** [0.0043, 0.0133] | 22.92% | 98 / 4,774 (**2.01%**; solid-GF +0.0134) |

*Panel B: TOGA2 + `SQUINT` concordance (249.6M pairs) and inline frameshift-repair constraint within universal cores*

| Annotation / Frameshift tier | Human AA | Mean AM ($< 0.34$) | Clean $n$ | Clean MAPS [95% CI] | Indel/1k (P/LP) | Within-gene ClinVar MH OR (vs. Core) |
|---|---|---|---|---|---|---|
| Concordant core (`tc_0`, 95.5% pairs) | 9,793,151 | 0.418 (50.8%) | 10,225,689 | **+0.0443** [0.0436, 0.0450] | 21.1 (74.3%) | 58,559 / 111,965 (34.3% ref.) |
| Discordant-column core (`tc_1`) | 165,073 | 0.221 (81.5%) | 180,589 | +0.0183 [0.0157, 0.0208] | 44.0 (11.4%) | **MH OR = 4.65** ($p = 1.9 \times 10^{-56}$, 426g) |
| Clade-restricted (`tc_2`) | 517,742 | 0.230 (80.8%) | 435,156 | +0.0123 [0.0101, 0.0148] | 61.3 (6.8%) | **MH OR = 6.90** ($p = 2.2 \times 10^{-177}$, 714g) |
| Left unaligned by `SQUINT` (`tc_3`) | 145,800 | 0.269 (75.2%) | 55,466 | +0.0056 [−0.0048, +0.0144] | 40.2 (2.1%) | 15 / 1,911 (0.78%; 45.6% LCR/SD) |
| Clean universal core (0 non-human FS) | 9,456,908 | 0.418 (50.9%) | 9,802,743 | **+0.0441** [0.0434, 0.0447] | 20.2 (77.5%) | 55,805 / 110,942 (pLoF MAPS **+0.1243**) |
| Core near $\geq 5$ repaired FS (`fs_ge5`) | 146,783 | 0.190 (87.4%) | 166,348 | **+0.0208** [0.0184, 0.0233] | **91.7** (9.8%) | **MH OR = 5.66** ($p = 1.3 \times 10^{-69}$; pLoF **+0.0824**) |

*Panel C: Complete eight-tier placental clade-age stratigraphy across all 524,056 `CladeLocalFine` residues (Fig. 6A)*

| Clade-age tier | Human AA | Clean $n$ | Raw MAPS | Clean MAPS [95% CI] | LCR/SD % | ClinVar P/B (%, clean indels/1k) |
|---|---|---|---|---|---|---|
| Sub-Eutheria ($\sim 100$ Myr; basal placental subsets) | 75,888 | 65,641 | +0.0016 | **+0.0092** [0.0039, 0.0141] | 18.9% | 30 / 1,346 (2.18%; 35.7/1k) |
| Boreoeutheria ($\sim 94$ Myr; $\leq 2/3$ occupancy) | 312,480 | 289,488 | +0.0155 | **+0.0173** [0.0148, 0.0198] | 12.0% | 329 / 5,781 (**5.38%**; 35.5/1k) |
| Euarchontoglires ($\sim 87$ Myr) | 41,736 | 37,199 | +0.0004 | +0.0009 [−0.0053, +0.0080] | 11.7% | 2 / 726 (0.27%; 36.3/1k) |
| Primates ($\sim 74$ Myr) | 7,144 | 5,659 | −0.0097 | −0.0143 [−0.0337, +0.0082] | 9.2% | 1 / 91 (1.09%; 20.4/1k) |
| Simiiformes ($\sim 43$ Myr) | 39,892 | 22,679 | −0.0041 | +0.0029 [−0.0041, +0.0092] | 25.8% | 9 / 446 (1.98%; 26.9/1k) |
| Catarrhini ($\sim 29$ Myr) | 18,766 | 7,047 | −0.0339 | −0.0091 [−0.0228, +0.0090] | 34.8% | 0 / 238 (0.00%; 22.4/1k) |
| Hominoidea excl. Hominidae ($\sim 20$ Myr) | 6,565 | 2,725 | −0.0022 | +0.0047 [−0.0176, +0.0302] | 29.1% | 0 / 46 (0.00%; 32.9/1k) |
| Hominidae ($\sim 18$ Myr; great apes) | 21,585 | 9,244 | −0.0471 | −0.0157 [−0.0316, +0.0022] | 36.1% | 2 / 193 (1.03%; 35.3/1k) |

*Panel D: Whole-proteome* $\log_2(\textit{length})$ *+ TOP-IDP +* $\text{GC}_3$ *adjusted biological pathway & constraint anatomy (HPA + LOEUF)*

| Gene phenotype ($n$ of 19,846) | Core metrics | Key HPA / Genetics enrichments | aOR [95% CI] | FDR $q$ | Depleted classes | Functional summary |
|---|---|---|---|---|---|---|
| Pure universal core ($\geq 98\%$, $n = 13,758$) | Med LOEUF 0.914 | Housekeeping / Essential / Haploins. | **2.58 / 2.46 / 3.15** | $\leq$ 1.6e-49 | Testis 0.43, Not det. 0.29 | Mendelian 1.71 ($q$ = 4.9e-37) |
| Clade-restricted ($\geq 10$ aa, $n = 4,506$) | LoF-tol 1.57× | Testis / CD markers / Not detected | **1.97 / 2.67 / 2.33** | $\leq$ 5.7e-17 | Housekeeping 0.48, Haploins. 0.38 | Also enriched in primate clade ($\geq 5$ aa) |
| Bubble-rich ($\geq 10\%$ aa, $n = 3,842$) | 18.6% Mend. | Olfaction / GPCRs / Not detected | **4.88 / 3.17 / 3.59** | $\leq$ 4.1e-30 | Housekeeping 0.58 | Sensory & rapid surface loops |
| FS hotspot ($n = 2,343$) / High diss. ($n = 658$) | LoF-tol 1.52× | Cytokines / CD / Female repro secr. | **2.57 / 2.23 / 16.4** | $\leq$ 5.3e-6 | Housekeeping 0.68 / 0.09 | Immunomodulatory & reproductive |

*Matched within-gene ClinVar Strict-root core vs. Non-core anchored bubble: MH OR = 18.2 ($p = 1.45 \times 10^{-98}$). Rows 1–7 partition all 11,066,464 coding residues mutually exclusively (100.00%). [†]`Non-core anchored bubbles` (254,683 aa) excludes the 841,346 `GlobalFine` residues that touch an internal-tree `horizon_bubbles` record (1,096,029 aa unmasked); non-core residues bracketed between solid $\geq 75\%$-occupancy `GlobalFine` anchors (142,148 aa) show clean MAPS +0.0134 [+0.0100, +0.0168].

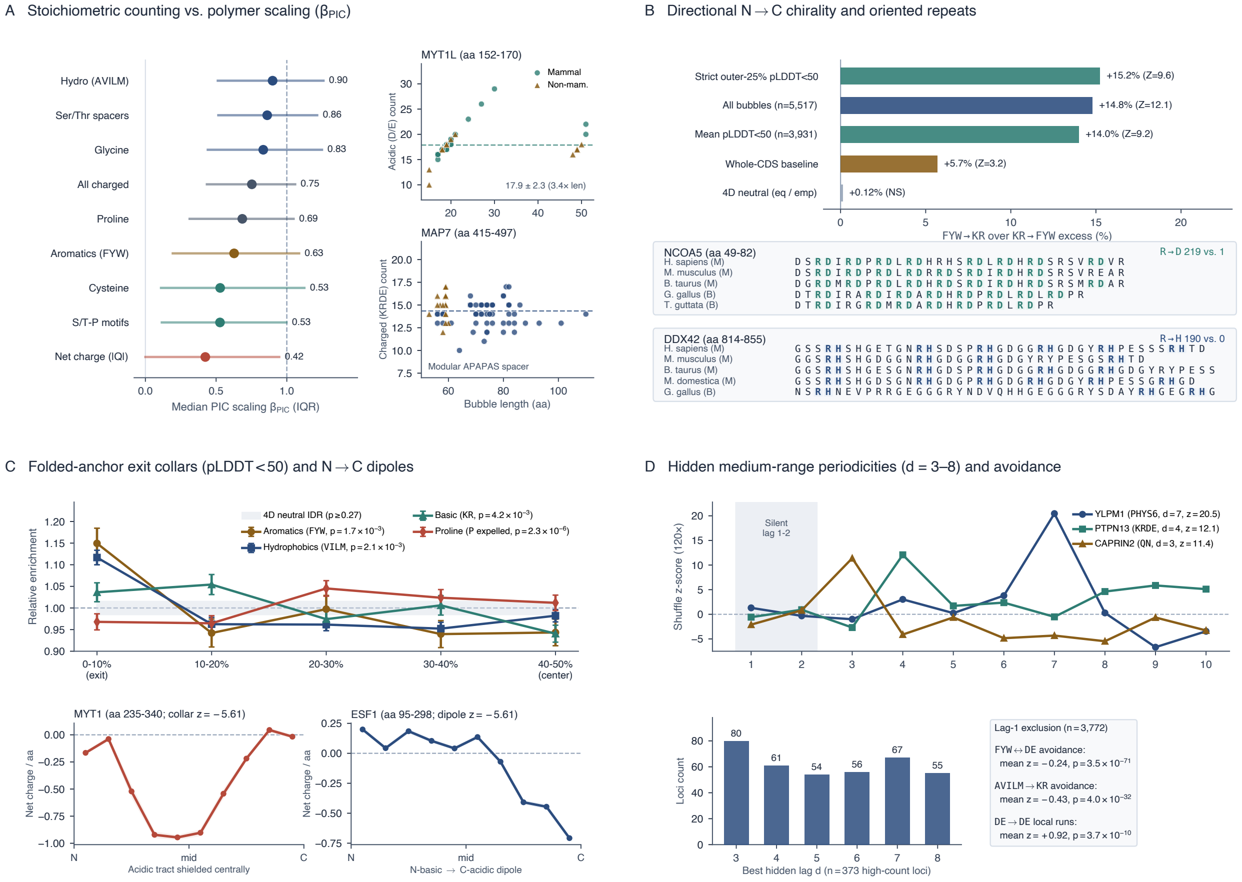


**Figure S8**: Higher-order spatial, directional, and stoichiometric grammars beyond positional alignment across 5,901 doubly anchored tetrapod bubbles (1,757 genes), with `AlphaFold` v6 disorder (pLDDT $< 50$) and fourfold-degenerate neutral-codon controls. (A) Median phylogenetically independent log-count versus log-length scaling ($\beta_{\text{PIC}}$, horizontal IQR bars) separates linear bulk polymer spacers ($\beta \approx 0.83$ to $0.90$) from sub-linear stoichiometric counts ($\beta = 0.42$ to $0.53$), paired with evolutionary scatters for the *MYT1L* acidic tract ($17.9 \pm 2.3$ residues across 15 to 51 aa) and modular buffering in *MAP7* where an expanding uncharged `APAPAS` repeat leaves total charge buffered ($14.3 \pm 1.4$). (B) Directional `FYW`→`KR` chirality persists strictly inside disordered bubbles (pLDDT $< 50$, +14.0% to +15.2%, $Z = 9.2$ to $9.6$) nearly threefold above the 1,500-gene whole-coding baseline (+5.7%) while vanishing in 4D neutral simulations (+0.12%); authentic mammalian and avian sequences below illustrate oriented `R-D-X` repeats in *NCOA5* and `R-H` repeats in *DDX42*. (C) Five-bin symmetric distance-from-anchor profiles strictly inside pLDDT $< 50$ bubbles ($n = 1,449$ to $2,259$, mean ± SE) contrast proline flank expulsion ($p = 2.3 \times 10^{-6}$) against aromatic, hydrophobic, and basic anchor-exit capping ($p = 1.7 \times 10^{-3}$ to $4.2 \times 10^{-3}$) and flat 4D neutral controls (gray band), paired with tetrapod spatial charge tracks in *MYT1* and *ESF1*. (D) Exact 120-shuffle lag spectra across lags $d = 1$ to $10$ for disordered examples silent at lags 1–2 (*YLPM1* $d = 7$, *PTPN13* $d = 4$, and *CAPRIN2* $d = 3$), histogram of the 373 verified high-count hidden-lag loci across $d = 3$ to $8$, and proteome-wide lag-1 cross-class avoidance ($n = 3,772$ loci).

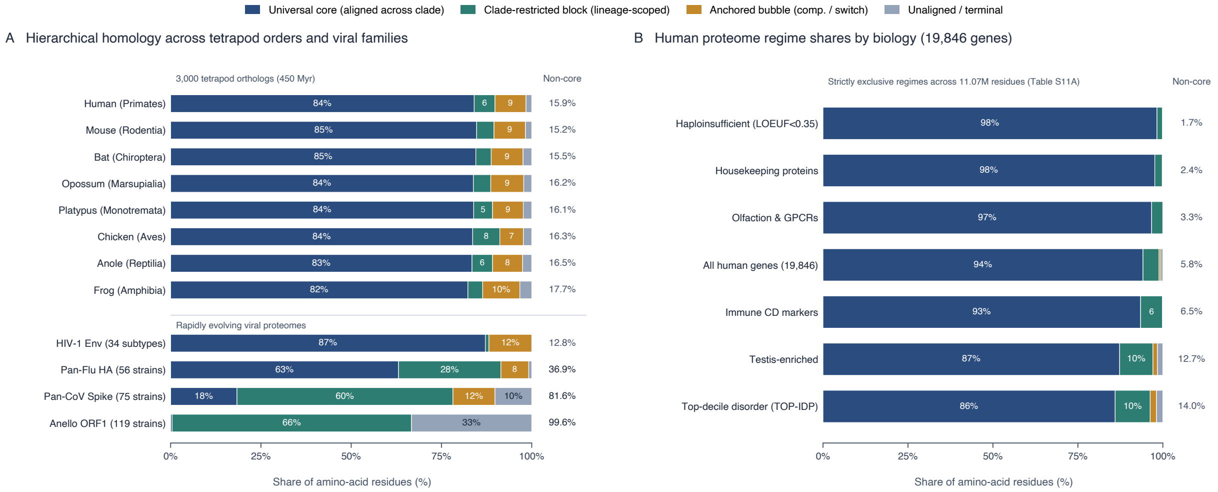


**Figure S9**: Hierarchical four-regime homology atlas across vertebrate orders, viral families, and the human proteome. (A) Mutually exclusive residue shares partitioned into universal cores (indigo), clade-restricted blocks (teal), anchored bubbles (ochre), and unaligned termini (gray) across eight tetrapod orders (3,000 orthologs, 450 million years) and four rapidly evolving viral proteomes. Right-hand percentages summarize non-core residues (15.2% to 17.7% in tetrapods; 12.8% to 99.6% across viral families). (B) Whole-proteome scale-exclusive composition across 19,846 GRCh38-verified human genes (11.07 million residues aligned with up to 862 placental mammals; matching Table S11 Panel A identically) grouped by Human Protein Atlas biology and loss-of-function constraint. Strictly non-core sequence (5.8% proteome-wide) expands from 1.7% in haploinsufficient and 2.4% in housekeeping proteins to 12.7% in testis-enriched genes and 14.0% in top-decile disordered proteins.

**Table S12**: Mapping classical and hidden Markov model alignment concepts onto `SQUINT`.

| Familiar alignment concept | Classical or HMM formulation | `SQUINT` compression equivalent |
| --- | --- | --- |
| Substitution score | Empirical log-odds matrix (*e.g.*, BLOSUM, LG) | Genetic-code + 5-axis physicochemical rate at adaptive time $t$ |
| Background null ($H_0$) | Position-independent global residue frequencies | Local composition + tandem-repeat compressor (periods 1–12) |
| Bit score or E-value | Log-odds vs. flat null with empirical threshold | Strictly normalized bit gain $\Delta L = L_{\text{ind}} - L_{\text{joint}}$ (stopping threshold at $\Delta L = 0$) |
| Affine gap penalty | Hand-tuned or benchmark-fitted open/extend costs | Geometric indel and unaligned-segment code lengths |
| Alignment posterior | Single best path (Viterbi) or fixed-matrix pair-HMM | Sparse Forward–Backward sum over paths, gaps, and frameshifts |
| Column trimming | Post-hoc vertical deletion on a flat matrix | Universal core vs. clade-restricted block partition |
| Unaligned insert state | Discarded flank or trimmed loop | Anchored bubble tested for compositional conservation or clade-locked biophysical switches |

**Table S13**: Poliovirus vaccine (`nOPV2`) translocation, *Enterovirus C* modular recombination, and phylum-scale `RdRp-scan` polymerase benchmarks (Section S5.6).

| Study / Cohort | Mode | Taxa ($N$) | Primary metric | Baseline / Control | Verified biological or algorithmic outcome |
| --- | --- | ---: | ---: | ---: | --- |
| *Panel A: Novel oral poliovirus vaccine (`nOPV2`) `cre5` relocation and Enterovirus modular recombination (`enterovirus-genbank-curated` v5.4.0)* | | | | | |
| `nOPV2` `5' UTR` `cre5` audit | `dna` | 73 | **36 / 36** preserved (0 nt lost) | Ref-guided MSAs: **36 / 36 erased** | 63-col insert at Sabin 2 nt 119 (62/63 `CladeLocalFine`; 73/73 byte-exact `.hdb`) |
| Excised `cre5` → Sabin 2 scan | `dna` | 2 (13 regs) | **+40.21 nats** ($P_{\text{hom}} = 1.00$) | Shuffled max +1.61 nats (**25.0**×) | Maps `nOPV1/2/3` `cre5` to Sabin 2 `2C` nt 4442–4504 (max other reg +1.15) |
| `cVDPV-n` `cre5` × `cre2C` tracking | `dna+codon` | 25 | **16 / 21** complete-`5' UTR` dual loss | 8-nt / 0-AA syn. `cre2C` KO | 20/25 lose `2C` KO (16 dual loss + 4 `5' UTR`-truncated; 5/25 keep both) |
| *Enterovirus A–D* species barrier | `dna+codon` | 64 | Species **ARI = 1.000** (`VP2`–`3' UTR`) | 13 genomic regions | 100% species purity across coding & `3' UTR`; VP1 bubbles 14.0× on surface loops |
| *Enterovirus C* `VP1/2A` recomb. cliff | `codon` | 84 | Capsid **ARI = 1.000** (`VP2`–`VP1`) | `2A`: **0.223**, `2C`: **0.072**, `3D`: **0.041** | Sharp serotype collapse at `VP1/2A` (`P1` 1.000 vs. `P2` 0.016, `P3` −0.004) |
| 4-species full-genome ORF discovery | `hybrid` | 12 | ORF $F_1$ = **0.973** (Prec **99.7%**) | Decoys: **0 / 12 FP** (`MAFFT` 12/12) | Unsupervised polyprotein/UTR boundary recovery; Pair $F_1 = 0.969$ vs. `MAFFT` 0.961 |
| *Panel B: Phylum-wide Orthornavirae RNA-dependent RNA polymerases and non-Riboviria decoy calibration (`RdRp-scan`)* | | | | | |
| *Duplornaviricota* (dsRNA phylum) | `protein` | 160 | **100.0%** order purity (**ARI +0.873**) | 6 comps (NMI = 0.838) | 746 bubbles; sister-clade $\lvert\Delta H\rvert = 0.91\times$ random-window null ($p = 3.5 \times 10^{-6}$) |
| *Negarnaviricota* (−ssRNA phylum) | `protein` | 242 | **98.8%** subphylum purity (**ARI +0.878**) | 3 comps (class ARI +0.753) | 1,160 bubbles; $\lvert\Delta H\rvert = 0.91\times$ random-window null ($p = 1.3 \times 10^{-9}$) |
| *Kitrinoviricota* (+ssRNA phylum) | `protein` | 454 | 4 comps (CL/GF = 19.6×) | 1.9× smaller `.hdb` vs. FASTA | 1,752 bubbles; $\lvert\Delta H\rvert = 0.91\times$ random-window null ($p = 8.9 \times 10^{-16}$) |
| Permuted & canonical palm ASR | `protein` | 8 / 25 | Root Motif C $p_{\text{max}}$ = **0.972–1.000** | *Birnaviridae* (`C-A-B`) / *Insthovir.* | Locks permuted `ADN` and canonical `SDD` active sites into `GlobalFine` |
| 88-seq RdRp + non-*Riboviria* decoys | `protein` | 44 + 44 | **0 / 44** decoy false merges (**100%** spec.) | `MAFFT L-INS-i`: **88 / 88** in 1 MSA | Rejects 15/15 UniProt herpes/phage proteins, 14/14 reversed, and 15/15 shuffled decoys |
